# METTL1 lactylation driven by age-associated lactate dissolves phase-separated condensates to impair antiviral immunity in immunosenescence

**DOI:** 10.64898/2026.12.07.772093

**Authors:** Yi Zheng, Jinxiu Hou, Guosheng Li, Xianghe Zhao, Wenxiao Wang, Chenyue Zhang, Chengjiang Gao

**Author notes:** These authors contribute equally (Yi Zheng, Jinxiu Hou, Guosheng Li, Xianghe Zhao).

## Abstract

Immunosenescence is characterized by dysregulated metabolic homeostasis and increased vulnerability to viral infections. However, the molecular pathways connecting these phenomena remain incompletely defined. Here we reveal that lactate, a metabolite that accumulates with aging, orchestrates antiviral responses through an epitranscriptomic mechanism. We identify METTL1, an N7-methylguanosine (m^7^G) methyltransferase, as a critical sensor of this metabolic stress. Age-associated lactate promotes AARS1-mediated lactylation of METTL1 at a lysine residue (K18). This lactylation disrupts METTL1’s phase-separated condensates and sterically impedes its interaction with the co-factor WDR4, thereby abolishing m^7^G methylation activity. As a consequence, METTL1 lactylation induces rapid degradation of MAVS mRNA and attenuates antiviral innate immunity. This lactylation–METTL1 regulatory axis is hyperactive in aging models, and its disruption, via β-alanine supplementation and by reinstating functional METTL1 expression, re-establishes antiviral immunity in aged models. Our findings define metabolic control of phase separation as a key driver of antiviral immunity decline in aging and identify the METTL1-lactylation interface as a clinically actionable target for counteracting age-related infectious susceptibility.

**Highlights:**

- Lactate accumulation drives METTL1 lactylation during immunosenescence
- K18 lactylation disrupts METTL1 phase separation and m⁷G methyltransferase activity
- METTL1 lactylation destabilizes MAVS mRNA and attenuates antiviral immunity
- Targeting METTL1 lactylation restores antiviral function in aged models

## Introduction

Immunosenescence, the progressive decline in immune function with aging, is characterized by dysregulation of both innate and adaptive immunity. Thymic involution, naive/memory cell ratio imbalance, dysregulated metabolism, and epigenetic alterations are striking features of immunosenescence^1^. While T lymphocytes in mice exhibit profound functional compromise with age^2^, innate immune cells such as macrophages and natural killer cells also show diminished antigen processing and presentation capacity, leading to impaired responses to stimuli^1^. Clinically, immunosenescence manifests as increased susceptibility to infections, particularly those caused by viruses.

The innate immune system serves as the first line of defense against viral infections^3^, primarily through two major sensing pathways: the RLR-MAVS pathway for RNA viruses and the cGAS-STING pathway for DNA viruses^4,5^. In the RLR pathway, receptors such as RIG-I and MDA5 recognize viral RNA, undergo conformational changes, and via CARD domains, recruit the adaptor protein MAVS. This triggers MAVS aggregation and downstream signaling to induce type I interferon expression, which is critical for limiting viral replication^5^. Thus, the integrity of innate immune signaling is essential for antiviral defense, and its decline with age heightens vulnerability to severe infection.

Lactylation, a novel post-translational modification, involves the covalent attachment of lactate to lysine residues (Kla) via an amide bond^6^. This modification provides insights into how cells sense and adapt to metabolic and microenvironmental changes under physiological and pathological conditions^7^. Manipulating lactylation may offer therapeutic potential, such as modulating immune cell function or tumor progression^8^. Lactylation also influences processes including pathogen infection, cell cycle control, cell death, and tissue regeneration^7,9,10^. Recent studies revealed that lactylation of the DNA sensor cGAS at its N-terminal IDR impairs DNA binding, phase separation, and enzymatic activity, thereby suppressing antiviral responses^11^. However, conflicting evidence suggests that lactylation may stabilize cGAS and is elevated in autoimmune conditions such as systemic lupus erythematosus (SLE) ^12^, indicating context-dependent roles. Although lactate itself can bind the transmembrane domain of MAVS and influence its mitochondrial localization and oligomerization^13^, a direct regulatory role for lactylation in the RLR pathway has not been established.

Phase separation, a process in which biomolecules spontaneously form condensates, regulates diverse biological processes, including signal transduction, synaptic function, and the formation of subcellular structures such as nucleoli, Cajal bodies, and stress granules^14–18^. Phase separation depends on multivalent interactions among proteins, nucleic acids, or both, and is often mediated by intrinsically disordered regions (IDRs) within proteins^19^. Emerging evidence suggests that phase separation plays a crucial role in modulating RLR signaling. For instance, the nucleocapsid protein (N) of SARS-CoV-2 forms phase-separated condensates^20^ to suppress MAVS K63-linked ubiquitination and aggregation, facilitating immune evasion^21^. Our recent study also demonstrated that TOLLIP protein forms IDR-dependent condensate to enhance MAVS deSUMOylation and modulate MAVS activation^22^. Previous studies have focused on how phase separation regulates post-translational modifications, while whether phase separation is involved in post-transcriptional regulation remains largely unexplored.

N7-methylguanosine (m^7^G), a prevalent RNA modification^23^, was initially identified in mRNA 5’ caps, protecting RNA from degradation and facilitating nuclear export^24^. Recent studies revealed internal m^7^G modifications in mRNAs, tRNAs, and rRNAs, regulating RNA stability and translation^25^. The METTL1-WDR4 complex catalyzes m^7^G methylation, with METTL1 serving as the methyltransferase and WDR4 as a scaffold^26^. Structural studies show that METTL1’s N-terminal IDR is critical for enzymatic activity^27,28^, and AKT-mediated phosphorylation at S27 has been shown to inhibit METTL1-RNA binding^28,29^. Although METTL1 regulates B cell activation and germinal center formation via m^7^G^30^, its role in other immune cells remains unclear.

Here, we uncover a role for METTL1 in innate antiviral immunity and show that its activity is regulated by lactate-driven lactylation. Specifically, lactate accumulation enhances lactylation of METTL1 at lysine 18 (K18la). This modification impairs METTL1 phase separation and its concomitant enzymatic activity. METTL1 installs m^7^G modification on MAVS mRNA to enhance its stability. Therefore, METTL1 K18la reduces MAVS mRNA stability, thereby weakening antiviral response. Notably, aging is associated with increased METTL1 lactylation. Replenishing METTL1 or inhibiting lactylation with β-alanine significantly restored innate immune function in aged mice. Our findings identify METTL1 as a promising target for mitigating age-related immune decline.

## Results

### Immunosenescence is associated with elevated lactate, METTL1 lactylation, and reduced m^7^G modification

The heightened susceptibility of the elderly to severe viral infections, starkly illustrated by the COVID-19 pandemic, underscores the urgent need to understand immunosenescence. A defining feature of immunosenescence is the decline in antiviral immunity, yet its underlying mechanisms are poorly understood. Although aging is linked to systemic metabolic dysregulation^31^, the specific metabolic drivers that precipitate this functional decline are largely unknown. To identify age-related metabolic alterations, we analyzed published human metabolomic datasets (aged 31-47 years, n=18; aged 50-64 years, n=50)^32,33^, which identified lactate as one of the most significantly elevated metabolites in the serum of older individuals (Figs 1A and 1B). Consistently, serum from aged human donors showed higher lactate levels than that from young donors (Supplementary Fig 1A). Reflecting this systemic change, intracellular lactate levels were also increased in peripheral blood mononuclear cells (PBMCs) from old donors compared with young donors (Fig 1C). While lactate has long been viewed as a waste product, accumulating evidence positions it as a key metabolic regulator of aging, a view supported by UK Biobank cohort data linking elevated lactate levels with accelerated aging^34^. Therefore, we asked whether lactate might mechanistically connect metabolic changes with immune senescence. Innate immune senescence is characterized by reduced and delayed type I interferon production, leading to increased susceptibility to viral infection^35^. Given that lactate levels correlate with COVID-19 severity (Fig 1D) from a previous study^36^ and that age is a major risk factor, we hypothesized that lactate may contribute to this innate immune defect. Macrophages play a central role in innate immunity by producing type I interferon and restricting viral infection^37^. Therefore, we focused our investigation on macrophages as a model system for innate immune senescence. To validate the relevance of our model, we isolated primary peritoneal macrophages (PMs) from young and aged mice and observed a significant, albeit modest, increase in intracellular lactate in macrophages from aged mice (Fig 1E). Notably, spleens from aged mice also exhibited higher intracellular lactate (Supplementary Fig 1B), indicating that the increase in intracellular lactate with age is a consistent finding in both isolated macrophages and whole spleen tissue.

**Fig 1.**
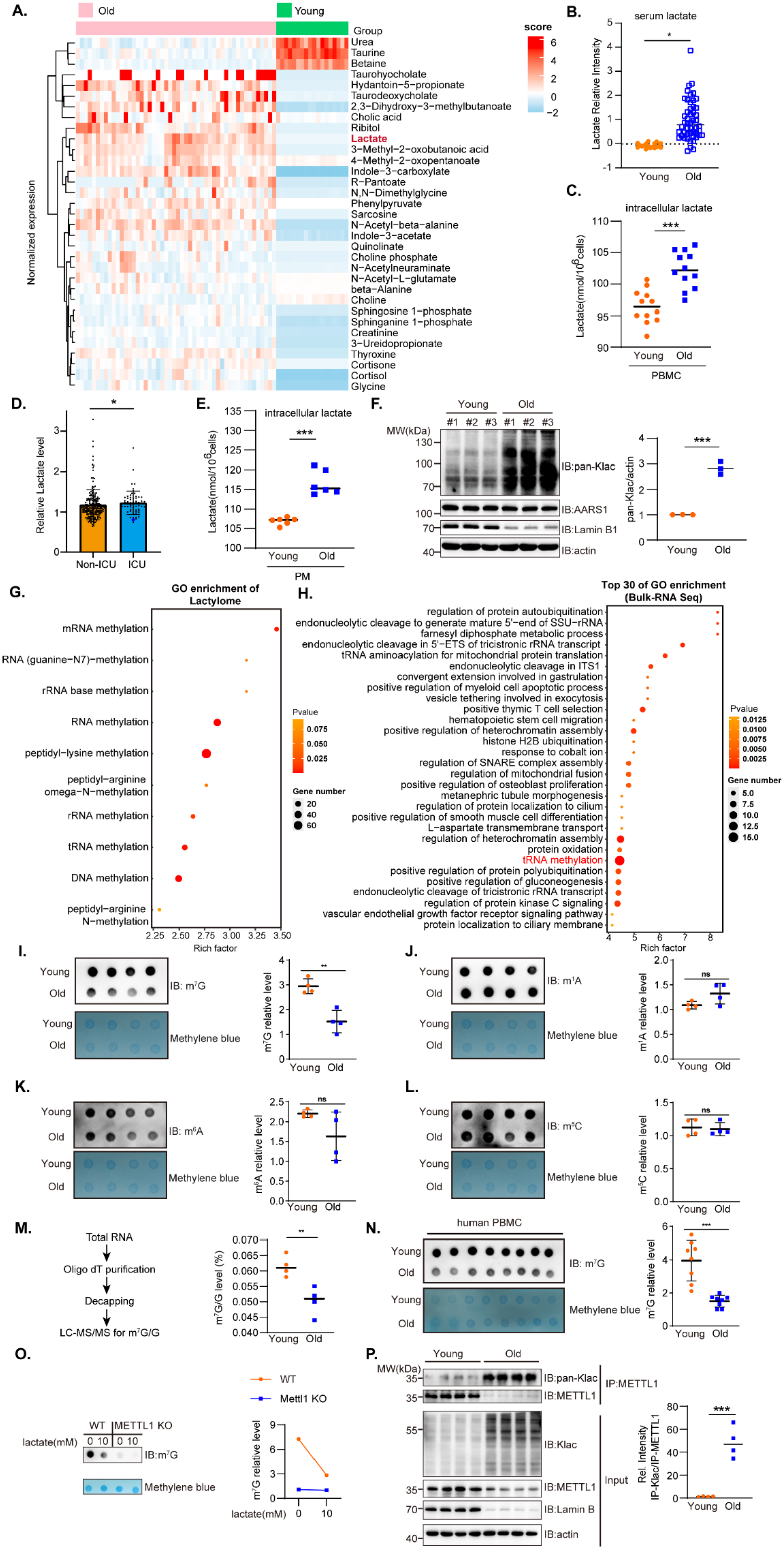
Immunosenescence is associated with elevated lactate, METTL1 lactylation, and reduced m^7^G modification. A) Heatmap of metabolite from blood plasma in young versus old individuals. Each column represents a plasma sample and each row represents the expression profile of a metabolite. B) Blood plasma relative level of lactate in the young group (<50 years old, n=18) and old group (≥50 years old, n=50). C) Quantification of intracellular lactate concentration of PBMCs from young and old donors (n=12 for each group). D) Analysis of relative lactate level of blood plasma samples from Non-ICU (n=98) and ICU (n=35) COVID-19 patients. Data are mean ± SD. \**p* < 0.05 was considered significant, Mann-Whitney test. E) Quantification of intracellular lactate concentration of PMs from young (2 months) and old (20 months) mice (n=6 for each group). F) Immunoblot analysis (left) and quantification analysis (right) of lactylation in PMs isolated from young (n=3) and old (n=3) mice. G) GO enrichment analysis of lactylome from RAW264.7 cells treated with sodium lactate. H) GO enrichment analysis of genes downregulated with aging from a Bulk-RNA sequencing data of human cohort. I, J, K, and L) Left panel: Dot blot analysis (top) and methylene blue staining (bottom) of cap-depleted RNA of PBMC cells isolated from young (n=4) and old (n=4) mice with antibodies against m^7^G (I), m^1^A (J), m^6^A (K), and m^5^C (L). Right panel: Quantification analysis of dot blot signal. M) LC-MS/MS quantification of m^7^G/G in cap-depleted polyA+ mRNA from PMs of young (n=4) and old (n=4) mice. N) Dot blot analysis (left) and quantification analysis (right) of cap-depleted RNA of PBMC cells isolated from young (n=8) and old (n=8) human individuals. O) Dot blot analysis (top) and methylene blue staining (bottom) of cap-depleted RNA of WT and Mettl1 KO Raw264.7 cells treated with control vehicle or sodium lactate. Right panel: Quantification analysis of dot blot signal. P) Immunoprecipitation analysis (left) and quantification analysis (right) of METTL1 lactylation in PMs isolated from young (n=4) and old (n=4) mice. Data were collected and expressed as mean ± SD from three independent experiments. Student’s t-test was performed, with ns *p* > 0.05, \**p* < 0.05, \*\**p* < 0.01, \*\*\**p* < 0.001, and \*\*\*\**p* < 0.0001.

Lactate is known to modulate biological processes through lactylation, a recently identified post-translational modification^14^. Given the elevated lactate levels in aged macrophages, we next asked whether this metabolic change could translate into increased lactylation. We isolated macrophages from young and old mice and found a marked increase of lactylation in macrophages from aged mice (Fig 1F). Additionally, we treated mouse RAW264.7 macrophages with etoposide^38^ and bleomycin^39^, chemotherapeutic agents that induces metabolic stress and senescence. The concentration we utilized in the study did not cause significant cell death as assessed by Annexin V/PI (Supplementary Figs 1C and 1D). The senescent phenotype was confirmed by decreased Lamin B1 protein level (Supplementary Figs 1E and 1F). We observed increased global lactylation after etoposide or bleomycin treatment without an obvious increase in the level of AARS1, a previously reported lactyltransferase^8^ (Supplementary Figs 1E and 1F), suggesting that the increased lactylation was not simply due to upregulation of this enzyme, and other mechanisms may be involved. Notably, treatment with 2-Deoxy-D-glucose (2-DG), an inhibitor of glycolysis that reduces lactate production^6^, largely decreased the intracellular lactate levels and global lactylation in bleomycin-induced senescent macrophages (Supplementary Figs 1G and 1H). These observations suggest a potential connection between macrophage senescence and lactylation.

To identify functional substrates of lactylation that might mediate its effects on immune senescence, we performed global lactylomic profiling in lactate-treated macrophages. Strikingly, several biological processes related to RNA and protein methylation were significantly enriched among the lactylated proteins (Fig 1G). This association was recapitulated in the lactylome of PBMCs from aged donors (Supplementary Fig 1I). Convergent evidence from bulk RNA-seq of PBMCs across a 1- to 99-year cohort^40^ further revealed that tRNA methylation ranks among the top 30 biological processes downregulated with aging (Fig 1H). These converging lines of evidence raised the possibility that lactylation-driven alterations in RNA methylation might contribute to immune aging. To test this hypothesis, we measured four major internal RNA modifications in macrophages isolated from young and old mice, m^7^G, m^6^A, m^1^A, and m^5^C, in cap-depleted RNA from young versus old macrophages (Figs 1I–1L). Among these, m^7^G showed the most pronounced reduction in senescent cells (Fig 1I), whereas m^1^A, m^6^A, and m^5^C levels showed no significant change (Figs 1J–1L). To test whether the decline in m^7^G also occurs in cap-depleted mRNA of aged cells, we isolated cap-depleted mRNA from young and old macrophages and performed LC-MS/MS analysis. The results revealed a decrease in the m^7^G/G ratio in decapped mRNA with aging (Fig 1M). Most importantly, this age-associated reduction in m^7^G was also evident in human aging: PBMCs from aged donors exhibited decreased m^7^G modification in cap-depleted RNA compared to young donors (Fig 1N).

To determine whether lactate could drive the observed m^7^G reduction, we first established a cellular model. We observed that treatment of young mouse macrophages with 10 mM lactate raised intracellular lactate levels and lactylation level to those seen in aged macrophages (Supplementary Figs 1J and 1K). Using this model, we found that lactate treatment was sufficient to reduce m^7^G levels (Fig. 1O). To rule out the possibility that the m⁷G reduction was a nonspecific consequence of glycolytic flux rather than lactate itself, we screened a panel of endogenous glycolysis and gluconeogenesis intermediates (Supplementary Fig 1L). This screen identified lactate as the metabolite showing the strongest ability in reducing m⁷G deposition. Given that m⁷G modification in cap-depleted RNA is primarily mediated by METTL1, we next tested whether lactate acts through this enzyme. Indeed, the lactate-induced reduction in m^7^G was absent in METTL1-knockout cells (Fig 1O and Supplementary Fig 1M), confirming that METTL1 is required for this effect. MicroScale Thermophoresis (MST) analysis showed no direct binding between lactate and METTL1 (Supplementary Fig 1N), prompting us to investigate whether lactylation of METTL1 might account for this regulation. Indeed, we detected METTL1 lactylation in our experimental systems, consistent with recent reports identifying METTL1 as a lactylation substrate^8^. We directly assessed METTL1 lactylation in macrophages isolated from young and old mice and observed significantly elevated METTL1 lactylation in aged macrophages, along with a reduction in total METTL1 protein (Fig 1P). These findings support a model in which increased METTL1 lactylation may contribute to the impaired m^7^G modification during immune aging.

### METTL1 K18 lactylation attenuates m^7^G methyltransferase activity

Having established that lactate-induced lactylation of METTL1 correlates with diminished m^7^G modification, we sought to define the molecular mechanism through which this post-translational modification regulates METTL1 function, including the specific lactylation site and the responsible lactyltransferase. We first confirmed that METTL1 lactylation is a broad response to lactate exposure across multiple cell types. Treatment of HEK293T cells with lactate or high-glucose medium (which mimics glycolytic flux and elevated lactate levels) readily induced METTL1 lactylation (Fig 2A). Similarly, lactate supplementation triggered lactylation of endogenous METTL1 in RAW264.7 (Fig 2B) and THP-1 cells (Supplementary Fig 2A), supporting the broad relevance of this modification across cell types.

**Fig 2.**
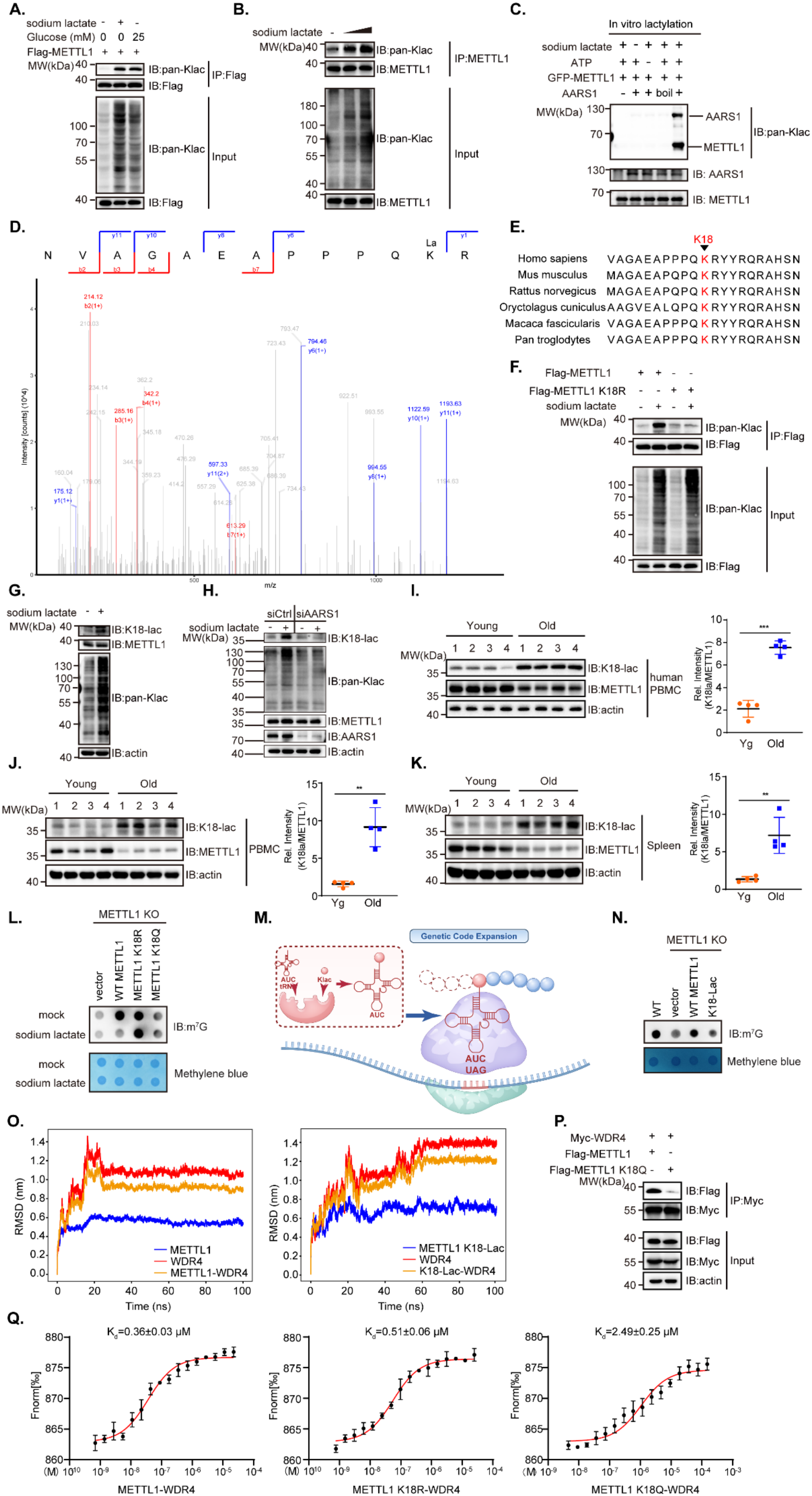
METTL1 K18 lactylation attenuates m^7^G methyltransferase activity. A) Immunoprecipitation analysis of METTL1 lactylation in HEK293T cells transfected with the plasmids expressing Flag-METTL1 followed by treatment with 10 mM sodium lactate or 25 mM glucose. B) Immunoprecipitation analysis of endogenous METTL1 lactylation in RAW264.7 cells treated with increasing concentration of sodium lactate. C) *In vitro* lactylation assay of purified GFP-METTL1 protein with AARS1 in the presence of sodium lactate under the indicated conditions. D) Representative human METTL1 peptide carrying lactylated Lys18. E) Peptide sequence analysis of METTL1 N-terminus among primates and rodents. F) Immunoprecipitation analysis of METTL1 or METTL1 K18R lactylation in HEK293T cells transfected with the indicated plasmids followed by treatment with or without 10 mM sodium lactate. G) Immunoblot analysis of METTL1 K18 lactylation HeLa cells treated with or without 10 mM sodium lactate. H) Immunoblot analysis of METTL1 K18 lactylation HeLa cells transfected with control siRNA or siRNA against AARS1 followed by treatment with or without 10 mM sodium lactate. I, J, and K) Immunoblot analysis (left) and quantification analysis (right) of PBMC cells isolated from human individuals (I), PBMC cells (J) and spleens (K) isolated from mice with indicated antibodies. L) Dot blot analysis (top) and methylene blue staining (bottom) of cap-depleted RNA from METTL1 KO HEK293T cells transfected with indicated plasmids followed by treatment with or without 10 mM sodium lactate. M) Illustration of the genetic code expansion (GCE) system to introduce site-specific lactylation. N) Dot blot analysis (top) and methylene blue staining (bottom) of cap-depleted RNA extracted from WT and METTL1 KO HEK293T cells transfected with control vector, Flag-METTL1, and Flag-METTL1-K18TAG plasmid together with KlacRS1/ tRNA_CUA_^Pyl^ pair in the presence of 10 mM Klac. O) RMSD of METTL1, WDR4, and METTL1-WDR4 complex without (left panel) or with (right panel) METTL1 K18 lactylation. P) Co-IP analysis of the interaction between WDR4 and METTL1 or METTL1 K18Q. Q) MST analysis of WDR4 protein with WT METTL1 protein (left), K18R protein (middle), and1 K18Q protein (right). Data were collected and expressed as mean ± SD from three independent experiments. Student’s t-test was performed, with ns *p* > 0.05, \**p* < 0.05, \*\**p* < 0.01, \*\*\**p* < 0.001, and \*\*\*\**p* < 0.0001.

To identify which enzyme is responsible for METTL1 lactylation, we co-transfected METTL1 with several candidate lactyltransferases, including AARS1, KAT2A, KAT5, and KAT8. Co-immunoprecipitation revealed a strong interaction between AARS1 and METTL1 (Supplementary Fig 2B), consistent with a prior study reporting their physical association^41^. Given emerging evidence that AARS1 can function as a lactyltransferase for non-histone proteins such as p53^8^, we hypothesized that AARS1 might catalyze METTL1 lactylation. We purified recombinant AARS1 and confirmed its interaction with METTL1 by co-immunoprecipitation (Supplementary Figs 2C and 2D). Importantly, *in vitro* lactylation assay using purified AARS1 demonstrated AARS1 directly lactylates METTL1 in the presence of lactate, ATP, and Mg²⁺ (Fig 2C), and this lactylation was abolished by the deactivation of AARS1 by boiling (Fig 2C). Mass spectrometry analysis of the *in vitro* reaction products identified lysine 18 (K18) as the primary lactylation site on METTL1 (Fig 2D). This residue is conserved among primates and rodents (Fig 2E), and located within the intrinsically disordered region (IDR) of METTL1^28^. Consistent with this, depletion of AARS1 significantly reduced METTL1 lactylation (Supplementary Fig 2E). To further validate the role of K18, we generated a charge-conservative K18R mutant, which exhibited markedly reduced lactylation in cells (Fig 2F).

To directly examine endogenous METTL1 K18 lactylation in the context of aging, we isolated primary PMs from young and aged mice, immunoprecipitated METTL1, and analyzed the precipitates by mass spectrometry. We detected lactylation at mouse METTL1 K12 (the residue corresponding to human K18) in aged macrophages (Supplementary Fig 2F), whereas no lactylation signal was observed in young macrophages. To enable sensitive and specific detection, we generated a custom rabbit polyclonal antibody targeting METTL1 lactylated at K18 (Supplementary Fig 2G). This antibody did not recognize the K18R or K18Q mutants (Supplementary Fig 2H). Using this antibody, we confirmed that lactate treatment increased METTL1 K18 lactylation (Fig 2G), and AARS1 knockdown abolished this increase (Fig 2H). Furthermore, K18 lactylation was elevated in PBMCs isolated from elderly human donors (Fig 2I), and also in PBMCs and spleen tissue from aged mice (Figs 2J and 2K).

We next assessed the functional impact of K18 lactylation. To test this, we generated METTL1 constructs as either WT (lysine; K), charge-conservative mutant (arginine; R), and charge-neutralizing mutant (glutamine; Q)^42^. The K18R mutation retains the positive charge and cannot be lactylated, serving as a lactylation-resistant control. The K18Q mutation neutralizes the positive charge of lysine, thereby recapitulating the charge-neutralizing effect of lactylation. Reconstitution of METTL1-knockout HEK293T cells (Supplementary Fig 2I) with K18Q mutant resulted in a loss of m^7^G methyltransferase activity (Fig 2L and Supplementary Fig 2J). The K18Q mutant exhibited markedly reduced activity even in the absence of lactate treatment, consistent with its constitutive charge-neutralizing effect. In contrast, reconstitution with the K18R mutant did not affect the activity (Fig 2L). Importantly, lactate treatment reduced the enzymatic activity of wild-type METTL1 but had no effect on the K18R mutant (Fig 2L and Supplementary Fig 2J), indicating that K18 lactylation mediates the lactate-induced inhibition. To establish a direct causal link, we employed a genetic codon expansion (GCE) system^43^ to site-specifically incorporate lactylated lysine at position 18 (Fig 2M). Expression of K18-lactylated METTL1 in mammalian cells through GCE system abrogated enzymatic activity (Fig 2N and Supplementary Fig 2K).

Molecular dynamics (MD) simulations using the AlphaFold structure of METTL1 and WDR4 showed that K18-lactylated complex exhibits a significantly prolonged relaxation time compared with the unmodified (WT) complex and suggested that lactylation at K18 may destabilize the METTL1-WDR4 complex (Fig 2O). This observation provides the preliminary evidence that lactylation may affect the complex formation of METTL1-WDR4, which is consistent with the previous study that pi-pi interactions between N-terminus of METTL1 and C-terminus of WDR4 contributes to extensive and ordered RNA-binding interface^27^. Consistent with this prediction, co-immunoprecipitation experiments confirmed impaired METTL1-WDR4 binding for the K18Q mutant (Fig 2P). Additionally, lactate treatment led to impaired interaction between METTL1 and WDR4 (Supplementary Fig 2L). To quantitatively assess the affinity change, we purified WT METTL1, METTL1 K18R, METTL1 K18Q, and WDR4 proteins (Supplementary Figs 2M and 2N). MicroScale Thermophoresis (MST) analysis indicated that the lactylation-resistant K18R mutant retained similar WDR4-binding affinity as WT METTL1, whereas the charge-neutralizing K18Q mutant exhibited approximately six-fold lower affinity (Fig 2Q).

Collectively, these findings demonstrate that AARS1-mediated lactylation of METTL1 at the K18 residue impairs its methyltransferase activity by disrupting METTL1-WDR4 interaction, thereby establishing a molecular link between metabolic reprogramming and epitranscriptomic regulation.

### METTL1 forms biomolecular condensates essential for m^7^G deposition, a process impaired by lactylation

Given that the lactylated K18 residue resides within the intrinsically disordered region (IDR) of METTL1 (Fig 3A), a domain known to promote biomolecular condensate formation, we hypothesized that lactylation at this site modulates the phase separation capacity of METTL1, thereby regulating its enzymatic activity. Consistent with this hypothesis, endogenous METTL1 exhibited a punctate distribution (Fig 3B), suggesting that phase separation may contribute to METTL1 function.

**Fig 3.**
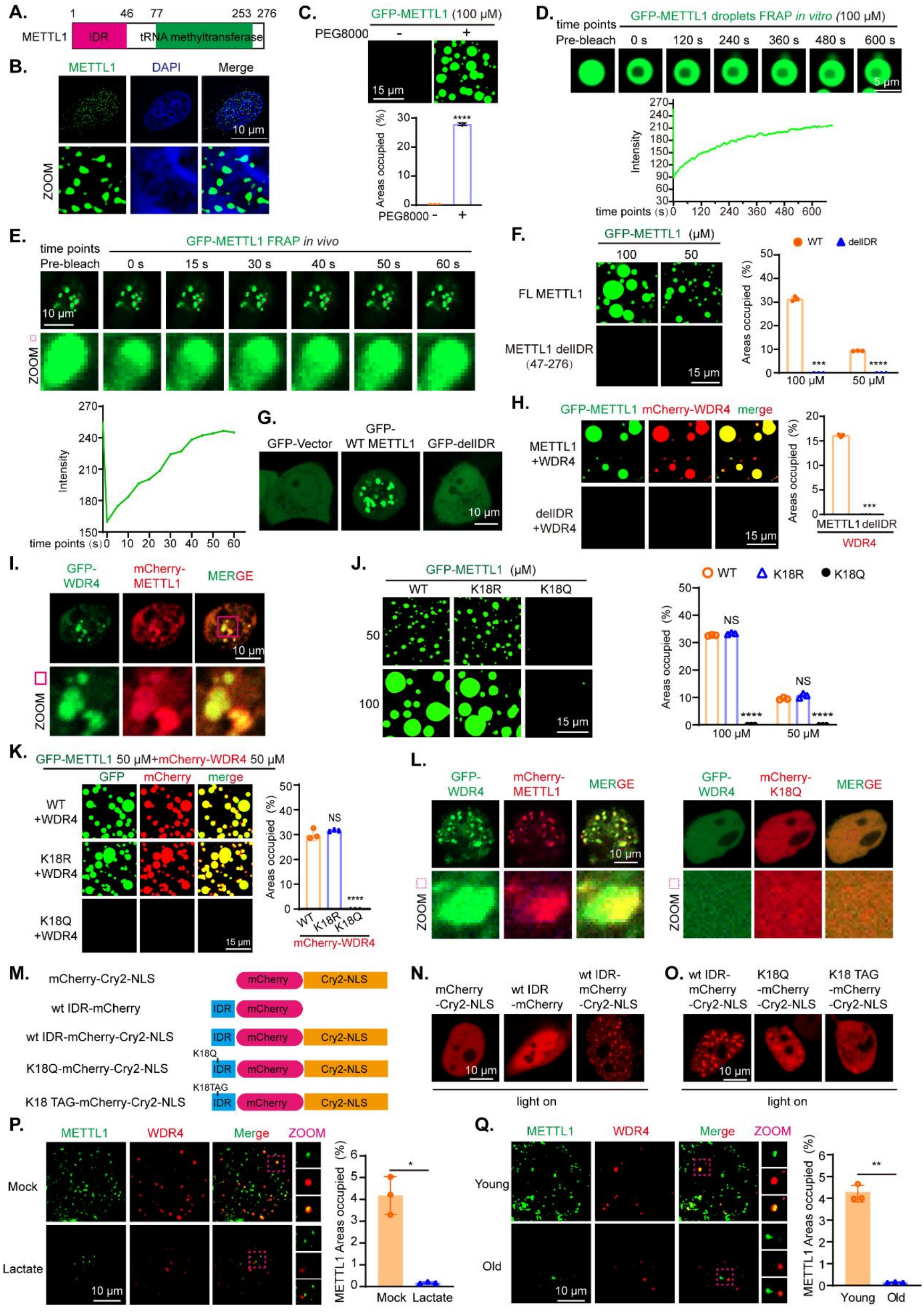
METTL1 forms biomolecular condensates essential for m^7^G deposition. A) Schematic diagram of METTL1 according to ESpritz software. B) Structured illumination microscopy (SIM) imaging of endogenous METTL1 protein in HeLa cells. Scale bar, 10 μm. C) *In vitro* phase separation assay (top) and quantification analysis (bottom) of GFP-METTL1 condensates (100 μM) without or with 7% (w/v) PEG8000. Scale bar, 15 μm. D) Representative image of GFP-METTL1 condensate formed *in vitro* before and after photobleaching (top). Quantification of FRAP analysis of GFP-METTL1 (100 μM) in the presence of 7% PEG8000 *in vitro* (bottom). Scale bar, 5 μm. E) Representative image of GFP-METTL1 condensate formed in HeLa cells before and after photobleaching (top). Quantification of FRAP analysis of GFP-METTL1 (bottom). Scale bar, 10 μm. F) *In vitro* phase separation assay (left) and quantification analysis (right) of GFP-METTL1 and GFP-METTL1 delIDR with indicated concentrations. Scale bar, 15 μm. G) Representative image of HeLa cells transfected with the indicated plasmids. Scale bar, 10 μm. H) *In vitro* phase separation assay (left) and quantification analysis (right) of GFP-METTL1 and GFP-METTL1 delIDR (25 μM) with mCherry-WDR4 (25 μM). Scale bar, 15 μm. I) Representative image of HeLa cells transfected with GFP-METTL1 and mCherry-WDR4. Scale bar, 10 μm. J) *In vitro* phase separation assay (left) and quantification analysis (right) of GFP-METTL1, GFP-METTL1 K18R, and GFP-METTL1 K18Q condensates in the presence of 7% PEG8000. K) *In vitro* phase separation assay (left) and quantification analysis (right) of GFP-METTL1, GFP-METTL1 K18R, and GFP-METTL1 K18Q condensates (50 μM) with mCherry-WDR4 (50 μM). L) Representative image of HeLa cells transfected with GFP-WDR4 and mCherry-METTL1 or mCherry-METTL1 K18Q. Scale bar, 10 μm. M) Schematic representation of the “optoDroplets” optogenetic platform, and “opto” constructs consist of METTL1 IDR or mutations fused to mCherry, the Cry2PHR domain, and inserted with NLS signal (Cry2-NLS). N, O) Representative images of light-induced puncta of different “opto” constructs in (M). P, Q) Structured illumination microscopy (SIM) imaging (left) and quantification analysis (right) of endogenous METTL1 and WDR4 protein in primary macrophages treated with control vehicle or sodium lactate (10 mM) for 24 h (P) or in primary macrophages isolated from young and old mice (Q). Scale bar, 10 μm. Data were collected and expressed as mean ± SD from three independent experiments. Student’s t-test (C, F, H, P, and Q) and a one-way ANOVA (J and K) were performed, with \**p* < 0.05, \*\**p* < 0.01, \*\*\**p* < 0.001, and \*\*\*\**p* < 0.0001.

To directly test whether these puncta represent METTL1 condensates, we purified recombinant METTL1 (Supplementary Fig 2N) and performed *in vitro* phase separation assays. Purified GFP-METTL1 protein underwent phase separation with the crowding reagent PEG8000 but not with Ficoll (Fig 3C and Supplementary Fig 3A). Additionally, purified GFP protein could not form droplets in the presence of PEG8000 even at a concentration of 200 μM (Supplementary Fig 3B), indicating that GFP-METTL1 condensate formation was not due to the GFP tag. Treatment with 1,6-hexanediol (1,6-HEX), which is more effective at disrupting hydrophobic or aromatic interactions between low-complexity domains, inhibited METTL1 condensate formation (Supplementary Fig 3C). Furthermore, METTL1 condensate formation was concentration-dependent and sensitive to high salt conditions (Supplementary Figs 3D and 3E), and completely disrupted by proteinase K treatment (Supplementary Fig 3F). Fluorescence recovery after photobleaching (FRAP) analysis revealed that GFP-METTL1 condensates were dynamic, recovering rapidly after photobleaching (Fig 3D). Live imaging also showed that GFP-METTL1 condensates could fuse into larger droplets (Supplementary Fig 3G). Notably, mouse METTL1 formed condensates resembling those of its human counterpart (Supplementary Figs 3H-3J). To confirm that METTL1 also forms condensates in a cellular context, we transfected GFP-METTL1 into HeLa cells. Similar to the *in vitro* observations, GFP-METTL1 exhibited a punctate distribution and, importantly, showed rapid fluorescence recovery after photobleaching (Fig 3E), confirming that METTL1 forms dynamic liquid-like condensates in living cells.

To determine the contribution of the IDR to phase separation, we generated a METTL1 variant lacking residues 1-46 (METTL1 delIDR, corresponding to residues 47-276). Unlike full-length METTL1, purified METTL1 delIDR failed to form condensates, even at a concentration of 100 μM (Fig 3F and Supplementary Fig 3K). Consistent with these *in vitro* results, GFP-METTL1, but not GFP-METTL1 delIDR, formed condensates in cells (Fig 3G). Transfection with GFP vector alone did not produce punctate signals (Fig 3G), ruling out the possibility that transfection induces spontaneous protein aggregation. Given the critical interaction between METTL1 and WDR4 for catalytic activity^27,28^, we examined their co-condensation. Purified mCherry-WDR4 (Supplementary Fig 2M) was efficiently recruited into METTL1 droplets, whereas METTL1-delIDR failed to co-condense with WDR4 (Fig 3H). Similarly, in cells expressing wild-type METTL1, co-condensation of METTL1 with WDR4 was observed as punctate colocalization (Fig 3I). We next investigated whether condensate formation influences the enzymatic activity of METTL1. Reconstitution of METTL1-knockout HEK293T cells with METTL1 delIDR (Supplementary Fig 3L) revealed that IDR deletion severely impaired m^7^G deposition (Supplementary Fig 3M). These results indicate that phase separation facilitates the functional assembly of METTL1 and WDR4 and is critical for m^7^G methlytransferase activity.

Given K18’s location within the IDR, we hypothesized that lactylation may affect METTL1 phase separation. While the K18R mutant retained condensate-forming ability, the charge-neutralizing K18Q mutation abolished phase separation *in vitro* (Fig 3J and Supplementary Fig 2N). mCherry-WDR4 was efficiently recruited into METTL1 and METTL1 K18R droplets, METTL1 K18Q failed to co-condense with WDR4 (Fig 3K). To confirm that METTL1 K18 lactylation also affects condensate formation in a cellular context, we transfected GFP-METTL1 K18Q into HeLa cells. Similar to the *in vitro* observations, GFP-METTL1 K18Q exhibited an even distribution in the nucleus (Supplementary Fig 3N), and could not form foci with WDR4 (Fig 3L). In contrast, WT METTL1 efficiently recruits WDR4 into condensates (Fig 3L). To further establish the role of METTL1 IDR in driving phase separation *per se*, we fused the METTL1 IDR (residues 1-46) with Cry2-based optodroplet system (mCherry-Cry2-NLS) and observed that fusing METTL1 IDR to the optogenetic module was sufficient to drive robust phase separation in cells (Figs 3M and 3N), showing fusion and fission events (Supplementary Fig 3O). Whereas optogenetic module or mCherry-METTL1 IDR could not form condensates *per se* (Figs 3M and 3N). To further validate the effect of K18 lactylation on phase separation, we employed a genetic codon expansion (GCE) system to site-specifically incorporate lactylated lysine (K18lac) into METTL1 (Fig 2M). Coupled with the Cry2-based optodroplet system, which allows spatiotemporally controlled induction of protein condensation in living cells, we compared the light-induced clustering behavior of wild-type METTL1, the K18Q mutant, and the K18lac-modified METTL1 (Fig 3O). We observed that both the K18Q mutant and, importantly, the K18lac-modified METTL1 exhibited markedly impaired clustering (Fig 3O). These results definitively establish that lactylation at K18, rather than merely a change in charge, directly suppresses METTL1 phase separation in living cells.

Having established this causal link using both genetic mimicry and authentic lactylation, we next asked whether physiological lactate elevation could phenocopy this effect. Treatment of cells with 10 mM sodium lactate, which recapitulates the intracellular lactate levels observed in aged macrophages, significantly reduced the size and number of METTL1 puncta (Supplementary Fig 3P) and diminished METTL1-WDR4 colocalization (Fig 3P), indicating that lactate-induced lactylation disrupts the functional assembly of the METTL1-WDR4 complex. K18Q formed significantly fewer puncta, and lactate-mediated inhibition of METTL1 condensate was ineffective in METTL1 KO cells reconstituted with K18Q (Supplementary Fig 3P). To determine whether this regulatory axis is operational during natural aging, we examined METTL1-WDR4 colocalization in macrophages from young and aged mice. Strikingly, aged macrophages exhibited a marked reduction in METTL1-WDR4 co-localized puncta compared to young macrophages (Fig 3Q), suggesting that the lactylation-dependent disruption of METTL1-WDR4 co-condensates is associated with immunosenescence.

Together, these findings demonstrate that METTL1 forms dynamic biomolecular condensates that serve as m⁷G deposition platforms, with phase separation facilitating the assembly of the METTL1-WDR4 complex. Importantly, K18 lactylation directly disrupts this condensate formation, establishing a mechanistic link between metabolic modification and impaired epitranscriptomic regulation.

### METTL1 deposits m^7^G modification on *MAVS* mRNA to promote its stability

Having elucidated the molecular mechanism by which lactylation regulates METTL1 condensates, we next investigated the functional consequences of METTL1 for transcriptome maintenance. RNA sequencing (RNA-seq) using RNAs isolated from WT and Mettl1 KO RAW264.7 cells revealed 1,368 upregulated and 1,922 downregulated mRNAs (Fig 4A). Parallel m^7^G methylated RNA immunoprecipitation sequencing (m^7^G-MeRIP-seq) confirmed METTL1 as an m^7^G writer in macrophages, revealing reduced global m^7^G methylation in KO cells (Fig 4B). Metagene analysis indicated similar global m^7^G distribution patterns between the two genotypes, with peaks enriched near coding sequences and 3’UTRs (Fig 4C), consistent with the typical distribution of internal m^7^G modifications. Integration of the RNA-seq and m^7^G-MeRIP-seq datasets identified 142 transcripts with both reduced m^7^G modification and decreased mRNA expression (Fig 4D). Pathway enrichment analysis showed that these downregulated and hypomethylated transcripts were strongly associated with viral infection responses (Fig 4E), and included *Mavs*, *Smpd1*, *Psmd2*, *Psmd4*, *Ifitm2*, *Ifitm3*, *Ifi27*, and *Myd88*. Among these, *Mavs* mRNA showed the most substantial reduction (Supplementary Fig 4A). Given MAVS plays a central role in antiviral signaling, we focused on METTL1-mediated regulation of *Mavs* mRNA in subsequent experiments.

**Figure 4.**
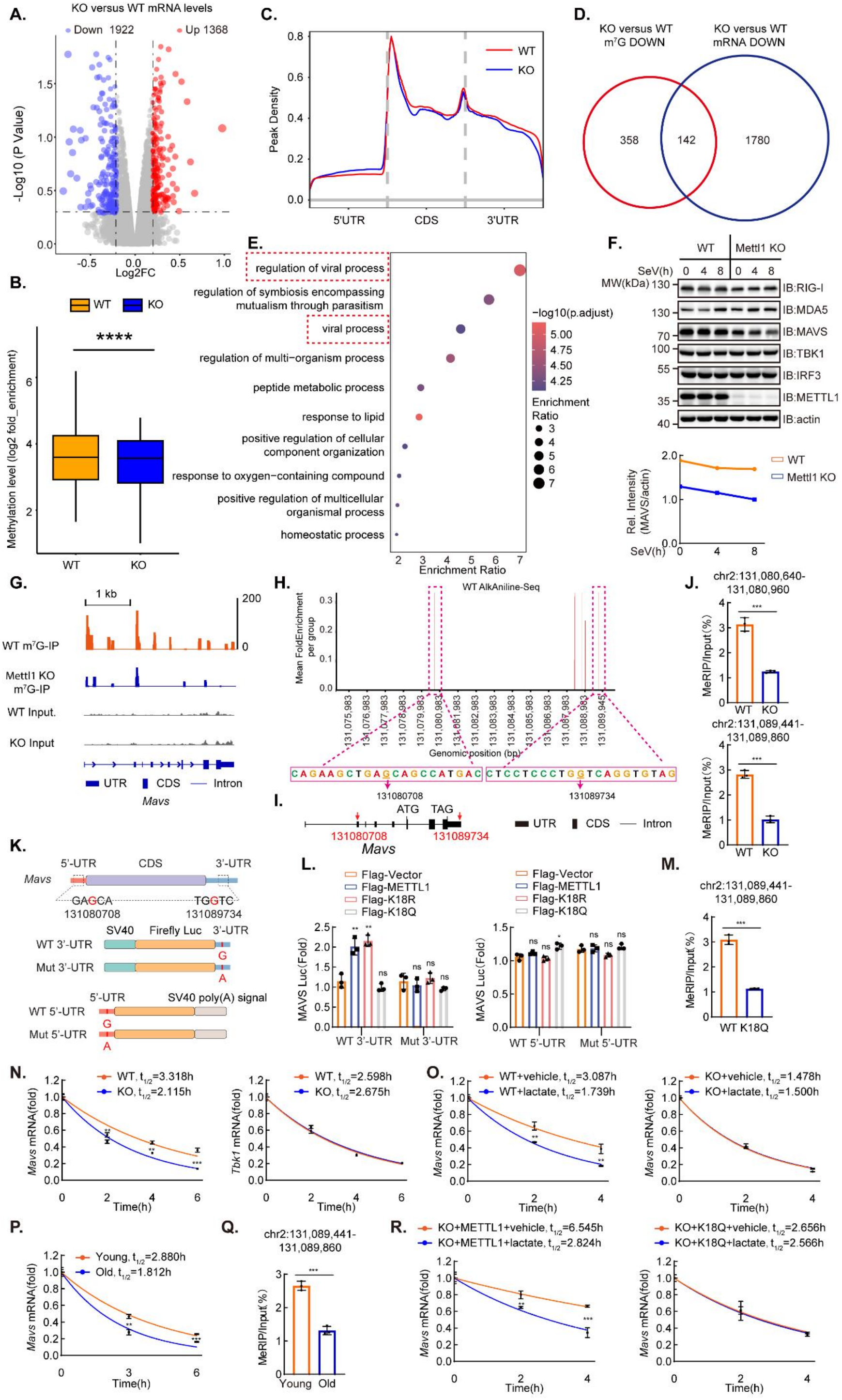
METTL1 deposits m^7^G modification on *MAVS* mRNA to promote its stability. A) Volcano plot showing differentially expressed genes between WT and Mettl1 KO (KO) RAW264.7 cells, with cutoffs of *p* ≤ 0.05 and fold change ≥ 0.25. B) Box plot showing the frequency of the clusters containing different m^7^G counts from WT and KO RAW264.7 cells (*p* = 4.72710909441299 × 10^-5^, Wilcoxon test). Boxes represent the 25th–75th percentile (line at the median). C) Metagene analysis of m^7^G peaks identified on mRNAs from WT and KO RAW264.7 cells. D) Venn diagram showing the numbers of transcriptionally repressed transcripts with significantly fewer modified by m^7^G. E) KEGG pathway analysis of the overlapped genes identified in D). F) Immunoblot (up) and quantification analysis (bottom) of antiviral signaling molecules in WT and KO RAW264.7 cells infected with SeV. G) IGV plot displaying specific m^7^G peaks on *Mavs* transcripts from m^7^G-MeRIP-Seq. H) AlkAniline sequencing of *Mavs* mRNA from WT RAW264.7 cells with two overlapping sites highlighted. Mean Fold Enrichment per group=[(Treat m^7^G ratio) - (Input m^7^G ratio)] / 3, m^7^G ratio = (m^7^G count) / (total read coverage at this site). I) A gene map indicating the genomic position of two highlighted sites in H). J) m^7^G-RIP-qPCR analysis of *Mavs* mRNA in WT and KO RAW264.7 cells. K) The structure chart (top) showing the predicted m^7^G motifs in the 5’UTR and 3’UTR of MAVS. The design and structure of luciferase reporters (bottom). L) Relative luciferase activity of WT or mutation (Mut) of MAVS luciferase reporter in HEK293T cells transfected with the indicated plasmids. M) m^7^G-RIP-qPCR analysis of *Mavs* mRNA in KO RAW264.7 cells transfected with the plasmids expressing Flag-METTL1, or K18Q. N) qRT-PCR analysis of *Mavs* (left) and *Tbk1* (right) mRNA degradation in WT and KO RAW264.7 cells infected with SeV followed by actinomycin-D treatment. O) qRT-PCR analysis of *Mavs* mRNA degradation in the presence or absence of sodium lactate. P, Q) qRT-PCR analysis of *Mavs* mRNA degradation (P) and m^7^G-RIP-qPCR analysis of *Mavs* mRNA (Q) in young and old PMs. R) qRT-PCR analysis of *Mavs* mRNA degradation in KO cells transfected with the plasmids expressing Flag-METTL1 (left), or K18Q (right) in the presence or absence of sodium lactate. Data were collected and expressed as mean ± SD from three independent experiments. Student’s t-test (J, M, N, O, P, Q, and R) and a two-way ANOVA (L) were performed, with ns *p* > 0.05, \**p* < 0.05, \*\**p* < 0.01, \*\*\**p* < 0.001, and \*\*\*\**p* < 0.0001.

In light of the pronounced downregulation of genes in antiviral pathways, we examined key antiviral signaling molecules. At baseline, *Mavs* mRNA and MAVS protein levels were already significantly reduced in Mettl1 KO cells (Supplementary Figs 4B, 0 h time point; Fig 4F, 0 h time point). Upon stimulation with Sendai virus (SeV), RT-qPCR revealed a persistent and specific reduction in *Mavs* mRNA levels, whereas other tested genes, including *Ddx58* (RIG-I), *Ifih1* (MDA5), *Tbk1*, and *Irf3*, were unaffected (Supplementary Fig 4B). Western blotting confirmed a sustained decrease in MAVS protein in Mettl1 KO cells, whereas no changes were detected in the other tested signaling molecules, including RIG-I, MDA5, TBK1, and IRF3 (Fig 4F and Supplementary Fig 4C). Notably, MAVS protein levels showed a consistent decrease in Mettl1 KO cells (Supplementary Figs 4D and 4E), regardless of infection with Vesicular Stomatitis Virus (VSV) or Encephalomyocarditis virus (EMCV), unlike other signaling molecules. To distinguish between post-transcriptional and post-translational mechanisms, we performed cycloheximide (CHX) chase and ribosome profiling (Ribo-seq) analyses. Cycloheximide (CHX) chase assays excluded accelerated protein degradation as the underlying cause of reduced MAVS levels (Supplementary Fig 4F). Although m^7^G modifications often influence translation, ribosome profiling (Ribo-seq) showed no significant difference in *Mavs* mRNA translation efficiency between KO and WT cells (Supplementary Fig 4G). These results suggested that METTL1 regulates MAVS expression primarily at the level of mRNA stability.

To elucidate the mechanism by which METTL1 regulates MAVS protein expression, we analyzed m^7^G-MeRIP-seq data with Integrated Genomics Viewer (IGV), which revealed abundant m^7^G peaks distributed across the *Mavs* mRNA transcript. These peaks were markedly diminished in Mettl1 KO cells (Fig 4G). To pinpoint the m^7^G sites at nucleotide resolution in *Mavs* mRNA, we performed AlkAniline-seq and detected two putative sites located in the 5’UTR (chr2: 131080708) and 3’UTR (chr2: 131089734) that overlapped with MeRIP-seq peaks (Figs 4H and 4I). The 3’UTR site (CCTGG) harbors the canonical degenerate motif CC[U/C/G]GG (*p* = 4.6×10⁻¹⁹) (Supplementary Fig 4H). The 5’UTR site (CTGAGCAGC) does not perfectly match this motif but shows strong similarity to a related variant (C[A/C/G]GC[A/C/G]GC, *p* = 3.6×10⁻³³) (Supplementary Fig 4I). This analysis thus confirms that the *Mavs* sites are recognized via degenerate or related sequence contexts, consistent with the known flexibility of RNA modification enzymes. m^7^G-RIP-qPCR with primers targeting these regions (5’UTR: 131080640–131080960; 3’UTR: 131089441–131089860) further validated *Mavs* mRNA as an m^7^G target, revealing approximately 60% reduction in enrichment in KO cells (Fig 4J). We next investigated whether METTL1 similarly regulates *MAVS* mRNA m^7^G modification in human cells. m^7^G-RIP-qPCR in HEK293T cells revealed that METTL1 deficiency diminished m^7^G modification at the corresponding human 3’UTR (chr20: 3866943–3867144) and 5’UTR (chr20: 3854568–3854742) (Supplementary Fig 4J). To dissect the individual contributions of each site, we generated luciferase reporters carrying G-to-A mutations in the m^7^G motifs of the *Mavs* 3’UTR (131089734) or 5’UTR (131080708), based on the wild-type 3’UTR (chr2: 131089440–131089860) or 5’UTR (chr2: 131080640–131080960) luciferase reporter, respectively (Fig 4K). Dual-luciferase assays showed that METTL1 promoted the activity of the WT 3’UTR reporter, but had no effect on the 3’UTR mutant or on the 5’UTR constructs (WT or mutant) (Fig 4L). In line with the observation that K18R (but not K18Q) maintains enzymatic activity (Fig 2L), only K18R enhanced the WT 3’UTR reporter activity, whereas K18Q did not (Fig 4L). Actinomycin D chase assays measured the half-life of the chimeric transcripts bearing the WT 3’UTR. These assays demonstrated a significantly prolonged half-life for the WT 3’UTR reporter upon co-expression of METTL1 or K18R, but not with vector control or K18Q (Supplementary Fig 4K). Consistently, K18Q failed to enhance reporter activity, correlating with reduced m^7^G modification on *Mavs* mRNA in K18Q-expressing cells (Fig 4M). The lack of effect from the 5’UTR mutation suggests that this site may not be functionally relevant under the conditions tested, consistent with the observation that the 3’UTR is the primary regulatory region.

To test whether reduced m^7^G modification impairs *Mavs* mRNA stability, we performed an actinomycin D-based *in vitro* decay assay to measure turnover rates. *Mavs* mRNA degraded faster in KO cells than in WT cells (Fig 4N, left panel), whereas *Tbk1* mRNA turnover was unaffected (Fig 4N, right panel). Consistent with the finding that lactate induces METTL1 lactylation and reduces its enzymatic activity (Figs 1O and 2L), lactate treatment accelerated *Mavs* mRNA degradation, an effect that was abolished by Mettl1 knockout (Fig 4O). Given that aging leads to increased METTL1 lactylation and reduced enzymatic activity (Figs 1 and 2), we examined *Mavs* mRNA stability during aging. Consistently, *Mavs* mRNA in young peritoneal macrophages (PMs) exhibited a longer half-life and higher m^7^G modification than that in old PMs (Figs 4P and 4Q). As METTL1’s enzymatic activity is modulated by lactylation-dependent phase separation, we assessed its functional impact on *Mavs* mRNA stability. Strikingly, METTL1-delIDR and the lactylation-mimetic K18Q mutant both led to faster *Mavs* mRNA turnover than WT METTL1 (Supplementary Fig 4L). Importantly, lactate treatment reduced *Mavs* mRNA stability in KO cells reconstituted with WT METTL1, but exerted no effect on cells reconstituted with K18Q (Fig 4R), confirming that K18 lactylation specifically mediates the lactate-induced destabilization of *Mavs* mRNA.

Together, our findings demonstrate that METTL1 promotes MAVS protein expression primarily by stabilizing *Mavs* mRNA through m^7^G modification, a process that is dependent on its lactylation-regulated phase separation.

### METTL1 is essential for RNA virus-induced type I interferon signaling

Building on our discovery that METTL1 maintains MAVS mRNA stability through m^7^G modification, we further investigated its role in RIG-I-like receptor (RLR) signaling. In Mettl1 KO RAW264.7 cells, infection with SeV or VSV resulted in significantly lower expression of *Ifnb* and *Cxcl10*, as well as diminished IFN-β production compared to WT cells (Figs 5A and 5B). This defect was confirmed using two independent Mettl1 KO clones, both of which showed decreased *Ifnb* expression upon SeV infection (Supplementary Figs 5A and 5B). Similar reductions in *Ifnb*, *Ccl5*, and *Cxcl10* as well as IFN-β production were observed following stimulation with the RIG-I/MDA5 agonists Poly(I:C) LMW and HMW (Supplementary Figs 5C and 5D). Notably, reconstitution of WT METTL1, but not the catalytically dead mutant METTL1 L160A/D163A^44^, restored interferon and ISGs expression in KO cells (Fig 5C). Additionally, knockdown of WDR4, a core component of m^7^G methyltransferase complex^28^, significantly affected m^7^G deposition and impaired the SeV-induced *Ifnb* and *Cxcl10* expression as well as IFN-β production (Supplementary Figs 5E and 5F). These results indicate that the enzymatic activity of METTL1 is critical for its contribution to antiviral type I interferon responses.

**Figure 5.**
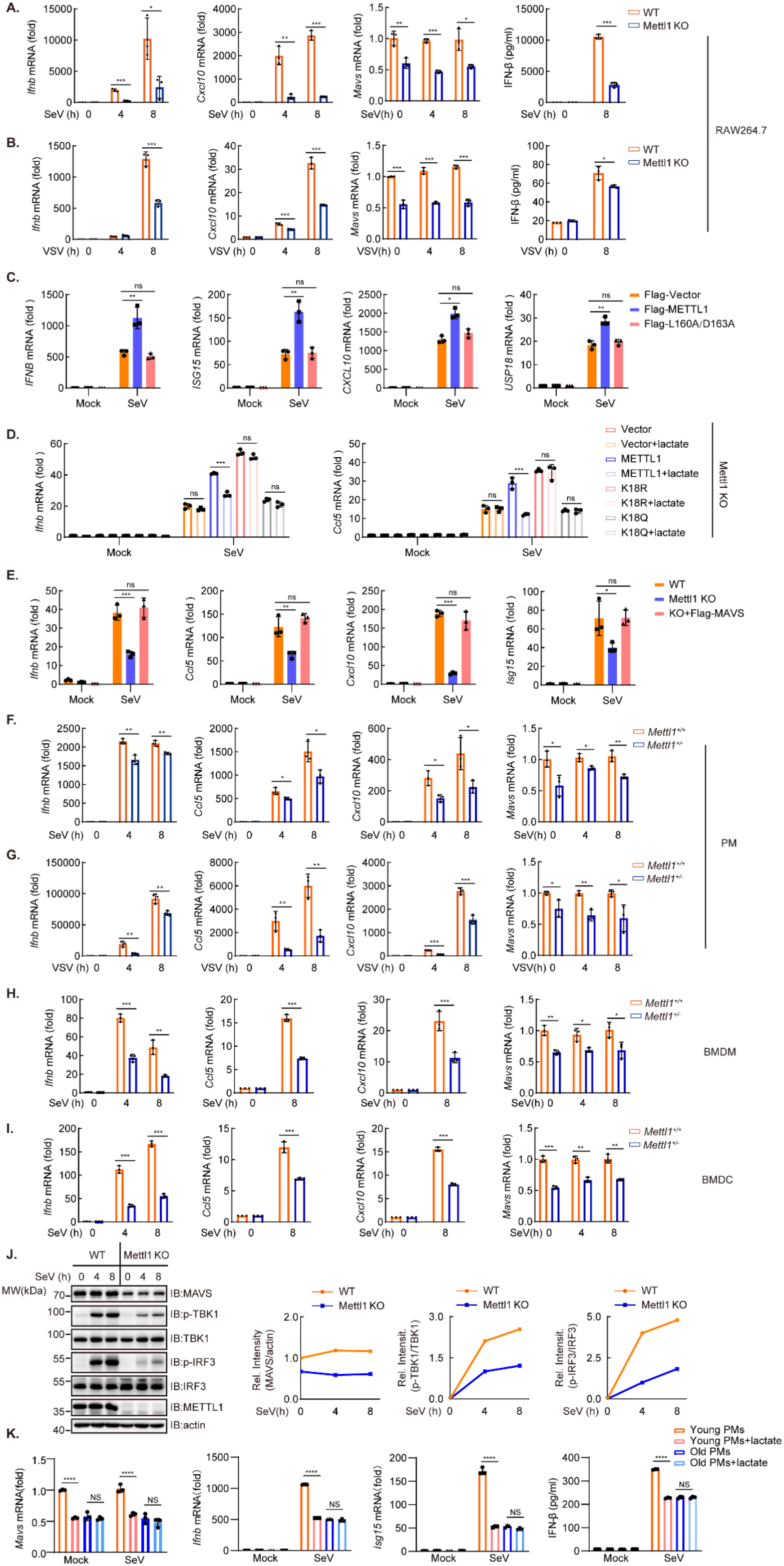
METTL1 is essential for RNA virus-induced type I interferon signaling. A, B) qRT-PCR analysis of *Ifnb*, *Cxcl10*, and *Mavs* mRNA expression, and ELISA analysis of IFN-β from WT and Mettl1 KO RAW264.7 cells infected with SeV (A) and VSV (B) for indicated time points. C) qRT-PCR analysis of *IFNB*, *ISG15*, *CXCL10*, and *USP18* from METTL1 KO HEK293T cells transfected with the plasmids expressing Flag-METTL1 and L160A/D163A followed by SeV infection. D) qRT-PCR analysis of *Ifnb* (left) and *Ccl5* (right) from Mettl1 KO RAW264.7 cells transfected with the plasmids expressing Flag-METTL1, K18R and K18Q, followed by 10 mM lactate treatment and subsequent SeV infection. E) qRT-PCR analysis of *Ifnb*, *Ccl5*, *Cxcl10*, and *Isg15* from WT, Mettl1 KO, and Flag-Mavs overexpressed Mettl1 KO RAW264.7 cells infected with SeV. F, G) qRT-PCR analysis of *Ifnb*, *Ccl5*, *Cxcl10*, and *Mavs* mRNA expression from *Mettl1^+/+^* and *Mettl1^+/-^* PMs infected with SeV (F) and VSV (G). H, I) qRT-PCR analysis of *Ifnb*, *Ccl5*, *Cxcl10* and *Mavs* mRNA expression from *Mettl1^+/+^* and *Mettl1^+/-^* BMDMs (H) and BMDCs (I) infected with SeV. J) Immunoblot analysis of MAVS, total and phosphorylated (p-) TBK1, total and phosphorylated (p-) IRF3 in lysates of WT and Mettl1 KO RAW264.7 cells infected with SeV. For the densitometric analysis (right), bands were normalized with individual actin, and phosphorylated protein over the total amount of that protein was determined. K) qRT-PCR analysis of *Mavs*, *Ifnb*, *Isg15*, and ELISA analysis of IFN-β from PMs isolated from young and old mice followed by 10 mM sodium lactate treatment and subsequent SeV infection. Data were collected and expressed as mean ± SD from three independent experiments. Student’s t-test (A, B, F, G, H, and I) and a two-way ANOVA (C, D, E, and K) were performed, with ns *p* > 0.05, \**p* < 0.05, \*\**p* < 0.01, \*\*\**p* < 0.001, and \*\*\*\**p* < 0.0001.

Given our previous demonstration that METTL1 phase separation regulates its enzymatic activity, we next tested whether the phase separation-deficient mutant could rescue the immune defect in Mettl1 KO cells. Reconstitution with the IDR deletion mutant (delIDR), which cannot undergo phase separation, failed to restore *Ifnb* or ISG expression and IFN-β production upon viral infection (Supplementary Fig 5G), indicating that condensate formation of METTL1 is indispensable for METTL1’s immune function. Since lactylation at K18 was shown to disrupt METTL1 phase separation (Fig 3), we further examined the charge-neutralizing K18Q mutant. Similar to delIDR, K18Q failed to rescue type I interferon responses in KO cells (Fig 5D). In contrast, the K18R mutant restored interferon expression to levels comparable to wild-type METTL1 (Fig 5D). Importantly, lactate treatment, which induces METTL1 lactylation, significantly suppressed interferon expression only in cells reconstituted with wild-type METTL1, whereas cells expressing K18R or K18Q were resistant to this inhibition (Fig 5D and Supplementary Fig 5H). These results demonstrate that lactylation of METTL1 at K18 impairs antiviral immunity by disrupting phase separation. Consistent with the inhibitory effect of lactylation, knockdown of AARS1 (Supplementary Fig 5I left panel), which catalyzes METTL1 K18 lactylation, significantly reduced METTL1 lactylation (Fig 2H), increased *Mavs* mRNA levels, and enhanced SeV-induced *Ifnb* and *Cxcl10* expression as well as IFN-β production (Supplementary Fig 5I right panel).

Given that METTL1 deficiency led to diminished *Mavs* mRNA levels (Figs 5A and 5B), we next asked whether MAVS is the central molecule mediating the immune defect in METTL1-deficient cells. Reconstitution of MAVS (with a CMV promoter and a SV40 polyA signal, lacks the endogenous 5’UTR and 3’UTR of MAVS) in METTL1 KO cells completely restored the defective interferon response (Fig 5E and Supplementary Fig 5J). These results indicate that MAVS is a critical downstream effector of METTL1 in RNA viral-induced type I interferon signaling. To validate these findings in primary immune cells, we used *Mettl1*^+/-^ mice (Supplementary Fig 5K), as complete METTL1 knockout was embryonically lethal^45^. PMs from heterozygous mice exhibited significantly reduced METTL1 protein levels (Supplementary Fig 5L left panel) and correspondingly attenuated interferon responses to SeV and VSV infection (Figs 5F and 5G) as well as Poly(I:C) stimulation (Supplementary Fig 5L right panel). This phenotype was further recapitulated in bone marrow-derived macrophages (BMDMs) and dendritic cells (BMDCs) following SeV challenge (Figs 5H and 5I), confirming that METTL1’s role in immune regulation is not cell-type specific. Consistently, *Mettl1* haplodeficiency also led to decreased *Mavs* expression in these primary macrophages (Figs 5F-5I).

Phosphorylation of TBK1 (p-TBK1) and IRF3 (p-IRF3) are downstream events in RLR signaling and serve as key markers of pathway activation. METTL1 deficiency led to significantly reduced levels of p-TBK1 and p-IRF3 upon SeV infection (Fig 5J) or Poly(I:C) HMW transfection (Supplementary Fig 5M) compared to WT cells. Consistent with the decreased *Mavs* mRNA levels in Mettl1 KO cells, we observed decreased MAVS protein expression with the deficiency of METTL1 (Fig 5J). Additionally, IRF3 dimerization and nuclear translocation were markedly impaired in Mettl1 KO RAW264.7 cells relative to WT controls after SeV infection (Supplementary Figs 5N and 5O). Collectively, these findings demonstrate that METTL1 is essential for RLR-mediated antiviral signaling. Our results establish METTL1 as a critical upstream regulator of the RLR cascade, with its phase separation capacity being indispensable for proper interferon signaling activation.

The striking parallels between METTL1 lactylation in immune cells and aged immune cells, both exhibiting reduced interferon responses, suggest that this pathway likely underlies immunosenescence. To directly test whether lactate accumulation during aging contributes to the interferon defect, we isolated PMs from young and aged mice. PMs from young mice exhibited higher *Mavs* expression than those from aged mice (Fig 5K left panel). Lactate treatment induced a decrease in *Mavs* expression in young macrophages but not in aged ones (Fig 5K left panel). Consistent with the changes in *Mavs* expression, lactate treatment significantly reduced SeV-induced *Ifnb* and *Isg15* expression as well as IFN-β production in young macrophages to levels comparable to those in untreated aged cells (Fig 5K). In contrast, aged macrophages showed no obvious reduction upon lactate treatment (Fig 5K), consistent with their already elevated endogenous lactate. This lactate-induced suppression was largely abolished in Mettl1 KO macrophages (Supplementary Fig 5P), indicating its dependence on METTL1. These findings provide functional evidence linking lactate-driven METTL1 dysregulation to the impaired interferon response characteristic of immunosenescence.

### METTL1 is essential for restricting viral infection *in vitro* and *in vivo*

Given the critical role of RLR signaling in suppressing RNA viral infection and the positive regulation of this pathway by METTL1, we hypothesized that METTL1 inhibits RNA viral replication. Indeed, VSV-GFP infection experiments revealed significantly elevated *VSV-G* mRNA (Fig 6A) and VSV-GFP protein levels (Fig 6B) in Mettl1 KO RAW264.7 cells compared to wild-type (WT) controls. Viral titers from culture supernatants further confirmed METTL1’s role in limiting VSV infectivity (Fig 6C). Immunofluorescence and flow cytometry analysis demonstrated enhanced VSV replication in METTL1-haplodeficient cells (Figs 6D and 6E). WT and Mettl1 KO RAW264.7 cells were further treated with a series of RNA viral infections. This antiviral function extended to other RNA viruses, with METTL1-deficient RAW264.7 cells showing increased SeV *P* RNA, SeV protein levels, and EMCV RNA accumulation (Supplementary Figs 6A and 6B). Similar enhancement of VSV and SeV infection was observed in *Mettl1^+/-^* PMs (Supplementary Figs 6C and 6D). To confirm that METTL1 restricts viral infection specifically through MAVS, we performed rescue experiments by reconstituting MAVS expression in Mettl1 KO macrophages. Transfection of a MAVS-expressing plasmid into Mettl1 KO cells restored virus-induced *Ifnb* and *Isg* expression (Fig 5E) and significantly suppressed SeV replication, as measured by SeV *P* mRNA levels (Supplementary Figs 6E). These results indicate that MAVS is a critical downstream effector of METTL1 in restricting viral infection.

**Figure 6.**
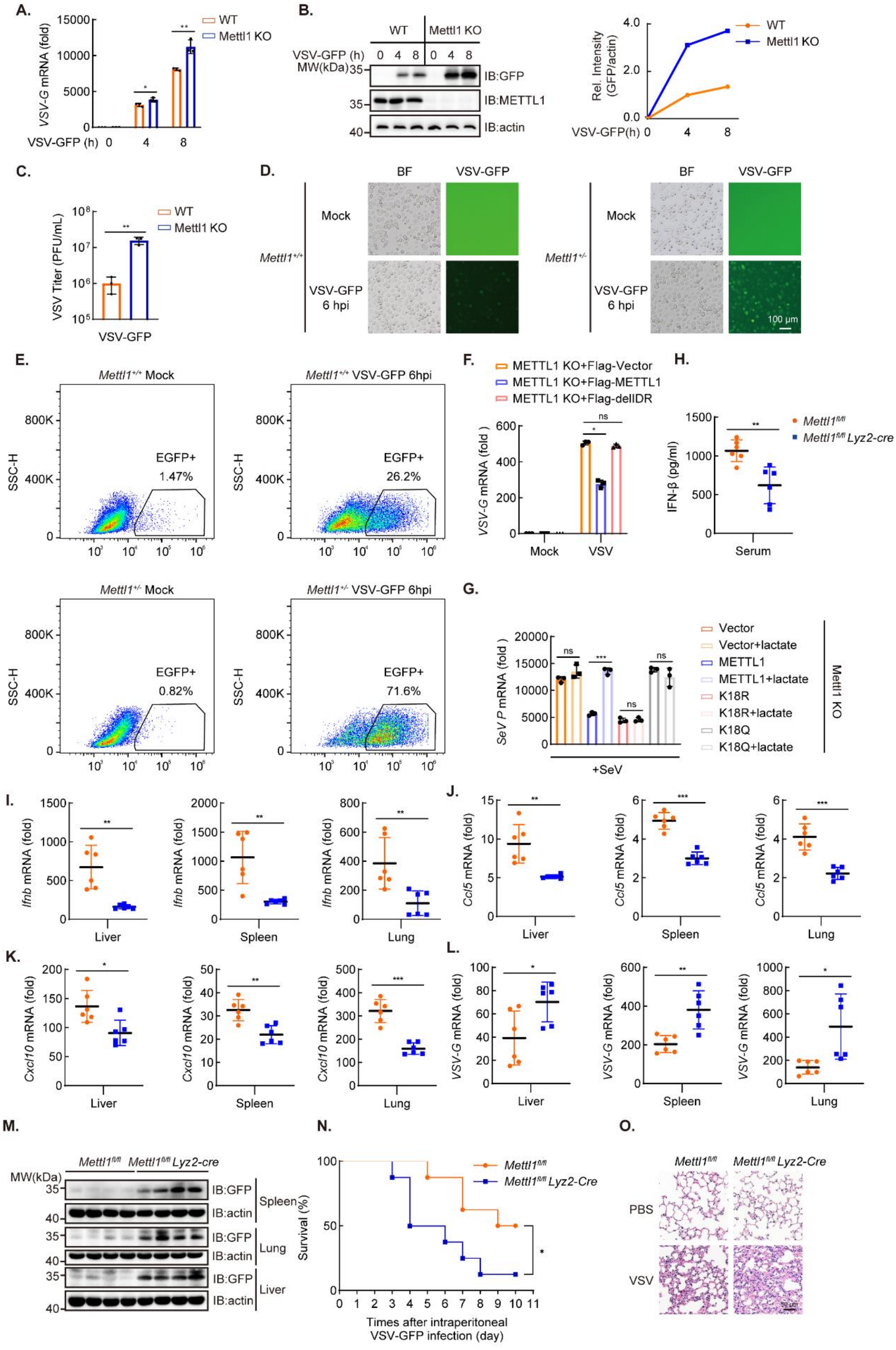
METTL1 is essential for restricting viral infection *in vitro* and *in vivo*. A, B) qPCR analysis of *VSV-G* mRNA (A) and immunoblot analysis of VSV-GFP (B) in WT and Mettl1 KO (KO) RAW264.7 cells infected with VSV. For the densitometric analysis (B right), bands were normalized with individual actin, and VSV-GFP over the total amount of that protein was determined. C) Plaque assay of VSV titers of the culture supernatant from WT and KO RAW264.7 cells infected with VSV-GFP (MOI =0.1) for 8h. D) Fluorescence microscopy of VSV-GFP replication in *Mettl1^+/+^* and *Mettl1^+/-^* PMs infected with VSV-GFP (MOI =0.1) for 6h (bright-field, left; GFP, right). Scale bar, 100 μm. E) Flow cytometry analysis of VSV-GFP replication in *Mettl1^+/+^* and *Mettl1^+/-^* PMs infected with VSV-GFP (MOI =0.1) for 6h. F) qRT-PCR analysis of *VSV-G* mRNA from METTL1 KO HEK293T cells transfected with the plasmids expressing Flag-METTL1 and delIDR followed by VSV infection. G) qRT-PCR analysis of *SeV P* mRNA from Mettl1 KO RAW264.7 cells transfected with the indicated plasmids, followed by 10 mM lactate treatment and subsequent SeV infection. H) ELISA analysis of IFN-β level in serum of *Mettl1^fl/fl^* and *Mettl1^fl/fl^ Lyz2*-Cre mice (n=6) infected for 12 h by intraperitoneal injection of VSV (2 × 10^7^ PFU per mouse). I, J, and K) qRT-PCR analysis of *Ifnb* (I), *Ccl5* (J), and *Cxcl10* (K) mRNA in the liver (left), spleen (middle), and lung (right) of *Mettl1^fl/fl^* and *Mettl1^fl/fl^* Lyz2-Cre mice (n=6) infected for 12 h by intraperitoneal injection of VSV (2×10^7^ PFU per mouse). L) qRT-PCR analysis of *VSV-G* mRNA in the liver (left), spleen (middle), and lung (right) of *Mettl1^fl/fl^* and *Mettl1^fl/fl^ Lyz2*-Cre mice (n=6) infected for 36 h by intraperitoneal injection of VSV (2×10^7^ PFU per mouse). M) Immunoblot analysis of VSV-GFP in lysates of *Mettl1^fl/fl^* and *Mettl1^fl/fl^ Lyz2*-Cre mice (n=4) infected for 36 h by intraperitoneal injection of VSV (2×10^7^ PFU per mouse). N) Survival (Kaplan–Meier curve) of *Mettl1^fl/fl^* and *Mettl1^fl/fl^ Lyz2*-Cre mice (n=8) injected intraperitoneally with VSV (1 × 10^8^ PFU per mouse). O) Hematoxylin-and-eosin-stained images of lung sections. Scale bar, 50 µm. Data were collected and expressed as mean ± SD from three independent experiments. Student’s t-test (A, C, H, I, J, K, and L) and a two-way ANOVA (F and G) were performed, with ns *p* > 0.05, \**p* < 0.05, \*\**p* < 0.01, \*\*\**p* < 0.001, and \*\*\*\**p* < 0.0001.

To link this antiviral function to METTL1’s phase separation and lactylation, we performed reconstitution experiments in Mettl1 KO cells. Expression of WT METTL1 restored the ability to restrict VSV replication, whereas the IDR deletion mutant (delIDR), which cannot undergo phase separation, failed to do so (Fig 6F), which is consistent with the observation that delIDR could not mount effective type I interferon response (Supplementary Fig 5G). Similarly, the lactylation charge-mimetic K18Q mutant, which also disrupts condensates, failed to restrict viral infection (Fig 6G). In contrast, the lactylation-resistant K18R mutant curtailed viral infection to levels comparable to WT METTL1 (Fig 6G). Importantly, lactate treatment, which induces METTL1 lactylation, significantly enhanced viral infection only in cells reconstituted with WT METTL1; cells expressing K18R or K18Q were resistant to this lactate-induced enhancement (Fig 6G).

To directly examine the physiological role of METTL1 *in vivo*, we first challenged *Mettl1^+/+^* and *Mettl1^+/-^* mice with VSV-GFP. *Mettl1^+/-^* mice exhibited significantly lower serum IFN-β levels (Supplementary Figs 6F) and reduced expression of *Ifnb*, *Ccl5*, and *Cxcl10* in the liver, lung, and spleen compared to wild-type controls (Supplementary Figs 6G-6I). Consistently, *VSV-G* mRNA and VSV protein levels were elevated in these tissues (Supplementary Figs 6J-6K), and lung histology revealed enhanced immune cell infiltration and tissue damage (Supplementary Fig 6L). Moreover, *Mettl1^+/-^* mice showed significantly decreased survival after VSV challenge (Supplementary Figs 6M).

To further determine whether METTL1 in macrophages specifically contributes to this antiviral defense, we generated myeloid-specific Mettl1 knockout mice (*Mettl1ᶠˡ/ᶠˡ Lyz2*-Cre) (Supplementary Fig 6N). Upon VSV infection, *Mettl1ᶠˡ/ᶠˡ Lyz2*-Cre mice produced lower levels of serum IFN-β (Fig 6H) and showed reduced *Ifnb*, *Ccl5*, and *Cxcl10* expression in the liver, spleen, and lung (Figs 6I–6K) compared to *Mettl1ᶠˡ/ᶠˡ* controls. Viral RNA and GFP protein accumulation were significantly enhanced in these organs (Figs 6L and 6M), and the conditional knockout mice were more susceptible to VSV infection, exhibiting shortened survival (Fig 6N). Histological analysis further showed exacerbated lung injury and immune infiltration in *Mettl1ᶠˡ/ᶠˡ Lyz2*-Cre mice (Fig 6O). Collectively, these findings demonstrate that METTL1-mediated m^7^G modification plays a crucial role in controlling RNA viral infection both *in vitro* and *in vivo*.

### Targeting METTL1 lactylation reverses age-related immune decline and viral susceptibility

We have established that METTL1 exerts an antiviral function and that lactylation of METTL1 inhibits its phase separation and enzymatic activity, thereby impairing type I interferon responses. Given that METTL1 lactylation is hyperactivated in aging individuals and contributes to impaired immune responses, we hypothesized that targeting METTL1 lactylation might reverse immunosenescence. To test this, we utilized β-alanine, a lactate analog that competitively inhibits lactylation^8^. *In vitro* lactylation assays confirmed β-alanine effectively suppresses AARS1-mediated METTL1 lactylation (Fig 7A), an effect replicated in sodium lactate/β-alanine-treated cells (Fig 7B). Functionally, β-alanine treatment mitigated lactate-induced suppression of *Mavs* and *Ifnb* expression (Fig 7C), confirming that reducing METTL1 lactylation can restore innate immune gene expression.

**Fig 7.**
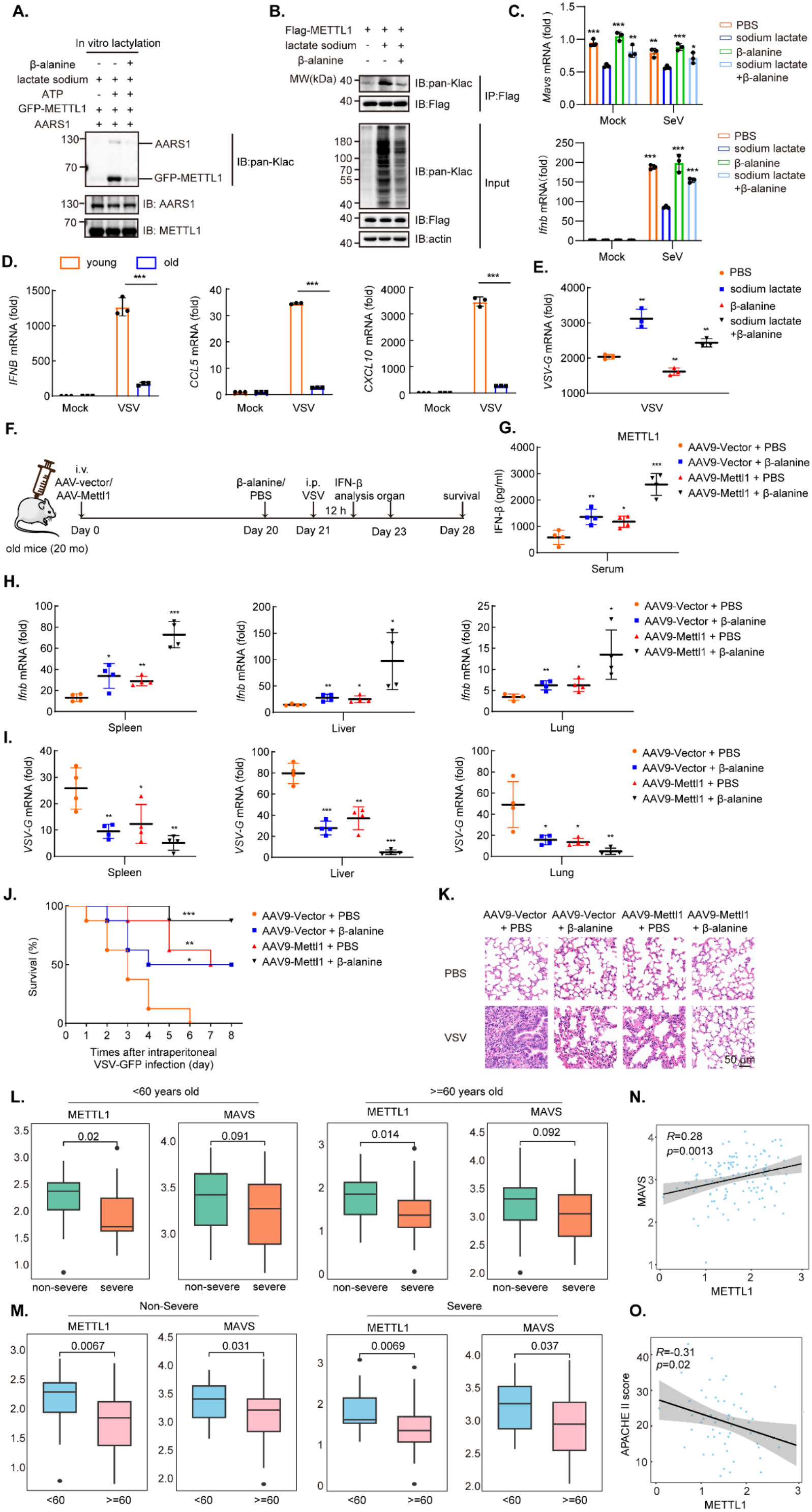
METTL1 lactylation impairs antiviral immunity in aging, and its restoration reverses immunosenescence. A) *In vitro* lactylation assay of purified GFP-METTL1 with AARS1 in the presence or absence of β-alanine. B) Immunoprecipitation analysis of METTL1 lactylation in HEK293T cells transfected with the plasmids expressing Flag-METTL1 treated with or without β-alanine. C) qRT-PCR analysis of *Mavs* and *Ifnb* expression of RAW264.7 cells with indicated treatment. D) qRT-PCR analysis of *IFNB* (left), *CCL5* (middle), and *CXCL10* (right) expression in PBMCs isolated from young and old human individuals following VSV infection. E) qRT-PCR analysis of *VSV-G* in PBMCs isolated from young human individuals with the indicated treatment. F) Experiment regimen schematic illustration of old mice (20 months old) injected with AAV-Mettl1 or AAV-vector followed with vehicle or β-alanine treatment and VSV challenge. G) ELISA analysis of IFN-β level in serum of old mice (four per group) with the indicated treatment and infection by intraperitoneal injection of VSV. H) qRT-PCR analysis of *Ifnb* mRNA in the spleen (left), liver (middle), and lung (right) of mice. I) qRT-PCR analysis of *VSV-G* mRNA in the spleen (left), liver (middle), and lung (right) of mice. J) Survival (Kaplan–Meier curve) of mice with the indicated treatment followed by injection intraperitoneally with VSV (1×10^8^ PFU per mouse). K) Hematoxylin-and-eosin-stained images of lung sections. Scale bar, 50 µm. L, M) Box plots showing METTL1 and MAVS expression between non-severe and severe groups of the same age category or between young (<60 years old) and older (>=60 years old) with similar disease severity (L and M; young non-severe n=26, young severe n=16, old non-severe n=23, old severe n=33; total n=98). N) Correlation analysis between METTL1 and MAVS expression in individuals with COVID-19; n=98. O) Correlation analysis between APACHE II scores and METTL1 expression in individuals with COVID-19, n=56. Data were collected and expressed as mean ± SD from three independent experiments. Student’s t-test (D) and a two-way ANOVA (C, E, G, H, and I) were performed, with ns *p* > 0.05, \**p* < 0.05, \*\**p* < 0.01, \*\*\**p* < 0.001, and \*\*\*\**p* < 0.0001.

We next asked whether this approach could counteract the functional immune decline observed in human aging. Older individuals show increased susceptibility to viral infections with more severe outcomes, largely due to immunosenescence^46,47^. Consistent with our findings in aged mouse macrophages (Fig 5K), PBMCs from old donors expressed significantly lower levels of *IFNB*, *CCL5*, and *CXCL10* than those from young donors (Fig 7D). To directly test whether inhibiting METTL1 lactylation could reverse this defect, we treated human PBMCs with lactate to model the aged metabolic environment. Treatment with β-alanine effectively suppressed lactate-enhanced viral replication in PBMCs from young donors (Fig 7E), indicating that pharmacological inhibition of METTL1 lactylation may restore antiviral immunity in the aged human context.

Given that both reduced METTL1 expression and increased METTL1 lactylation contribute to immune dysfunction in aged mice, we hypothesized that reversing both defects could enhance innate immunity. To assess therapeutic efficacy, we administered AAV-*Mettl1* or AAV-vector to aged mice (Supplementary Fig 7A), followed by β-alanine or PBS treatment, prior to lethal VSV challenge (Fig 7F). We first confirmed that β-alanine at the experimental dose (100 mg/kg) did not cause neuromuscular impairment in aged mice, as assessed by grip strength, rotarod, and treadmill performance (Supplementary Figs 7B–7D), nor did it induce obvious muscle morphological changes (Supplementary Figs 7E and 7F). Having established its safety, we next assessed the therapeutic efficacy of the dual approach. Dual treatment (AAV-*Mettl1* + β-alanine) elicited the highest serum type I interferon levels, surpassing either treatment alone (Fig 7G). Consistently, spleen, liver, and lung tissues from the dual-treatment group exhibited enhanced interferon expression and reduced viral loads (Figs 7H and 7I). While AAV-Mettl1 or β-alanine monotherapy improved survival, their combination provided the strongest protection (Fig 7J). Furthermore, hematoxylin-and-eosin staining showed less immune cell infiltration and tissue damage in the lungs of aged mice receiving dual treatment after VSV infection, compared to single-treatment groups (Fig 7K). In contrast, mice receiving AAV-vector with PBS succumbed rapidly, highlighting age-related immune vulnerability.

To examine whether METTL1 plays a parallel role in human antiviral responses, as it does in our mouse model, we reanalyzed published RNA-seq data from leukocytes derived from individuals with coronavirus disease 2019 (COVID-19)^47,48^. A total of 98 individuals were included. In this cohort, we categorized individuals not in the ICU in the “none-severe” group (n = 49) and placed individuals in the ICU in the “severe” group (n = 49), as in other studies^49^. 56 of the 98 individuals were older (≥60 years old), and the others belonged to the young group (<60 years old; n = 42). Analysis revealed that individuals with severe COVID-19 expressed lower levels of both METTL1 and MAVS, regardless of age group (Fig 7L). Furthermore, mirroring our *in vitro* findings, METTL1 and MAVS expression was consistently lower in older individuals compared to younger individuals, in both non-severe and severe groups (Fig 7M). Pearson’s correlation analysis indicated a significant positive correlation between METTL1 and MAVS expression levels (Fig 7N). As the APACHE II score assesses disease severity and prognosis (higher scores indicating more critical conditions), we observed a significant inverse correlation between METTL1 expression and clinical symptom severity (Fig 7O). These findings demonstrate that leukocyte METTL1 expression negatively correlates with both age and COVID-19 severity, suggesting that augmenting METTL1 levels may enhance immune function to combat viral infection. Additionally, we examined genes involved in lactate metabolism (LDHA and LDHB) and observed suggestive correlations with disease severity, which we elaborate in the Discussion (Supplementary Figs 7G and 7H).

Collectively, our study identifies METTL1 lactylation as a key mechanistic driver of age-related immunosenescence and demonstrates that combinatorial intervention-METTL1 gene supplementation and lactylation inhibition-rejuvenates antiviral immunity in these high-risk populations. This dual therapeutic strategy offers a promising approach to mitigate infection susceptibility in aging process.

## Discussion

Population aging poses a serious global challenge, with immunosenescence representing a major threat to human health. Aged individuals exhibit heightened susceptibility to pathogenic infections, particularly those caused by lethal viruses. Thus, elucidating the molecular basis of antiviral immunity decline in immunosenescence and developing targeted interventions are pressing scientific priorities. Aging is frequently accompanied by systemic metabolic dysregulation; however, the mechanistic links between such imbalances and immune decline remain poorly defined. Here, we identify METTL1 as a pivotal metabolic sensor. Under immunocompetent conditions, METTL1 undergoes phase separation to form biomolecular condensates, which install m^7^G modifications on MAVS mRNA to enhance its stability, thereby facilitating a robust antiviral response. In contrast, chronic lactate accumulation—induced by aging or chemotherapy—triggers METTL1 lactylation at K18, which acts as a molecular switch that dissolves these condensates and locks METTL1 in a hyperlactylated, inactive state (Fig 8). This mechanism provides a paradigmatic explanation for age-related susceptibility to viral infections.

**Fig 8.**
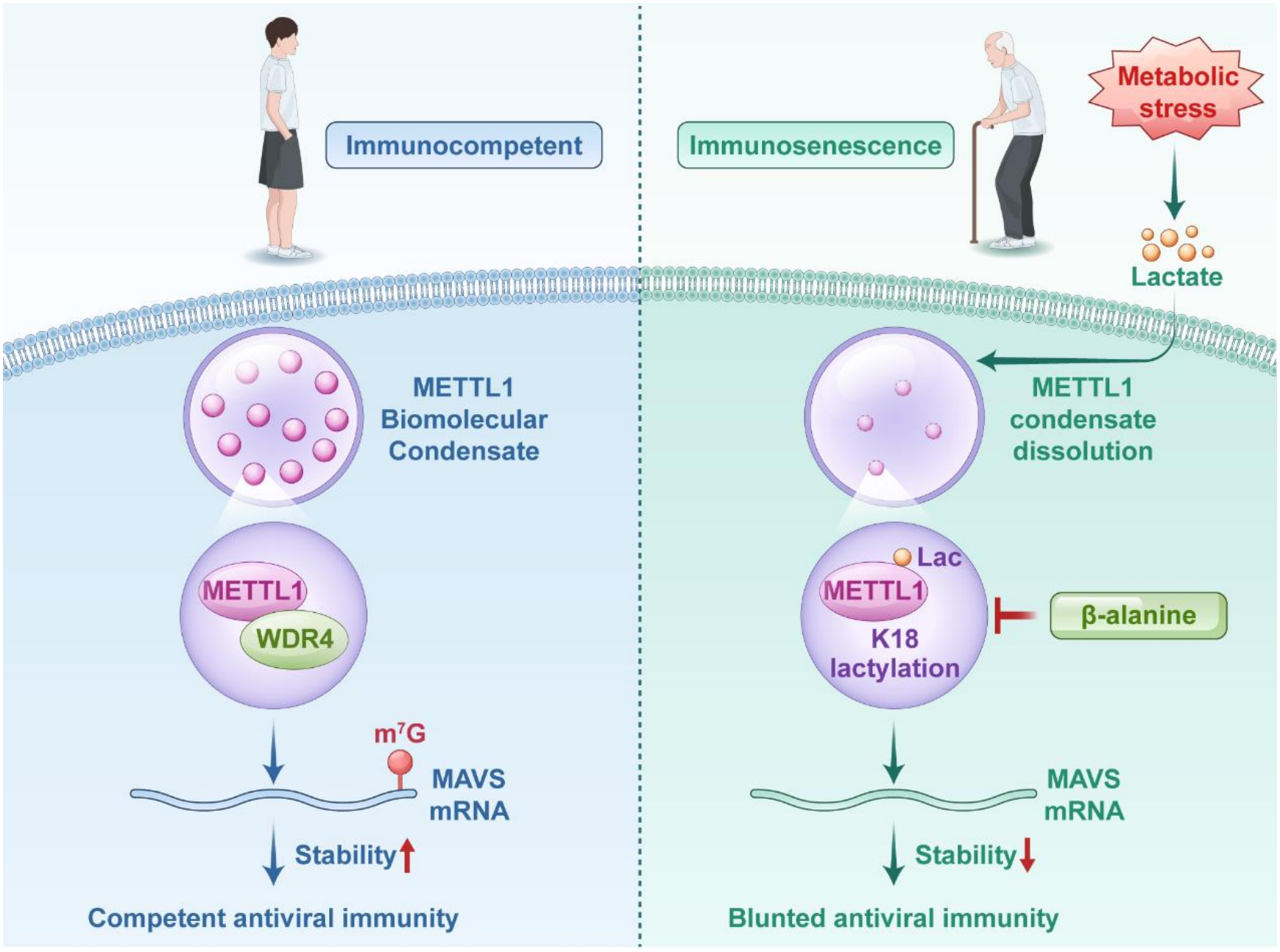
Working model of METTL1 lactylation in driving antiviral immunity decline in immunosenescence. In young individuals, METTL1 forms biomolecular condensates through phase separation, which efficiently deposits m⁷G modifications on MAVS mRNA to enhance its stability, thereby ensuring a robust antiviral response. In aged individuals, however, metabolic stress leads to increased lactate accumulation, which promotes METTL1 lactylation at lysine 18 (K18) within its IDR. This lactylation impairs METTL1 phase separation and weakens its interaction with WDR4, consequently compromising its enzymatic activity. As a result, m⁷G modification of MAVS mRNA is reduced, leading to decreased mRNA stability and impairing antiviral immunity. This decline in immunosenescence can be rescued by treatment with β-alanine, which suppresses METTL1 lactylation.

In addition to *Mavs*, our integrated RNA-seq and m⁷G-MeRIP-seq analysis identified several other antiviral genes with reduced m⁷G modification and decreased expression in METTL1-deficient macrophages, including *Smpd1*, *Psmd2*, *Psmd4*, *Ifitm2*, *Ifitm3*, *Ifi27*, and *Myd88*. These genes participate in various aspects of antiviral defense. For instance, IFITM2 and IFITM3 restrict viral entry through multiple mechanisms^50^, and it has been shown that senescent cells transfer IFITM3 via small extracellular vesicles to establish paracrine senescence^51^. MYD88, a key adaptor of TLR pathways, lies at the core of aging-related phenotypes; targeted antagonism of MYD88 reverses impaired fracture healing in middle-aged mice^52^. PSMD2 and PSMD4 are 19S proteasome regulatory subunits involved in virus–host interactions^53^, and PSMD4 expression declines with age, contributing to age-dependent liver injury^54^. SMPD1 modulates sphingomyelin-ceramide balance and exerts a negative regulatory role in innate immunity^55^. IFI27 exhibits dual functions as both an antiviral effector and an immune regulator^56^. While these observations suggest that METTL1-dependent m⁷G modification may coordinately regulate a network of antiviral genes, our rescue experiment showed that MAVS overexpression alone fully restored antiviral signaling in METTL1-deficient macrophages (Fig. 5E). Thus, MAVS acts as a dominant functional node, and the contribution of other m⁷G-targeted genes is likely secondary or context-dependent.

Currently, the commonly recognized “readers” of internal m⁷G in mRNA are the QKI family (QKI5/6/7) and the IGF2BP family (IGF2BP1/2/3). Among these, QKI was the first reported protein that specifically recognizes internal m⁷G modifications in mRNA. Zhao Z. et al. demonstrated that Quaking proteins (QKIs) transport internally m⁷G-modified mRNAs to stress granules under stress conditions, thereby regulating the metabolic fate of these mRNAs^57^. Furthermore, METTL1 knockout selectively attenuates QKI binding, confirming that QKI recognition requires METTL1-mediated modification. IGF2BPs were originally known as readers of m⁶A modification but were later identified to also bind internal m⁷G. The three members exhibit different preferences: IGF2BP1 prefers m⁶A, whereas IGF2BP3 tends to recognize m⁷G modifications in the 3’UTR of mRNA and promote mRNA degradation^58^. Given that MAVS mRNA contains m⁷G modifications in its 3’UTR (Fig 4H), it is plausible that IGF2BP3 (which binds 3’UTR m⁷G and promotes degradation) or QKI (which affects mRNA localization/stability) may be involved in regulating MAVS mRNA stability. We have added a discussion of these possibilities in the revised manuscript.

Our analysis of COVID-19 patient data revealed an age- and severity-associated decrease in METTL1 mRNA levels (Fig. 7L, M, O), aligning with emerging studies on transcriptional dysregulation during aging. While this study has focused on post-translational inactivation via lactylation, this parallel observation suggests a dual-layer regulatory model for METTL1 dysfunction in immunosenescence. In this model, chronic metabolic stress in aging may simultaneously: (1) downregulate METTL1 transcription through yet-to-be-defined mechanisms (involving senescence-associated transcription factors or epigenetic silencing); and (2) inactivate the remaining METTL1 protein via lactate-induced K18 lactylation, as mechanistically elucidated here. The combination of reduced protein abundance and impaired specific activity would create a potent synergistic effect, leading to a precipitous decline in functional m⁷G deposition and antiviral defense. Future studies are warranted to identify the transcriptional regulators of METTL1 during aging^59^. Although this cohort lacked matched metabolomics data, we observed that expression of LDHA, which encodes lactate dehydrogenase A and promotes lactate production, positively correlated with APACHE II scores, whereas LDHB, which facilitates lactate clearance, showed the opposite trend (Supplementary Figs 7G and 7H). These correlative observations suggest that lactate metabolic imbalance may contribute to disease severity in COVID-19, consistent with our mechanistic model linking lactate accumulation to METTL1 dysfunction. Thus, the present work establishes the critical post-translational arm of this model and provides a framework for understanding the complete mechanistic landscape of epitranscriptomic decline in aging immunity.

The therapeutic implications of our findings are underscored by the efficacy of β-alanine, a known lactate competitor, in blocking AARS1-mediated METTL1 lactylation. When combined with METTL1 reconstitution, this dual approach synergistically rejuvenated antiviral immunity in aged hosts and significantly improved survival following lethal viral challenge. Notably, β-alanine supplementation is already recognized for enhancing exercise performance by buffering intramuscular pH^60^. Our results extend its potential utility to immunometabolism, suggesting that β-alanine may serve as a beneficial supplement for promoting overall immune health. We acknowledge that β-alanine may exert additional effects beyond lactylation inhibition, including its role as a carnosine precursor and pH buffer in muscle tissue^61^. Nevertheless, several lines of evidence support that the beneficial effects observed in our study are primarily mediated through lactylation inhibition: (i) β-alanine effectively suppressed METTL1 lactylation in vitro and in cells (Fig 7A–7B); (ii) the combination of β-alanine with AAV-METTL1 showed superior efficacy compared with either treatment alone (Fig 7G–7K). These complementary approaches collectively indicate that the immune restoration is attributable to inhibition of METTL1 lactylation rather than nonspecific effects of β-alanine. Importantly, the β-alanine dose used in our study (100 mg/kg) falls within the range commonly used in preclinical studies and did not cause detectable neuromuscular impairment in aged mice (Supplementary Figs 7B–7F), further supporting its safety and specificity in our experimental context.

While the METTL1-MAVS correlation (Fig 7N) is statistically significant (R = 0.28, *p* = 0.0013), we acknowledge its moderate strength. This is expected in human tissue samples, where expression levels are regulated by numerous post-transcriptional and post-translational mechanisms. The key finding is the consistent co-decline of both genes with age. Our mechanistic studies in controlled models define the METTL1/MAVS/m^7^G axis as a novel and essential regulatory layer for antiviral immunity. Its erosion represents one contributing factor to the increased viral susceptibility observed in immunosenescence. Our work does not posit this axis as the sole explanation, but rather integrates it into the established multifactorial landscape of immune aging (alongside thymic involution and innate immune dysfunction). An additional contribution from tRNA-targeted pathways cannot be entirely ruled out, but the data overwhelmingly support the METTL1/MAVS/m⁷G axis as the essential driver. While lactylation is emerging as a regulator of biomolecular condensates^62^, our work reveals its functional versatility. In METTL1, K18 lactylation disrupts phase separation by sterically hindering WDR4 binding, thereby dissolving m^7^G modification hubs. Intriguingly, a parallel study shows that lactylation of YTHDC1, an m6A reader, promotes its phase separation to stabilize oncogenic mRNAs in cancer^63^. This dual regulatory capacity, dissolution versus enhancement, underscores lactylation’s role as a bidirectional rheostat for condensate dynamics. Critically, our structural insights, derived from MD simulations and lactylation charge-mimetic mutation, provide the evidence that lysine lactylation can directly disrupt specific protein-protein interactions within biomolecular condensates, likely through steric hindrance induced by the bulky lactate moiety at a critical interface.

RNA modifications, including m^6^A and m^5^C, are well-established players in RLR signaling^64^. For instance, METTL3 methylates viral RNA to limit RLR recognition^65^, while METTL14 and NSUN2 have been reported to modulate the stability of host immune transcripts like MAVS and IRF3^66–68^. These findings underscore the complexity of epitranscriptomic regulation in immunity. Our study now adds METTL1-dependent m^7^G deposition as a crucial, previously unrecognized layer in this regulatory network, which actively promotes innate antiviral defense by stabilizing *MAVS* mRNA.

Several key questions emerge from our work. Does AARS1-mediated lactylation regulate other RNA-modifying enzymes under metabolic stress? Can METTL1 lactylation serve as a biomarker to stratify infection risk in the elderly? Future studies should explore the crosstalk between lactylation and phase separation in other pathological contexts, such as neurodegeneration, and pursue the development of tissue-specific AARS1 inhibitors. We also acknowledge certain limitations of the present study. Proteins expressed in *E. coli* lack native lactylation; although the consistent difference between K18R and K18Q mutants *in vitro*, together with cellular validation, supports that charge alteration at K18 influences phase separation. Future studies using mammalian-expressed or *in vitro* lactylated proteins will be required to fully recapitulate the native modification. Additionally, the human leukocyte data are supportive but not definitive for macrophage-specific conclusions, and future studies using purified monocyte or macrophage populations are warranted. Finally, while our LDHA/LDHB analysis provides indirect evidence linking lactate metabolism to disease severity, prospective studies with paired metabolomics and transcriptomics are needed to directly confirm the connection between circulating lactate levels and METTL1/MAVS downregulation in aging COVID-19 patients.

In summary, we unveil lactylation as a context-dependent modulator of biomolecular condensates that shapes the epitranscriptomic landscape. By deciphering the mechanism of METTL1 inactivation, we illuminate a critical metabolic checkpoint in antiviral immunity and propose a combinatorial therapeutic strategy—METTL1 reconstitution plus lactylation inhibition—to counteract age-related immune decline. This work provides a framework for understanding epitranscriptomic dysregulation in immunosenescence and offers a promising avenue for mitigating infection susceptibility in aging populations.

## Materials and methods

### Mice

Young (2 months old) and aged mice (20 months old) were purchased from GemPharmatech Co. Ltd. (Jiangsu, China). The *Mettl1*-deficient mice (T016734) were generated by GemPharmatech Co. Ltd. (Jiangsu, China) using CRISPR/Cas9 technology. The brief process is as follows: sgRNA was transcribed *in vitro*. Cas9 and sgRNA were microinjected into the fertilized eggs of C57BL/6J mice. Fertilized eggs were transplanted to obtain positive F0 mice which were confirmed by PCR and sequencing. A stable F1 generation mouse model was obtained by mating positive F0 generation mice with C57BL/6J mice. The genotyping of the *Mettl1*-knockout mice in the C57BL/6J background were confirmed by sequencing of the PCR fragments amplified from genomic DNA isolated from tail tips using the following two sets of primers: F1: 5’-CGTAGTGACATCACCGGCCTGTAA-3’ and R1: 5’-GTGGATTTACAAGAAGTGAGTCACCCA-3’ (WT: 3014 bp, KO: 442bp); F2: 5’-GTTGCCTTCACTTGTGTTTACTTTGC-3’; R2 5’-ATGAGACACAACTATGCCAGTCAGGT-3’ (WT: 323 bp, KO: 0 bp).

The *Mettl1^fl/fl^* mice (T015935) in the C57BL/6J background were constructed by GemPharmatech Co. Ltd. (Nanjing, China) using the CRISPR-Cas9 gene editing system. The *Lyz2*-Cre BAC-TG mice (T055107) in the C57BL/6J background were also purchased from GemPharmatech Co. Ltd. (Nanjing, China). To generate myeloid-specific METTL1 knockout mice, *Mettl1^fl/fl^* mice were crossed with *Lyz2*-Cre BAC-TG mice to generate *Mettl1^fl/fl^ Lyz2*-Cre mice. The genotyping of *Mettl1^fl/fl^* mice was carried out with the following primers, F1: 5’-GCTGGTACAAGGACGATTCAGTAAG-3’, R1: 5’-TGGAAGACTGAGTACTCTCATCCACC-3’. The 373 bp band implies the *Mettl1* flox. The 267 bp band implies the wild type mice without Loxp site insertion. The primers for Lyz2-Cre transgenic mice genotyping were, Cre F: 5’-TGGGCTGCCAGAATTTCTCTC-3’ and Cre R: 5’-CTGACTTCATCAGAGGTGGCATC-3’. The 299 bp band implies the mice carries the Cre gene.

All mice were housed in the specific pathogen-free animal facility with 40–70% humidity and daily cycles of 12 h of light at 23°C and 12 h of dark at 21°C at Shandong University. All animal experiments were based on the general guideline principles provided by the Association for Assessment and Accreditation of Laboratory Animal Care, and performed with approval from Scientific Investigation Board of the Medical School of Shandong University.

### Viruses and viral infection *in vivo*

Sendai virus (SeV) was originally obtained from the China Center for Type Culture Collection (Wuhan University, China). Vesicular Stomatitis Virus with GFP insertion (VSV-GFP) was kindly provided by Dr. Hong Meng (Institute of Basic Medicine, Shandong Academy of Medical Sciences, China). Encephalomyocarditis virus (EMCV) was kindly provided by Dr. Yingli Shang (College of Animal Science & Veterinary Medicine, Shandong Agricultural University, China). Adeno-associated virus (AAV) 9 vectors encoding Mettl1 and corresponding empty vector (EV) were constructed by WZ Biosciences Inc.

For *in vivo* viral infection studies, age- and sex-matched *Mettl1^+/+^* and *Mettl1^+/−^* mice were infected with VSV-GFP by intraperitoneal injection (2×10^7^ PFU/mouse). Cytokine production of serum were measured by ELISA. The expression of VSV and ISGs in the lung, liver, or spleen were determined by qRT-PCR after infection. For the survival experiments, mice were monitored for survival after intraperitoneal injection of VSV (1×10^8^ PFU/mouse). Aged mice (20 months old) were infected with AAV9 by intravenously injection (5×10^11^ vg/mouse) for 21 days before infection with VSV-GFP.

### Cell culture

Human HEK293T, HeLa, THP-1, and mouse RAW264.7 cells were purchased from American Type Culture Collection. THP-1 cells were cultured in RPMI-1640 supplemented with 10% FBS, 100 U/ml penicillin, and 100 μg/ml streptomycin. The rest of the cells were cultured in DMEM supplemented with 10% FBS, 100 U/ml penicillin, and 100 μg/ml streptomycin. All cells were cultured at 37°C in a humidified incubator with 5% CO_2_. The peritoneal macrophages (PMs) were harvested from mice 4 days after thioglycollate injection and cultured in DMEM supplemented with 10% FBS, 100 U/ml penicillin, and 100 μg/ml streptomycin. Additionally, bone marrow cells were isolated from the tibia and femur and differentiated into bone marrow-derived macrophages (BMDMs) by culturing them in DMEM supplemented with 10% FBS and 30% L929-conditioned medium for 7 days at 37°C. For the generation of BMDCs, bone marrow cells were cultured DMEM medium containing 10% FBS, IL-4 (10 ng/ml; PeproTech), and Granulocyte macrophage colony-stimulating factor (GM-CSF, 20 ng/ml; PeproTech). At day 3, 5, and 7, half of the culture were collected and resuspended in fresh DC medium. At day 9, non-adherent and loosely adherent DC cells were collected for experiments. For the isolation of PBMCs, venous whole blood was collected from healthy voluntary donors, or orbital blood from mice, and placed into sodium-heparin-coated tubes. The blood was diluted 1:2 with 1× PBS and then subjected to density gradient centrifugation using Ficoll at room temperature (500 × g, 25 min). After centrifugation, peripheral blood mononuclear cells (PBMCs) were isolated from the buffy coat and washed twice with 1× PBS (4 °C, 800 × g, 10 min).

### Generation of METTL1 KO cell

CRISPR-Cas9 mediated ablation of the *Mettl1* gene was achieved using CRISPR-Cas9 ribonucleoprotein (RNP) complexes (provided by Haixing Bioscience) containing expression cassettes for hSpCas9 and chimeric guide RNAs. Two sets of sgRNA were designed. The first set targeted exon 2∼exon 6 of the *Mettl1* gene, with two guide RNA sequence of AGACTGACTGCCTAAGGCACTGG and CCTGGGTCAGACTGTAAGCAGGG were selected through the http://crispr.mit.edu web site. The second set targeted exon 2 of the *Mettl1* gene, with one guide RNA sequence of TCTCATCCTTTGGATCATCATGG was selected using the same online tool. RNP complexes was electrotransfected into cells using Neon transfection system according to the manufacturer’s instructions (ThermoFisher Scientific). Two days post-transfection, single colonies were transferred into 96-well plates. To determine the presence of insertions or deletions (indels) in *Mettl1* targeted clones, genomic DNA was isolated using a Quick-DNA Miniprep kit (Zymo Research) and PCR amplification was achieved using 2×Taq Master Mix (Dye Plus; Vazyme, P112) of primers flanking exon; Forward: 5’-AAAGTCTGGGTGGACTTGCC-3’, Reverse: 5’-CAGGCTAACACCACCTCCTC-3’ or Forward: 5’-TTCCATCCTCGCCACACAAA-3’, Reverse: 5’-CAGCACAAGGCAGTGGAATG-3’.

### RNA purification and qRT-PCR

Total RNA was obtained with an RNA extraction kit (Fastagen Biotech Co., RNAfast200). Reverse transcription of the total RNA was performed with PrimeScript RT-PCR kit (Takara RR014B) following the manufacturer’s instructions. Real-time PCR was set up with the SYBR Green PCR Master Mix (Roche) on ABI 7300 Detection System (Applied Biosystems). Data were normalized by the level of β–actin expression in each sample. To calculate relative expression changes, 2^−△△Ct^ method was used. The sequences of the primers for qPCR analysis were listed in the supplementary primer table.

### RNA stability assays

Cells were plated in 12-well plates, transfected as indicated, and infected with SeV for 6 h. Transcription was then blocked with actinomycin D (5 µg/ml, Selleck), and cells were harvested at various time points after treatment. Total RNA was extracted, target mRNA levels were quantified by qPCR, and relative expression was normalized to the 0-h time point. Decay curves were then plotted to calculate transcript half-life.

### Analysis of Protein Stability by the Cycloheximide Chase Assay

Cells were seeded in 6-well plates and cultured overnight at 37 °C. The next day, cells were infected with SeV for 6 h and then treated with cycloheximide (CHX, Selleck) at 50 µg/ml to block protein synthesis. At various time points after treatment, cells were harvested, and whole-cell lysates were subjected to immunoblotting with specific antibodies.

### Enzyme-linked immunosorbent assay

To measure the concentrations of IFN-β in culture supernatants and sera, ELISA Kits (Biolegend, 439407) were utilized according to the manufacturer’s instructions. BioLegend’s LEGEND MAX™ Mouse IFN-β ELISA Kit is a Sandwich Enzyme-Linked Immunosorbent Assay (ELISA) with a 96-well strip plate that is pre-coated with a polyclonal goat anti-mouse IFN-β capture antibody. The detection antibody is a biotinylated monoclonal Armenian hamster anti-mouse IFN-β antibody. A standard curve was generated to calculate the actual amount of mouse IFN-β in serum or culture cell supernatants.

### Co-immunoprecipitation assay

For Co-immunoprecipitation (Co-IP) assay, cells were collected 24 h after transfection and lysed in lysis buffer [1.0% (v/v) NP-40, 50 mM Tris-HCl, pH 7.4, 50 mM EDTA, 0.15 M NaCl] supplemented with a protease inhibitor cocktail (Sigma), and a phosphatase inhibitor cocktail (Sigma). After centrifugation for 10 min at 14,000 g, supernatants were collected and incubated with the indicated antibodies followed by the addition of protein A/G beads (Santa Cruz), with Anti-Flag magnetic beads (Bimake). After incubation overnight at 4°, beads were washed 4 times with lysis buffer. Immunoprecipitates were eluted by boiling with 2×SDS loading buffer containing 100 mM Tris-HCl pH 6.8, 4% (w/v) SDS, 20% (v/v) glycerol, 0.2% (w/v) bromophenol blue, and 1% (v/v) 2-mercaptoethanol.

### Immunoblot analysis

For immunoblot analysis, cells or tissues were lysed with M-PER Protein Extraction Reagent (Pierce) supplemented with a protease inhibitor and a phosphatase cocktails (Sigma). Protein concentrations in the extracts were examined with a bicinchoninic acid assay (Pierce 23225) to make equal amount for different samples. Total cell lysates or immunoprecipitates prepared as described above were electrophoretically separated by SDS-PAGE, transferred onto a polyvinylidene difluoride membrane (Millipore), blocked with 3% (w/v) bovine serum albumin (BSA), probed with indicated primary antibodies and corresponding secondary antibodies, and visualized by ECL western blotting detection reagent (Pierce). Images were taken with SageCapture and processed with Adobe photoshop and Adobe Illustrator.

### Native polyacrylamide gel electrophoresis

Gels were pre-run with running buffer (25 mM Tris-HCl, pH 8.4, 192 mM glycine, in the presence or absence of 0.2% deoxycholate in the cathode and anode buffers, respectively) at 45 mA for 30 min. The lysate was centrifuged at 12,000 rpm for 10 min to remove the insoluble fraction. The sample was mixed with 2× loading buffer (125 mM Tris-Cl, pH 6.8, 30% glycerol, and 0.002% bromophenol blue) and was applied to the gel. The samples were electrophoresed at 25 mA for 50 min in a cold room for further analysis. For the native page analysis of purified proteins, the purified protein was directly mixed with native page loading buffer and subjected to analysis as above.

### Confocal microscopy and Multi-SIM super-resolution microscopy

HeLa or WT and Mettl1 KO RAW264.7 cells were grown on 12-well slides. Cells were then fixed in 4% paraformaldehyde, permeabilized with 0.2% Triton X-100, and blocked with phosphate-buffered saline (PBS) containing 5% horse serum and 1% BSA. The fixation, permeabilization, and blocking buffer were all purchased from Beyotime Biotechnology. The cells were then reacted with indicated primary antibodies at 4 °C overnight, rinsed, and reacted with corresponding secondary antibodies (Invitrogen). Nuclei were counterstained with DAPI (Abcam).

SIM images of HeLa, RAW264.7 cells, and primary macrophages cells were acquired on the Multi-SIM imaging system (Beijing Nanolnsights-tech Co., Ltd) with a 100×/1.49 NA oil objective (Nikon CFI SR HP Apo), semiconductor lasers (405 nm) /solid-state lasers (488nm, 561nm, 640nm) and a sCMOS (Complementary Metal-Oxide-Semiconductor) camera (Photometrics Kinetix). SIM image stacks were reconstructed using SI-Recon 2.23.3 (NanoInsights) with the following settings: pixel size 30.6 nm; channel-specific optical transfer functions; Wiener filter constant 0.01 for 2D mode and 0.005 for 3D mode; discard Negative Intensities background. Then the reconstructed SIM image was denoised with total variation (TV) constraint.

### Lung or Muscle histology

Lungs from control or virus-infected mice or tibialis anterior and gastrocnemius muscles from young and aged mice subjected to control or β-alanine injection were dissected, fixed in 10% phosphate-buffered formalin, embedded into paraffin, sectioned, stained with hematoxylin and eosin solution, and examined by light microscopy for histological changes.

### Plasmid constructs and small interfering RNA

*METTL1* cDNA (Gene ID: 4234) of *Homo* was amplified from pLV3-CMV-METTL1-3×FLAG-CopGFP-Puro (Research Cloud Biology) by standard PCR and cloned into pcDNA3.1-3×FLAG, pET28a-mCherry and pET28a-GFP plasmids. pLV3-CMV-WDR4-3×FLAG-CopGFP-Puro was purchased from Research Cloud Biology. pcDNA3.1-3×MYC-AARS1, pcDNA3.1-3×MYC-KAT2A, pcDNA3.1-3×MYC-KAT5, pcDNA3.1-3×MYC-KAT5, and pcDNA3.1-3×MYC-KAT8 were purchased from Research Cloud Biology. All constructs were confirmed by DNA sequencing. For transient transfection of plasmids into HeLa and HEK293T cells, Lipofectamine 3000 reagent (L3000015) was used.

The small interfering sequences were as follows: human *METTL1-1*: 5’-GATGACCCAAAGGATAAGAAA-3’, human *METTL1-2*: 5’-GGATGTGCACTCATTTCGA-3’, mouse *Mettl1-1*: 5’-GCCUCUUGAAGAGCUAAGUTT-3’, mouse *Mettl1-2*: 5’-GACCCACACUUUAAGCGAATT-3’, Scrambled control sequences: 5’-UUCUCCGAACGUGUCACGUTT-3’. All these siRNAs were obtained from GenePharma. For transient transfection of siRNA duplexes into HEK293T, HeLa, and RAW264.7 cells. Lipofectamine RNAiMAX (Invitrogen) reagent was used according to the manufacturer’s manual.

### Reagents and antibodies

Endogenous glycolysis and gluconeogenesis metabolites were purchased from MCE. Poly(I:C) LMW(tlrl-picw) and Poly(I:C) HMW (tlrl-pic) were purchased from InvivoGen. Sodium L-lactate (HPA020914) was from Sigma Aldrich. Cycloheximide (S7418) and Actinomycin D (S8964) were from Selleck. β-alanine (A606168) was from Sangon Biotech. Rabbit anti-GFP (2956), rabbit anti-Flag (14793), rabbit anti-IRF3 (4302), rabbit anti-pIRF3 (4947), rabbit anti-TBK1 (3504), normal rabbit IgG (2729), rabbit anti-pTBK1 (5483), Rig-I (D14G6), MDA-5 (D74E4), Rabbit Monoclonal N6-Methyladenosine (m^6^A) antibody (D9D9W), Rabbit Monoclonal 5-Methylcytosine (5-mC) antibody (D3S2Z), Rabbit Monoclonal N1-Methyladenosine (m^1^A) antibody (E8S7H) were from Cell Signaling Technology. Mouse anti-human MAVS (SC-365333), mouse anti-mouse MAVS (SC-166853), mouse anti-WDR4 (SC-100894), and normal mouse IgG (SC-2025) Abs were from Santa Cruz Biotechnology. Mouse AlaRS Monoclonal antibody (67909-1-Ig), mouse anti-actin (66009), and rabbit-anti-METTL1 (14994-1-AP) Abs were from Proteintech. Rabbit-anti-WDR4 (GTX117701) Abs was from GeneTEX. Rabbit anti-m^7^G (RN017M) and rabbit-anti-Sendai (PD029C1) Abs were from MBL. Mouse anti-Flag M2 (A2220) Ab and Rabbit anti-METTL1 (HPA020914) Ab were from Sigma Aldrich; Mouse anti-Myc (TA150121) Ab was from Origene. Goat-anti-mouse Alexa Fluor-568 (A-11004) and goat-anti-rabbit Alexa Fluor-488 (A-11034) Abs for immunofluorescence were from Invitrogen. Rabbit anti-L-Lactyl Lysine (PTM-140IRM) Ab was from PTM BIO, and the Western Blotting signal with this antibody was labeled as pan-Klac. METTL1 18-Klac antibody was generated by PTM BIO.

### Protein expression and purification

METTL1 or METTL1 truncations were cloned into pET28a-GFP. WDR4 was cloned into pET28a-mCherry. AARS1 were cloned into pET28a. Next, these plasmids were transformed into *E.coli* BL21 (DE3) cells (TransGen Biotech). After induction with 0.5 mM isopropyl-β-D-thiogalactoside at 18°C for 16h, bacteria pellets were resuspended in lysis buffer (50 mM Tris-HCl pH 7.5, 500 mM NaCl, 1 mM dithiothreitol [DTT] and 5% Glycerol, 10mM imidazole) and lysed by high-pressure dispersion machine (JNBIO). The supernatant after lysis and centrifuge was loaded into a Ni-NTA column (Qiagen). After initial binding, a high salt buffer (50 mM Tris-HCl, pH 7.5, 2 M NaCl, and 20 mM imidazole) was used to decrease the amount of bound RNA. Wash buffer (50 mM Tris-HCl, pH 7.5, 0.5 M NaCl, and 20 mM imidazole) supplemented with Rnase A (Thermo Fishers) was used to further eliminate RNA bound to proteins. Elution buffer (50 mM Tris-HCl pH 7.5, 500 mM NaCl, 1 mM DTT, 5% Glycerol, and 500 mM imidazole) was used to elute the bound proteins. The OD260/280 of purified proteins were measured, and the value is about or less than 0.6 to guarantee no nucleic acid contamination.

### *In vitro* phase separation assay

*In vitro* phase separation assay was performed at room temperature. Phase separation of METTL1 protein or METTL1 mutant protein with indicated protein concentration was induced by the addition of 7% (w/v) PEG8000 or 7% (w/v) Ficoll. The final concentration of 1,6 HEX is 5% (v/v). The final salt concentration was 150 mM NaCl unless specifically indicated. The protein solution was loaded onto a µ-Slide 18 Well (ibidi) and imaged using an Andor Dragonfly 200 confocal microscopy (Leica). The images were taken with 63x oil objective and captured in 5 min following phase separation induction.

### *In vitro* lactylation assay

Lactylation assays were carried out in 50 mM HEPES (pH 7.5), 25 mM KCl, 2 mM MgCl_2_, 2 mM lactate or lactate sodium, 2 mM ATP, 500 nM AARS1 and 0.3 µg/µl substrate in a 30 µl reaction mix. The reaction was incubated at 37 °C for 2 h, followed by heating for 5 min at 95 °C to stop the reaction.

### *In vivo* lactylation assay

Cells treated with lactate sodium (100 mM) for 24 h were lysed in lysis buffer [1.0% (v/v) NP-40, 50 mM Tris-HCl, pH 7.4, 50 mM EDTA, 0.15 M NaCl] supplemented with a protease inhibitor cocktail (Sigma), a phosphatase inhibitor cocktail (Sigma), nicotinamide (sirtuins inhibitor), and Trichostatin A (HDAC inhibitor). The supernatant of cell lysates were immunoprecipitated with Flag antibody or METTL1 antibody followed by immunoblotting with pan-lactyl lysine antibody.

### *In vivo* lactate treatment

Cells were treated with 10 mM sodium lactate (unless noted otherwise), and an equimolar concentration of sodium chloride was used as a control.

### Generation of custom anti-METTL1 K18-lactyl antibody

A rabbit polyclonal antibody against METTL1 lactylated at lysine 18 (K18) was generated by immunizing rabbits with two synthetic lactyl-modified peptides spanning human METTL1 K18 (conjugated to KLH). An unmodified control peptide (bare lysine at position 18) was synthesized for counter-screening. The antibody was affinity-purified using a two-step process: Protein A enrichment followed by positive selection on a lactyl-modified peptide column and negative depletion on an unmodified peptide column. Specificity was validated by ELISA and dot blot, showing >10-fold higher reactivity to the lactyl-modified peptide versus the unmodified control, with detection sensitivity down to 16 ng. Western Blotting signal with this antibody was labeled as K18-lac.

### Genetic code expansion and Klac incorporation

Klac-specific tRNA synthetase (KlacRS) selection and engineering were reported previously^43^. To genetically encode Klac into target proteins, 3 × 10^5^ HEK293T cells were seeded into 6-well plates and cultured for 24 h. Plasmids pCMV-METTL1 K18TAG were co-transfected with the pNEU-MmKlacRS1 plasmid. Then, the culture media were replaced with fresh complete medium with 10 mM Klac at 6 h post-transfection and cells were cultured for another 24 h before harvesting.

### Sequence Conserved Analysis

To identify evolutionarily conserved homologs, we performed BLASTP alignments using the human Q9UBP6 protein sequence as a query against the proteomes of Mus musculus (mouse), Rattus norvegicus (Norway rat), Oryctolagus cuniculus (rabbit), Macaca fascicularis (crab-eating macaque), and Pan troglodytes (chimpanzee). The top-hit protein from each species (selected based on the highest BLASTP score) was chosen for further analysis. Multiple sequence alignment was conducted using ClustalW (https://www.genome.jp/tools-bin/clustalw), and the resulting alignment was visualized. We extracted the 20-amino acid sequence flanking the K18 post-translational modification site (10 amino acid upstream and downstream) in Q9UBP6 and its orthologs for comparative analysis.

### Living imaging

Live imaging analysis of *in vitro* protein condensates was captured by the Andor Dragonfly 200 confocal microscopy. Imaging was performed using 63x oil objective. The phase separation mixture was loaded onto a µ-Slide 18 Well (ibidi), and subjected to analysis for continuous 20 minutes with 2 s interval time with 488 nm laser. The captured images were processed by Imaris. For light-induced puncta of different “opto” (mCherry-Cry2-NLS) constructs in HeLa cells, 405 nm laser was used. Live imaging analysis was further captured by the LSM900 microscopy.

### Measurement of intracellular L-lactate in cell samples

Lactate concentration in the tissues was measured using a commercial L-Lactate Assay Kit (ab65331, Abcam) according to the manufacturer’s protocol. Prior to the assay, all samples were deproteinized using a commercial Deproteinizing Sample Preparation Kit-TCA (KGB1101-50, KeyGEN BioTECH) to remove endogenous lactate dehydrogenase (an enzyme that degrades lactate).After protein precipitation and centrifugation, the supernatant was adjusted to pH 6.5-8 with 2 M NaOH.

### Fluorescence recovery after photobleaching (FRAP) assay

FRAP assay was performed using Zeiss LSM900 confocal laser scanning microscopes. Imaging was captured using a 63x oil objective. GFP-METTL1 protein *in vitro* phase-separated droplets were bleached by 488 nm laser without a time gap. The laser bleaching intensity was set to 100%, iterations for area bleach was 5, and spot bleach duration was 0.5 ms. The recovered fluorescence intensities were calculated and normalized to the intensities of the droplets without bleaching.

### RNA dot blot

RNA from indicated cells was enriched by RNAfast200 (20011) from Fastagen Biotech. Total RNA was decapped by mRNA Decapping Enzyme (M0608S) from NEB at a final concentration of 5 units/μl at 37°C for 30 min. Decapped RNA sample (100 ng) were denatured by heating at 72°C for 5 min followed by immediate chilling on ice to prevent secondary structure remodeling. Then, RNA was loaded on the Amersham 140 Hybond^TM^-N+ membrane (GE Healthcare, Chicago, Illinois, USA, #RPN303B) and crosslinked to the membrane twice by UV in autocrosslink mode (1200 microjoules [x100]; 25–50 sec) using UVP Crosslinker (Analytik Jena). One membrane was blocked with 5% nonfat powered milk (Sangon Biotech) in TBST and detected with indicated antibodies (1:1000 dilution for dot blot). The other membrane was stained with methylene blue as a loading control.

### RNA sequencing and analysis

mRNA sequencing service was provided by CloudSeq Inc. (Shanghai, China). Briefly, total RNAwas extracted with Trizol (Invitrogen, Carlsbad, CA, USA), and subjected to mRNA isolation using GenSeq® mRNA Purification Kit (GenSeq, Inc., Shanghai, China). Then, the purified mRNA was used for library construction with GenSeq® Directional RNA Library Prep Kit (GenSeq, Inc., Shanghai, China) by following manufacturer’s recommendations. The mRNA was fragmented into ∼300 nt in length. The first-strand cDNA was synthesized from the RNA fragments by reverse transcriptase and random hexamer primers, and the second-strand cDNA was synthesized in 2nd Strand Synthesis Buffer with dUTP Mix. Then, the double stranded cDNA fragments were subjected to end-repair and dA-tailing, followed by adapter ligation. The adapter-ligated DNA samples were PCR amplified and purified to obtain sequencing libraries. Finally, the libraries were sequenced with sequencer on the paired-end 150 bp mode.

RNA-seq data from COVID-19 patients were obtained from the Gene Expression Omnibus (GEO) database. Following processing in R, Transcripts per Million (TPM) values underwent log2(TPM + 1) transformation for expression comparisons. Boxplots visualizing gene expression were generated using the ggplot2 package, with statistical significance assessed by Single-side Wilcoxon test. Correlation analyses were subsequently performed using the ggpubr package.

### mRNA-m^7^G MeRIP-qPCR or mRNA-m^7^G MeRIP-seq

The m^7^G MeRIP-Seq service was provided by CloudSeq Inc. (Shanghai, China). Total RNA was subjected to immunoprecipitation with the GenSeq® m^7^G MeRIP Kit (GenSeq Inc.) by following the manufacturer’s instructions. Briefly, RNA was decapping with Decapping Enzyme, and then randomly fragmented to ∼200 nt by RNA Fragmentation Reagents. Protein A/G beads were coupled to the m^7^G antibody by rotating at room temperature for 1 h. The RNA fragments were incubated with the bead-linked antibodies and rotated at 4°C for 4 h. The RNA/antibody complexes are then digested with Proteinase K and the eluted RNA is purified by phenol:chloroform extraction. RNA libraries for IP and input samples were then constructed with GenSeq® Low Input RNA Library Prep Kit (GenSeq, Inc.) by following the manufacturer’s instructions. Libraries were qualified using Agilent 2100 bioanalyzer (Agilent) and then sequenced in sequencer.

For the bioinformatics pipeline, Raw reads (Raw Data) are generated after sequencing on a sequencer, image analysis, base identification and QC. Q30 was first used for quality control. Then, Cutadapt software (v1.9.3) was used to remove adapt information and remove low quality reads to obtain high quality clean reads. The clean reads were matched to the reference genome using Hisat2 software (v2.0.4). Methylated genes in each sample were then identified using MACS software (v1.4.2). All reads aligning to tRNA, rRNA, snoRNA, snRNA, and other annotated non-coding RNAs were exclude, and Peak callings were exclusively on mRNA regions. Differentially methylated gene identification was performed using diffReps software (v1.55.6). The peaks located on mRNA were screened using our own programs and annotated accordingly. GO and KEGG analyses were performed by clusterProfiler (v4.12.6) for differentially methylated mRNA. Using the heatmap2 function in R, cluster analysis was performed on differentially modified RNA; the characteristic motifs of mRNA modifications were characterized using Dreme (v5.3.0); the number of modified regions (peaks) in mRNAs from each sample was counted with Venn (v1.12) to generate a Venn diagram; and based on the genomic location information matched by the peaks, functional region distribution (classification) and density distribution (Metagene) plots were generated.

### Ribo-seq

Ribosome profilng service was provided by CloudSeq Inc. (Shanghai, China) by following the manual for the GenSeq® Ribo Profile Kit (GenSeq, Inc.). Briefly, the cycloheximide-treated cells were lysed with lysis buffer and digested with nuclease. Digested samples were purified with size exclusion chromatography to obtain ribosome footprints. Ribosome protected fragments were size-selected with polyacrylamide gelelectrophoresis (PAGE), and subjected to rRNA removal. Then, purified RNA fragments were end-repaired, ligated with 3’ adapters and reverse-transcribed to cDNA. The cDNA was PAGE gel purified, circularized, and amplified by PCR. The resulting libraries were purifed and sequenced in a NovaSeq platform (Illumina).

### m^7^G AlkAniline-seq

m^7^G AlkAniline-Seq was performed by CloudSeq Biotech Inc. (Shanghai, China) according to the published procedure with slight modifications. Briefly, mRNA fraction was subjected to alkaline hydrolysis for fragmentation. RNA fragments were dephosphorylated with antarctic phosphatase (New England Biolabs, Inc., Massachusetts, USA), and then incubated in 1M aniline for cleavage. RNA libraries were constructed with GenSeq® Low Input RNA Library Prep Kit (GenSeq, Inc.) by following the manufacturer’s instructions. Libraries were controlled for quality and quantified using the BioAnalyzer 2100 system (Agilent Technologies, USA). High throughput sequencing was performed on instrument.

Raw data were generated after sequencing, image analysis, base calling and quality filtering on sequencer. Firstly, Q30 was used to perform quality control. After adaptor-trimming and low quality reads removing by cutadapt (v1.9.1) software, high quality clean reads were generated. Then these clean reads were aligned to reference genome using bowtie2 software (v2.2.4) with end-to-end mode. Raw counts and coverage counts were calculated by bedtools (v2.24) software and in-house scripts, then ratio (define as:count/coverage) and fc (defined as:treat-methyl-ratio/Input-methyl-ratio) were also calculated. Differentially m^7^G sites were calculated based on fc. The sites were annotated with gene information by bedtools software. GO and KEGG Pathway analysis were performed based on the differentially sites-associated genes.

### LC-MS/MS for m^7^G quantification

#### 1. Chemicals and reagents

HPLC-grade Methanol (MeOH) was purchased from Merck (Darmstadt, Germany). Chlorform was bought from Sinopharm Chemical Reagent (Shanghai, China). Milli-Q water (Millipore, Bradford, USA) was used in all experiments. NH_4_HCO_3_ were bought from Rhawn (Shanghai, China). All of the standards were purchased from Aladdin (Shanghai, China) and Berry & associates Inc. (Michigan, USA). The stock solutions of standards were prepared at the concentration of 4 mM in Milli-Q water. All stock solutions were stored at −20°C. The stock solutions were diluted with Milli-Q water to working solutions before analysis. S1 nuclease and Alkaline Phosphatase (CIAP) were from Takara Biotechnology (Dalian, China). Phosphodiesterase I was purchased from Sigma-Aldrich (St. Louis, MO, USA).

#### 2. Sample preparation and extraction

To accurately evaluate the internal m^7^G levels in mRNAs, the polyA+ RNAs were enriched from total RNA through two-round purification using oligo(dT) beads and the Cap was removed from polyA+ mRNAs with mRNA decapping enzyme (M0608S, NEB). Adding buffer, S1 nuclease, Alkaline Phosphatase and Phosphodiesterase I into 1 μg RNA, then the mixture was incubated at 37℃. After the RNA was digested into nucleosides completely, the mixture was extracted with chloroform. The resulting aqueous layer was collected for analysis with LC-ESI-MS/MS.

#### 3. UPLC Conditions

The sample extracts were analyzed using an UPLC-ESI-MS/MS system (UPLC, ExionLC™ AD, https://sciex.com.cn/; MS, Applied Biosystems 6500 Triple Quadrupole, https://sciex.com.cn/). The analytical conditions were as follows, LC: column, Waters ACQUITY UPLC HSS T3 C18 (1.8 µm, 2.1 mm*100 mm); solvent system, water (2mM NH_4_HCO_3_): methanol (2mM NH_4_HCO_3_); gradient program, 95:5V/V at 0 min, 95:5V/V at 1 min, 5:95 V/V at 9 min, 5:95 V/V at 11 min, 95:5 V/V at 11.1 min, 95:5 V/V at 14 min; flow rate, 0.30 mL/min; temperature, 40°C; injection volume: 10 μl. The effluent was alternatively connected to an ESI-triple quadrupole-linear ion trap (QTRAP)-MS.

#### 4. ESI-MS/MS Conditions

Linear ion trap (LIT) and triple quadrupole (QQQ) scans were acquired on a triple quadrupole-linear ion trap mass spectrometer (QTRAP), QTRAP® 6500+ LC-MS/MS System, equipped with an ESI Turbo Ion-Spray interface, operating in positive ion mode and controlled by Analyst 1.6.3 software (Sciex). The ESI source operation parameters were as follows: ion source, ESI+; source temperature 550 ℃; ion spray voltage (IS) 5500 V; curtain gas (CUR) was set at 35 psi, respectively. RNA modifications were analyzed using scheduled multiple reaction monitoring (MRM). Data acquisitions were performed using Analyst 1.6.3 software (Sciex). Multiquant 3.0.3 software (Sciex) was used to quantify all metabolites. Mass spectrometer parameters including the declustering potentials (DP) and collision energies (CE) for individual MRM transitions were done with further DP and CE optimization. A specific set of MRM transitions were monitored for each period according to the metabolites eluted within this period. The amounts of nucleosides were calibrated by standards curves obtained from pure m^7^G and G nucleoside standards. The RNA m^7^G level is calculated as the ratio of m^7^G to G. The analysis service was provided by Cloud-Seq Biotech (Shanghai, China).

### FCM

PM cells as previously described were infected with VSV-GFP virus, and the intensity of GFP protein expression was detected using a flow cytometer (Beckman Coulter Navios) after 12 hours, and analyzed with FlowJo software.

### Luciferase reporter assay

Part of 3’UTR (selected region chr2: 131089440-131089860) of MAVS was cloned into pGL3-control vectors and part of 5’UTR (selected region chr2: 131080656-131080830, 131083800-131083969, and 131085039-131085083) of MAVS was cloned into pGL3-basic vectors. These 2 vectors were comprised of firefly luciferase (F-luc).For mutant reporter plasmids, the predicted guanine (G) in m^7^G motif were replaced by adenosine (A), respectively. HEK293T cells were seeded into 12-well plate followed by co-transfection of 1 μg of wild-type or mutated MAVS reporter plasmids with 0.5 μg of Flag-METTL1 or METTL1 mutants and 20 ng pRL-TK plasmids (renilla luciferase reporter vector) using Lipofectamine 3000 transfection reagent. After 24–36 h, cells were harvested to access the luciferase activity using Dual-Glo Luciferase system (Promega, USA) with the normalization to pRL-TK. Each group was conducted in triplicate.

### Methodology of Molecular dynamic simulation

Molecular dynamics (MD) simulations are based on AlphaFold structure of METTL1 and WDR4. The two systems were all-atom explicit solvent models of wild-type METTL1 and mutant METTL1 (lysine residues K18 change into lysine with lactylation), respectively. The software version was GROMACS-2022. The parameters of the two systems were chosen in the same way, with a temperature of 310 K, a time of 100 ns, the force field used as AMBER14SB, the water model as TIP3P, and the C and N termini as COO- and NH3+, respectively. The minimum distance between the protein and the box of the system was 1 nm. The box of the system was cuboid, and the box size was 11.262 * 11.683 * 15.427 nm^3^. The total atom number is 200019 for each system. Periodic boundary conditions were used for all simulations. Before performing the MD simulation, energy minimization was performed first, and the spatial conflicts of the system were eliminated using the steepest descent method with 50000 steps. Next, the simulations were performed under the NVT ensemble and the NPT (1 bar) ensemble, with 100 ps for each ensemble to balance the system. In the pressure parameter setting, the Parrinello-Rahman method was used to keep the pressure at 1 bar. For the temperature parameter, the protein and non-protein groups were coupled to an external thermal bath by velocity scaling coupling method, and the temperature was maintained at 310 K. The list of neighbors was updated every 10 steps using the Verlet buffer with a cutoff distance of 1.0 nm. All bond lengths were constrained using the LINCS method (proteins) and the SETTLE algorithm (water molecules), allowing an integration time of 2 fs. A cutoff value of 1.0 nm was used for Van der Waals interactions, and the electrostatic interactions were calculated using the particle grid (PME) method with a practical spatial cutoff value of 1.0 nm.

### MD analysis mode

Parameters such as root mean square deviation (RMSD), residue-based root mean square fluctuation (RMSF), and radius of gyration (Rg) were used to characterize the structural and conformational properties of wild-type METTL1 and the mutant METTL1 (lysine residues K18 change into lysine with lactylation). A two-dimensional (2D) free energy landscape is constructed using two selected reaction coordinates, which is the radius gyration (Rg) and RMSD.

### Lactylome analysis

#### 1. Protein Extraction

The sample was grinded with liquid nitrogen into cell powder and then transferred to a 5-mL centrifuge tube. The cell sample was added with four volumes of lysis buffer (5% SDS, 1% protease inhibitor cocktail, 3 μM TSA and 50 mM NAM), followed by sonication three minutes on ice using a high intensity ultrasonic processor (Scientz). The remaining debris was removed by centrifugation at 12,000 g at 4 °C for 10 min. Finally, the supernatant was collected and the protein concentration was determined with BCA kit according to the manufacturer’s instructions.

#### 2. Trypsin Digestion

The protein sample was added with 1 volume of pre-cooled acetone, vortexed to mix, and added with 4 volumes of pre-cooled acetone, precipitated at −20℃ for 2 h. The precipitate was washed 2∼3 times with the pre-cooled acetone.The protein sample was then redissolved in 200 mM TEAB and ultrasonically dispersed. Trypsin was added at 1:50 trypsin-to-protein mass ratio for the first digestion overnight. The sample was reduced with 5 mM dithiothreitol for 30 min at 56 °C and alkylated with 11 mM iodoacetamide for 15 min at room temperature in darkness. Finally, the peptides were desalted by Strata X SPE column.

#### 3. Affinity Enrichment

To enrich modified peptides, tryptic peptides dissolved in NETN buffer (100 mM NaCl, 1 mM EDTA, 50 mM Tris-HCl, 0.5% NP-40, pH 8.0) were incubated with pre-washed antibody beads (Lot number PTM-1401, Anti-L-Lactyl Lysine Antibody Conjugated Agarose Beads, PTM Bio) at 4°C overnight with gentle shaking. Then the beads were washed for four times with NETN buffer and twice with H2O. The bound peptides were eluted from the beads with 0.1% trifluoroacetic acid. Finally, the eluted fractions were combined and vacuum-dried. For LC-MS/MS analysis, the resulting peptides were desalted with C18 ZipTips (Millipore) according to the manufacturer’s instructions.

#### 4. LC-MS/MS Analysis

##### 4.1 Mass Spectrometer

Tryptic peptides dissolved in solvent A (0.1% FA) were directly loaded onto an Evotip following the protocol by the manufacturer. Peptides were separated with the preset Whisper40SPD (Samples per Day) method on the EvoSep One liquid chromatography system system (EvoSep), with the mobile phase consisted of solvent A and solvent B (0.1% FA in ACN). The peptides were subjected to capillary source followed by the timsTOF Pro 2 mass spectrometry. The electrospray voltage applied was 1.5 kV. Precursors and fragments were analyzed with TOF detector. The timsTOF Pro was operated in data independent parallel accumulation serial fragmentation (dia-PASEF) mode.The full MS scan range was set as 300-1700 m/z and 8 PASEF scans were acquired per cycle. The MS/MS isolation window was set as 25 m/z in the range of 398-1023 m/z.

##### 4.2 Database Search

The DIA data were processed using Spectronaut (v.18) software.Tandem mass spectra were searched against the Mus_musculus_10090_SP_20241202.fasta (17236 entries) or Homo_sapiens_9606_SP_20241202.fasta (20422 entries) concatenated with reverse decoy database. Trypsin/P was specified as cleavage enzyme allowing up to 4 missing cleavages. Carbamidomethyl on Cys was specified as fixed modification. Acetylation on protein N-terminal, oxidation on Met and lactylation were specified as variable modifications. False discovery rate (FDR) of protein, peptide and PSM was adjusted to < 1%.

### Identification of METTL1 Lactylation site

#### 1. In-gel Digestion

For in-gel tryptic digestion, gel pieces were destained in 50 mM NH₄HCO₃ in 50% acetonitrile (v/v) until clear. Gel pieces were dehydrated with 100 μl of 100% acetonitrile for 5 min, the liquid removed, and the gel pieces rehydrated in 10 mM dithiothreitol and incubated at 56 °C for 60 min. Gel pieces were again dehydrated in 100% acetonitrile, liquid was removed and gel pieces were rehydrated with 55 mM iodoacetamide. Samples were incubated at room temperature, in the dark for 45 min. Gel pieces were washed with 50 mM NH₄HCO₃ and dehydrated with 100% acetonitrile. Gel pieces were rehydrated with 10 ng/μl trypsin resuspended in 50 mM NH₄HCO₃ on ice for 1 h. Excess liquid was removed and gel pieces were digested with trypsin at 37 °C overnight. Peptides were extracted with 50% acetonitrile/5% formic acid, followed by 100% acetonitrile. Peptides were dried to completion and resuspended in 2% acetonitrile/0.1% formic acid.

#### 2. LC-MS/MS Analysis

The tryptic peptides were dissolved in solvent A, directly loaded onto a home-made reversed-phase analytical column (25-cm length, 100 μm i.d.). The mobile phase consisted of solvent A (0.1% formic acid, 2% acetonitrile/in water) and solvent B (0.1% formic acid, 90% acetonitrile/in water). Peptides were separated with the following gradient: 0-16 min, 6%-25%B; 16-22 min, 25%-35%B; 22-26 min, 35%-80%B; 26-30 min, 80%-80%B, and all at a constant flow rate of 450 nl/min on a EASY-nLC 1200 UPLC system (ThermoFisher Scientific). The separated peptides were analyzed in Orbitrap Exploris 480 with a nano-electrospray ion source. The electrospray voltage applied was 2100 V. FAIMS compensate voltage(CV) was set as. Precursors and fragments were analyzed at the Orbitrap detector. The full MS scan resolution was set to 60000 for a scan range of 350-1800 m/z. The MS/MS scan was fixed first mass as 100 m/z at a resolution of 15000 with the TurboTMT was set as off. Up to 20 most abundant precursors were then selected for further MS/MS analyses with 15 s dynamic exclusion. The HCD fragmentation was performed at a normalized collision energy (NCE) of 28%. Automatic gain control (AGC) target was set at 50%, with an intensity threshold of 5000 ions/s and a maximum injection time of 200 ms.

#### 3. MS Data Processing

The resulting MS/MS data were processed using PD search engine (v.2.4). Tandem mass spectra were searched against sequence of target protein. Trypsin/P was specified as cleavage enzyme allowing up to 4 missing cleavages. The mass tolerance for precursor ions was set as 10 ppm in first search and the mass tolerance for fragment ions was set as 0.02 Da. Carbamidomethyl on Cys was specified as fixed modification, and Acetylation on protein N-terminal, oxidation on Met, lactylation modification were specified as variable modifications. Peptide scoring is required to be higher than 0, and peptide confidence is set to Low for identification results.

### Microscale thermophoresis (MST)

The K_d_ values of the binding of METTL1 protein to sodium lactate were measured using a Monolith NT.115 Pico (Nanotemper Technologies GmbH, Munich, Germany). Purified His-METTL1 was labeled with Cyanine5 Labeling Kit (Elabscience) according to the manufacturer’s instructions. Sodium lactate were serially diluted in the reaction buffer (PBS buffer containing 0.05% Tween-20) to achieve final concentrations ranging from 1 μM to 100 mM after a 1:1 mixing with the protein. For the K_d_ values of the binding of mCherry-WDR4 protein to METTL1 or its mutants, METTL1 or its mutants were serially diluted in the reaction buffer. Then, mCherry-WDR4 protein was added to the serial dilution of the METTL1 or its mutants in a 1:1 volume ratio. After incubation for 20 min at room temperature, the samples were examined with Monolith NT.115 in Premium Capillaries (MO-K025) at medium MST power and 5% LED/excitation power.

### Statistical analysis and reproducibility

For the animal survival studies, the experiments were performed for two times. The other experiments were performed with at least three times. All data were processed with Microsoft Excel and GraphPad Prism 8.0 and are presented as mean ± SD. Statistical significance between groups was determined by either two-tailed Student’s t test or two-way ANOVA test, with a *p* value < 0.05 considered statistically significant. For mouse survival studies, Kaplan–Meier survival curves were generated and analyzed for statistical significance with GraphPad Prism 8.0.

## Acknowledgments

We thank all the members of the Gao Laboratory for the helpful discussion. We are grateful to Drs. Jian Li, Xuetian Yue, and Bo Chu (Shandong University) and Jiazhi Li (Inner Mongolia University) for insightful and critical suggestions. We are grateful to Drs. Nanxi Wang and Shuo Tang (Nanjing University of Chinese Medicine) for generously providing the GCE system. We thank the Translational Medicine Core Facility of Shandong University for the consultation and instrument availability that supported this work. We would like to thank Nanolnsights-tech Co., Ltd for the help of taking and analyzing Mutli-SIM images.

## Author contributions

C.G. and Y.Z. conceived the research; C.G. and Y.Z. supervised the study and designed the experiments; Y.Z., J.H., G.L., and X.Z. performed research; Y.Z., J.H., and G.L. wrote the paper; Y.Z. and C.G. proofread the paper.

## Data and materials availability

All data associated with this study are in the paper or the Supplementary Materials.

## References

1. Liu, Z., Liang, Q., Ren, Y., Guo, C., Ge, X., Wang, L., Cheng, Q., Luo, P., Zhang, Y., and Han, X. (2023). Immunosenescence: molecular mechanisms and diseases. Signal Transduct Target Ther 8, 200. 10.1038/s41392-023-01451-2.

2. Mittelbrunn, M., and Kroemer, G. (2021). Hallmarks of T cell aging. Nat Immunol 22, 687–698. 10.1038/s41590-021-00927-z.

3. Zheng, Y., and Gao, C. (2019). E3 ubiquitin ligases, the powerful modulator of innate antiviral immunity. Cell Immunol 340, 103915. 10.1016/j.cellimm.2019.04.003.

4. Hopfner, K.P., and Hornung, V. (2020). Molecular mechanisms and cellular functions of cGAS-STING signalling. Nat Rev Mol Cell Biol 21, 501–521. 10.1038/s41580-020-0244-x.

5. Rehwinkel, J., and Gack, M.U. (2020). RIG-I-like receptors: their regulation and roles in RNA sensing. Nat Rev Immunol 20, 537–551. 10.1038/s41577-020-0288-3.

6. Zhang, D., Tang, Z., Huang, H., Zhou, G., Cui, C., Weng, Y., Liu, W., Kim, S., Lee, S., Perez-Neut, M., et al. (2019). Metabolic regulation of gene expression by histone lactylation. Nature 574, 575–580. 10.1038/s41586-019-1678-1.

7. Zhao, L., Qi, H., Lv, H., Liu, W., Zhang, R., and Yang, A. (2025). Lactylation in health and disease: physiological or pathological? Theranostics 15, 1787–1821. 10.7150/thno.105353.

8. Zong, Z., Xie, F., Wang, S., Wu, X., Zhang, Z., Yang, B., and Zhou, F. (2024). Alanyl-tRNA synthetase, AARS1, is a lactate sensor and lactyltransferase that lactylates p53 and contributes to tumorigenesis. Cell 187, 2375–2392 e2333. 10.1016/j.cell.2024.04.002.

9. Liu, W., Wang, Y., Bozi, L.H.M., Fischer, P.D., Jedrychowski, M.P., Xiao, H., Wu, T., Darabedian, N., He, X., Mills, E.L., et al. (2023). Lactate regulates cell cycle by remodelling the anaphase promoting complex. Nature 616, 790–797. 10.1038/s41586-023-05939-3.

10. Chen, H., Li, Y., Li, H., Chen, X., Fu, H., Mao, D., Chen, W., Lan, L., Wang, C., Hu, K., et al. (2024). NBS1 lactylation is required for efficient DNA repair and chemotherapy resistance. Nature 631, 663–669. 10.1038/s41586-024-07620-9.

11. Li, H., Liu, C., Li, R., Zhou, L., Ran, Y., Yang, Q., Huang, H., Lu, H., Song, H., Yang, B., et al. (2024). AARS1 and AARS2 sense L-lactate to regulate cGAS as global lysine lactyltransferases. Nature 634, 1229–1237. 10.1038/s41586-024-07992-y.

12. Zhang, J., Ji, H., Liu, M., Zheng, M., Wen, Z., and Shen, H. (2024). Mitochondrial DNA Programs Lactylation of cGAS to Induce IFN Responses in Patients with Systemic Lupus Erythematosus. J Immunol 213, 795–807. 10.4049/jimmunol.2300758.

13. Zhang, W., Wang, G., Xu, Z.G., Tu, H., Hu, F., Dai, J., Chang, Y., Chen, Y., Lu, Y., Zeng, H., et al. (2019). Lactate Is a Natural Suppressor of RLR Signaling by Targeting MAVS. Cell 178, 176–189 e115. 10.1016/j.cell.2019.05.003.

14. Su, Q., Mehta, S., and Zhang, J. (2021). Liquid-liquid phase separation: Orchestrating cell signaling through time and space. Mol Cell 81, 4137–4146. 10.1016/j.molcel.2021.09.010.

15. Zheng, Y., and Gao, C. (2023). Phase Separation: The Robust Modulator of Innate Antiviral Signaling and SARS-CoV-2 Infection. Pathogens 12. 10.3390/pathogens12020243.

16. Wang, L., and Zhou, W. (2024). Phase separation as a new form of regulation in innate immunity. Mol Cell 84, 2410–2422. 10.1016/j.molcel.2024.06.004.

17. Zhang, X., Han, L., Hou, J., Yang, H., Xu, H., Li, G., Shu, Q., Zhu, D., Zheng, Y., and Gao, C. (2024). Stress granule-localized USP8 potentiates cGAS-mediated type I interferonopathies through deubiquitination of DDX3X. Cell Rep 43, 114248. 10.1016/j.celrep.2024.114248.

18. Mittag, T., and Pappu, R.V. (2022). A conceptual framework for understanding phase separation and addressing open questions and challenges. Mol Cell 82, 2201–2214. 10.1016/j.molcel.2022.05.018.

19. Holehouse, A.S., and Alberti, S. (2025). Molecular determinants of condensate composition. Mol Cell 85, 290–308. 10.1016/j.molcel.2024.12.021.

20. Zheng, Y., Deng, J., Han, L., Zhuang, M.W., Xu, Y., Zhang, J., Nan, M.L., Xiao, Y., Zhan, P., Liu, X., et al. (2022). SARS-CoV-2 NSP5 and N protein counteract the RIG-I signaling pathway by suppressing the formation of stress granules. Signal Transduct Target Ther 7, 22. 10.1038/s41392-022-00878-3.

21. Wang, S., Dai, T., Qin, Z., Pan, T., Chu, F., Lou, L., Zhang, L., Yang, B., Huang, H., Lu, H., and Zhou, F. (2021). Targeting liquid-liquid phase separation of SARS-CoV-2 nucleocapsid protein promotes innate antiviral immunity by elevating MAVS activity. Nat Cell Biol 23, 718–732. 10.1038/s41556-021-00710-0.

22. Hou, J., Zheng, S., Zhang, X., Zhuang, M., Zhao, X., Deng, J., Yang, H., Xia, X., Gao, C., Wang, P.H., and Zheng, Y. (2025). IDR-driven TOLLIP condensates antagonize the innate antiviral immunity by promoting the deSUMOylation of MAVS. Cell Rep 44, 115348. 10.1016/j.celrep.2025.115348.

23. Liu, W.W., Zheng, S.Q., Li, T., Fei, Y.F., Wang, C., Zhang, S., Wang, F., Jiang, G.M., and Wang, H. (2024). RNA modifications in cellular metabolism: implications for metabolism-targeted therapy and immunotherapy. Signal Transduct Target Ther 9, 70. 10.1038/s41392-024-01777-5.

24. Ramanathan, A., Robb, G.B., and Chan, S.H. (2016). mRNA capping: biological functions and applications. Nucleic Acids Res 44, 7511–7526. 10.1093/nar/gkw551.

25. Zhang, X., Zhu, W.Y., Shen, S.Y., Shen, J.H., and Chen, X.D. (2023). Biological roles of RNA m7G modification and its implications in cancer. Biol Direct 18, 58. 10.1186/s13062-023-00414-5.

26. Alexandrov, A., Martzen, M.R., and Phizicky, E.M. (2002). Two proteins that form a complex are required for 7-methylguanosine modification of yeast tRNA. RNA 8, 1253–1266. 10.1017/s1355838202024019.

27. Ruiz-Arroyo, V.M., Raj, R., Babu, K., Onolbaatar, O., Roberts, P.H., and Nam, Y. (2023). Structures and mechanisms of tRNA methylation by METTL1-WDR4. Nature 613, 383–390. 10.1038/s41586-022-05565-5.

28. Li, J., Wang, L., Hahn, Q., Nowak, R.P., Viennet, T., Orellana, E.A., Roy Burman, S.S., Yue, H., Hunkeler, M., Fontana, P., et al. (2023). Structural basis of regulated m(7)G tRNA modification by METTL1-WDR4. Nature 613, 391–397. 10.1038/s41586-022-05566-4.

29. Cartlidge, R.A., Knebel, A., Peggie, M., Alexandrov, A., Phizicky, E.M., and Cohen, P. (2005). The tRNA methylase METTL1 is phosphorylated and inactivated by PKB and RSK in vitro and in cells. EMBO J 24, 1696–1705. 10.1038/sj.emboj.7600648.

30. Wang, S., Han, H., Qian, Y., Ruan, X., Lin, Z., Li, J., Chen, B., Lai, Y., Wang, Z., Li, M., et al. (2024). Aberrant METTL1-mediated tRNA m(7)G modification alters B-cell responses in systemic autoimmunity in humans and mice. Nat Commun 15, 10599. 10.1038/s41467-024-54941-4.

31. Amorim, J.A., Coppotelli, G., Rolo, A.P., Palmeira, C.M., Ross, J.M., and Sinclair, D.A. (2022). Mitochondrial and metabolic dysfunction in ageing and age-related diseases. Nat Rev Endocrinol 18, 243–258. 10.1038/s41574-021-00626-7.

32. Guo, L., Wu, B., Wang, X., Kou, X., Zhu, X., Fu, K., Zhang, Q., Hong, S., and Wang, X. (2022). Long-term low-dose ionizing radiation induced chromosome-aberration-specific metabolic phenotype changes in radiation workers. J Pharm Biomed Anal 214, 114718. 10.1016/j.jpba.2022.114718.

33. Dekkers, K.F., Sayols-Baixeras, S., Baldanzi, G., Nowak, C., Hammar, U., Nguyen, D., Varotsis, G., Brunkwall, L., Nielsen, N., Eklund, A.C., et al. (2022). An online atlas of human plasma metabolite signatures of gut microbiome composition. Nat Commun 13, 5370. 10.1038/s41467-022-33050-0.

34. Zhang, S., Wang, Z., Wang, Y., Zhu, Y., Zhou, Q., Jian, X., Zhao, G., Qiu, J., Xia, K., Tang, B., et al. (2024). A metabolomic profile of biological aging in 250,341 individuals from the UK Biobank. Nat Commun 15, 8081. 10.1038/s41467-024-52310-9.

35. Lee, K.A., Flores, R.R., Jang, I.H., Saathoff, A., and Robbins, P.D. (2022). Immune Senescence, Immunosenescence and Aging. Front Aging 3, 900028. 10.3389/fragi.2022.900028.

36. Su, Y.P., Chen, D., Yuan, D., Lausted, C., Choi, J., Dai, C.Z.L., Voillet, V., Duvvuri, V.R., Scherler, K., Troisch, P., et al. (2020). Multi-Omics Resolves a Sharp Disease-State Shift between Mild and Moderate COVID-19. Cell 183, 1479-+. 10.1016/j.cell.2020.10.037.

37. Hou, J., Han, L., Zhao, Z., Liu, H., Zhang, L., Ma, C., Yi, F., Liu, B., Zheng, Y., and Gao, C. (2021). USP18 positively regulates innate antiviral immunity by promoting K63-linked polyubiquitination of MAVS. Nat Commun 12, 2970. 10.1038/s41467-021-23219-4.

38. Schafer, M.J., White, T.A., Iijima, K., Haak, A.J., Ligresti, G., Atkinson, E.J., Oberg, A.L., Birch, J., Salmonowicz, H., Zhu, Y., et al. (2017). Cellular senescence mediates fibrotic pulmonary disease. Nat Commun 8, 14532. 10.1038/ncomms14532.

39. Qi, Z., Yang, W., Xue, B., Chen, T., Lu, X., Zhang, R., Li, Z., Zhao, X., Zhang, Y., Han, F., et al. (2024). ROS-mediated lysosomal membrane permeabilization and autophagy inhibition regulate bleomycin-induced cellular senescence. Autophagy 20, 2000–2016. 10.1080/15548627.2024.2353548.

40. Lai, W., Feng, Q., Lei, W., Xiao, C., Wang, J., Zhu, Y., Mao, L., Zhu, Y., He, J., Li, Y., et al. (2025). Deciphering Immunosenescence From Child to Frailty: Transcriptional Changes, Inflammation Dynamics, and Adaptive Immune Alterations. Aging Cell 24, e70082. 10.1111/acel.70082.

41. Kristensen, A.R., Gsponer, J., and Foster, L.J. (2012). A high-throughput approach for measuring temporal changes in the interactome. Nat Methods 9, 907–909. 10.1038/nmeth.2131.

42. Tyl, M.D., Merengwa, V.U., and Cristea, I.M. (2025). Infection-induced lysine lactylation enables herpesvirus immune evasion. Sci Adv 11, eads6215. 10.1126/sciadv.ads6215.

43. Shao, C., Tang, S., Yu, S., Liu, C., Zhang, Y., Wan, T., He, Z., Yuan, Q., Wu, S., Zhang, H., et al. (2025). Genetic code expansion reveals site-specific lactylation in living cells reshapes protein functions. Nat Commun 16, 227. 10.1038/s41467-024-55165-2.

44. Orellana, E.A., Liu, Q., Yankova, E., Pirouz, M., De Braekeleer, E., Zhang, W., Lim, J., Aspris, D., Sendinc, E., Garyfallos, D.A., et al. (2021). METTL1-mediated m(7)G modification of Arg-TCT tRNA drives oncogenic transformation. Mol Cell 81, 3323–3338 e3314. 10.1016/j.molcel.2021.06.031.

45. Lin, S., Liu, Q., Lelyveld, V.S., Choe, J., Szostak, J.W., and Gregory, R.I. (2018). Mettl1/Wdr4-Mediated m(7)G tRNA Methylome Is Required for Normal mRNA Translation and Embryonic Stem Cell Self-Renewal and Differentiation. Mol Cell 71, 244–255 e245. 10.1016/j.molcel.2018.06.001.

46. El Chakhtoura, N.G., Bonomo, R.A., and Jump, R.L.P. (2017). Influence of Aging and Environment on Presentation of Infection in Older Adults. Infect Dis Clin North Am 31, 593–608. 10.1016/j.idc.2017.07.017.

47. Sun, L., Li, X., Xu, F., Chen, Y., Li, X., Yang, Z., Yang, Y., Wang, K., Ren, T., Lin, Z., et al. (2025). A critical role of N(4)-acetylation of cytidine in mRNA by NAT10 in T cell expansion and antiviral immunity. Nat Immunol 26, 619–634. 10.1038/s41590-025-02100-2.

48. Overmyer, K.A., Shishkova, E., Miller, I.J., Balnis, J., Bernstein, M.N., Peters-Clarke, T.M., Meyer, J.G., Quan, Q., Muehlbauer, L.K., Trujillo, E.A., et al. (2021). Large-Scale Multi-omic Analysis of COVID-19 Severity. Cell Syst 12, 23–40 e27. 10.1016/j.cels.2020.10.003.

49. Oliveira, T.T., Freitas, J.F., de Medeiros, V.P.B., Xavier, T., and Agnez-Lima, L.F. (2024). Integrated analysis of RNA-seq datasets reveals novel targets and regulators of COVID-19 severity. Life Sci Alliance 7. 10.26508/lsa.202302358.

50. Wang, J., Luo, Y., Katiyar, H., Liang, C., and Liu, Q. (2024). The Antiviral Activity of Interferon-Induced Transmembrane Proteins and Virus Evasion Strategies. Viruses 16. 10.3390/v16050734.

51. Borghesan, M., Fafian-Labora, J., Eleftheriadou, O., Carpintero-Fernandez, P., Paez-Ribes, M., Vizcay-Barrena, G., Swisa, A., Kolodkin-Gal, D., Ximenez-Embun, P., Lowe, R., et al. (2019). Small Extracellular Vesicles Are Key Regulators of Non-cell Autonomous Intercellular Communication in Senescence via the Interferon Protein IFITM3. Cell Rep 27, 3956–3971 e3956. 10.1016/j.celrep.2019.05.095.

52. Lopez, E.M., Leclerc, K., Ramsukh, M., Parente, P.E., Patel, K., Aranda, C.J., Josephson, A.M., Remark, L.H., Kirby, D.J., Buchalter, D.B., et al. (2022). Modulating the systemic and local adaptive immune response after fracture improves bone regeneration during aging. Bone 157, 116324. 10.1016/j.bone.2021.116324.

53. Liao, X., Xie, Q., Liang, M., Liao, Q., Huang, B., Zhang, S., Zhang, F., Wang, L., Yuan, L., Liu, X., et al. (2025). Glucosidase alpha neutral C promotes influenza virus replication by inhibiting proteosome-dependent degradation of hemagglutinin. Signal Transduct Target Ther 10, 131. 10.1038/s41392-025-02227-6.

54. Huber, N., Sakai, N., Eismann, T., Shin, T., Kuboki, S., Blanchard, J., Schuster, R., Edwards, M.J., Wong, H.R., and Lentsch, A.B. (2009). Age-related decrease in proteasome expression contributes to defective nuclear factor-kappaB activation during hepatic ischemia/reperfusion. Hepatology 49, 1718–1728. 10.1002/hep.22840.

55. Abusukhun, M., Winkler, M.S., Pohlmann, S., Moerer, O., Meissner, K., Tampe, B., Hofmann-Winkler, H., Bauer, M., Graler, M.H., and Claus, R.A. (2021). Activation of Sphingomyelinase-Ceramide-Pathway in COVID-19 Purposes Its Inhibition for Therapeutic Strategies. Front Immunol 12, 784989. 10.3389/fimmu.2021.784989.

56. Villamayor, L., Lopez-Garcia, D., Rivero, V., Martinez-Sobrido, L., Nogales, A., and DeDiego, M.L. (2023). The IFN-stimulated gene IFI27 counteracts innate immune responses after viral infections by interfering with RIG-I signaling. Front Microbiol 14, 1176177. 10.3389/fmicb.2023.1176177.

57. Zhao, Z., Qing, Y., Dong, L., Han, L., Wu, D., Li, Y., Li, W., Xue, J., Zhou, K., Sun, M., et al. (2023). QKI shuttles internal m(7)G-modified transcripts into stress granules and modulates mRNA metabolism. Cell 186, 3208–3226 e3227. 10.1016/j.cell.2023.05.047.

58. Liu, C., Dou, X., Zhao, Y., Zhang, L., Zhang, L., Dai, Q., Liu, J., Wu, T., Xiao, Y., and He, C. (2024). IGF2BP3 promotes mRNA degradation through internal m(7)G modification. Nat Commun 15, 7421. 10.1038/s41467-024-51634-w.

59. Fu, Y., Jiang, F., Zhang, X., Pan, Y., Xu, R., Liang, X., Wu, X., Li, X., Lin, K., Shi, R., et al. (2024). Perturbation of METTL1-mediated tRNA N(7)- methylguanosine modification induces senescence and aging. Nat Commun 15, 5713. 10.1038/s41467-024-49796-8.

60. Freitas, M.C., Cholewa, J., Panissa, V., Quizzini, G., de Oliveira, J.V., Figueiredo, C., Gobbo, L.A., Caperuto, E., Zanchi, N.E., Lira, F., and Rossi, F.E. (2019). Short-Time beta-Alanine Supplementation on the Acute Strength Performance after High-Intensity Intermittent Exercise in Recreationally Trained Men. Sports (Basel) 7. 10.3390/sports7050108.

61. Trexler, E.T., Smith-Ryan, A.E., Stout, J.R., Hoffman, J.R., Wilborn, C.D., Sale, C., Kreider, R.B., Jager, R., Earnest, C.P., Bannock, L., et al. (2015). International society of sports nutrition position stand: Beta-Alanine. J Int Soc Sports Nutr 12, 30. 10.1186/s12970-015-0090-y.

62. Wang, X., Liu, J., Mao, C., and Mao, Y. (2025). Lactylation-regulated biomolecular condensates: metabolic control of phase separation in physiology and disease. Cell Commun Signal 23, 239. 10.1186/s12964-025-02244-6.

63. Dai, C., Tang, Y., Yang, H., and Zheng, J. (2025). YTHDC1 lactylation regulates its phase separation to enhance target mRNA stability and promote RCC progression. Mol Cell 85, 2733–2748 e2737. 10.1016/j.molcel.2025.06.017.

64. Cui, L., Ma, R., Cai, J., Guo, C., Chen, Z., Yao, L., Wang, Y., Fan, R., Wang, X., and Shi, Y. (2022). RNA modifications: importance in immune cell biology and related diseases. Signal Transduct Target Ther 7, 334. 10.1038/s41392-022-01175-9.

65. Qiu, W., Zhang, Q., Zhang, R., Lu, Y., Wang, X., Tian, H., Yang, Y., Gu, Z., Gao, Y., Yang, X., et al. (2021). N(6)-methyladenosine RNA modification suppresses antiviral innate sensing pathways via reshaping double-stranded RNA. Nat Commun 12, 1582. 10.1038/s41467-021-21904-y.

66. Qin, F., Cai, B., Zhao, J., Zhang, L., Zheng, Y., Liu, B., and Gao, C. (2021). Methyltransferase-Like Protein 14 Attenuates Mitochondrial Antiviral Signaling Protein Expression to Negatively Regulate Antiviral Immunity via N(6) -methyladenosine Modification. Adv Sci (Weinh) 8, e2100606. 10.1002/advs.202100606.

67. Winkler, R., Gillis, E., Lasman, L., Safra, M., Geula, S., Soyris, C., Nachshon, A., Tai-Schmiedel, J., Friedman, N., Le-Trilling, V.T.K., et al. (2019). m(6)A modification controls the innate immune response to infection by targeting type I interferons. Nat Immunol 20, 173–182. 10.1038/s41590-018-0275-z.

68. Wang, H., Feng, J., Zeng, C., Liu, J., Fu, Z., Wang, D., Wang, Y., Zhang, L., Li, J., Jiang, A., et al. (2023). NSUN2-mediated M(5)c methylation of IRF3 mRNA negatively regulates type I interferon responses during various viral infections. Emerg Microbes Infect 12, 2178238. 10.1080/22221751.2023.2178238.

