## supplementary Figures for "METTL1 lactylation driven by age-associated lactate dissolves phase-separated condensates to impair antiviral immunity in immunosenescence"

2. Lead Contact

*Correspondence: cgao@sdu.edu.cn, zhengyiabc2011@sdu.edu.cn

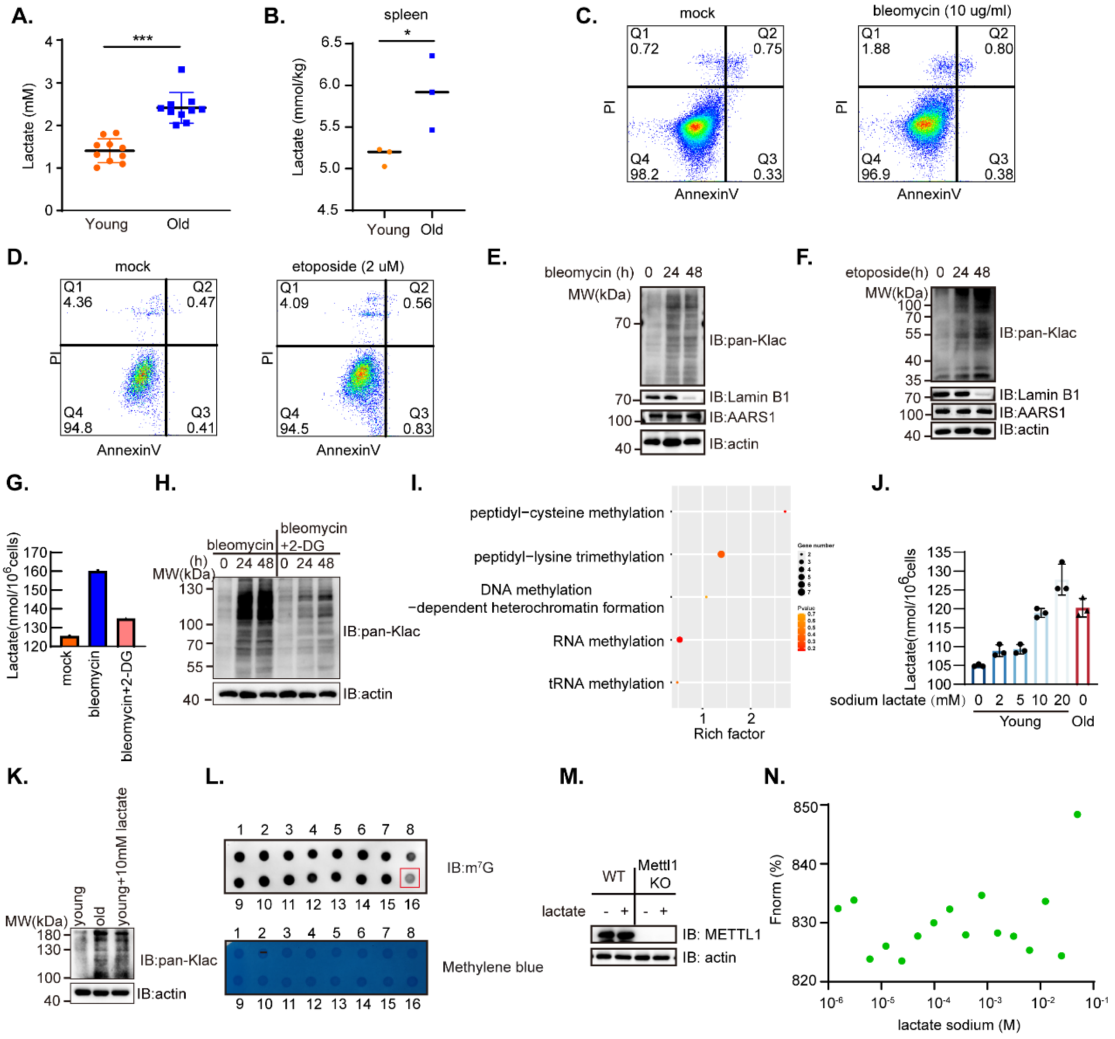


**Supplementary Fig 1.**

**Supplementary Fig 1**. A) Quantification of lactate concentration of serum from young and old donors (n=10 for each group). B) Quantification of intracellular lactate concentration of spleens from young and old mice (n=3 for each group). C, D) Cell viability analysis of mouse RAW264.7 macrophages treated with 10 μg/ml bleomycin (C) or 2 μM etoposide (D) by Annexin V/PI staining. E, F) Immunoblotting analysis of total lactylation from the whole-cell lysate of mouse RAW264.7 macrophages with the treatment of 10 μg/ml bleomycin (E) or 2 μM etoposide (F). G) Quantification of intracellular lactate concentration of mouse RAW264.7 macrophages treated with bleomycin or bleomycin plus 2-DG. H) Immunoblotting analysis of total lactylation from the whole-cell lysate of mouse RAW264.7 macrophages with the treatment of bleomycin or bleomycin+2-DG. I) GO enrichment analysis of lactylome from PBMCs of old donors. J) Quantification of intracellular lactate concentration of young and old

PMs treated with indicated concentration of sodium lactate. K) Immunoblotting analysis of total lactylation of young PMs, young PMs treated with 10 mM sodium lactate, and old PMs. L) Dot blot analysis (top) and methylene blue staining (bottom) of cap-depleted RNA from RAW264.7 cells treated with vehicle or metabolites listed below. Metabolite 1: vehicle ($H_2O$), 2: D-(-)-3-Phosphoglyceric acid disodium, 3: Phosphoenolpyruvic acid potassium, 4: Sodium pyruvate, 5: Oxaloacetic acid, 6: Malic acid disodium hydrate, 7: 2-Ketoglutaric acid Sodium, 8: Guanosine 5’-triphosphate sodium salt hydrate, 9: D-Glucose 6-phosphate sodium salt, 10: D-(+)-Glucose, 11: Guanosine 5’-diphosphate sodium salt, 12: α-D-Glucose 1-phosphate dipotassium salt hydrate, 13: D-Fructose-6-phosphate disodium, 14: Biotin, 15: α-D-Glucose, 16: sodium lactate. M) Immunoblot analysis of METTL1 expression in WT and Mettl1 KO RAW264.7 cells. N) MST analysis of Cy5-labeled METTL1 protein with sodium lactate. Data were collected and expressed as mean ± SD from three independent experiments. Student’s t-test was performed, with ns $p > 0.05$, *$p < 0.05$, **$p < 0.01$, ***$p < 0.001$, and ****$p < 0.0001$.

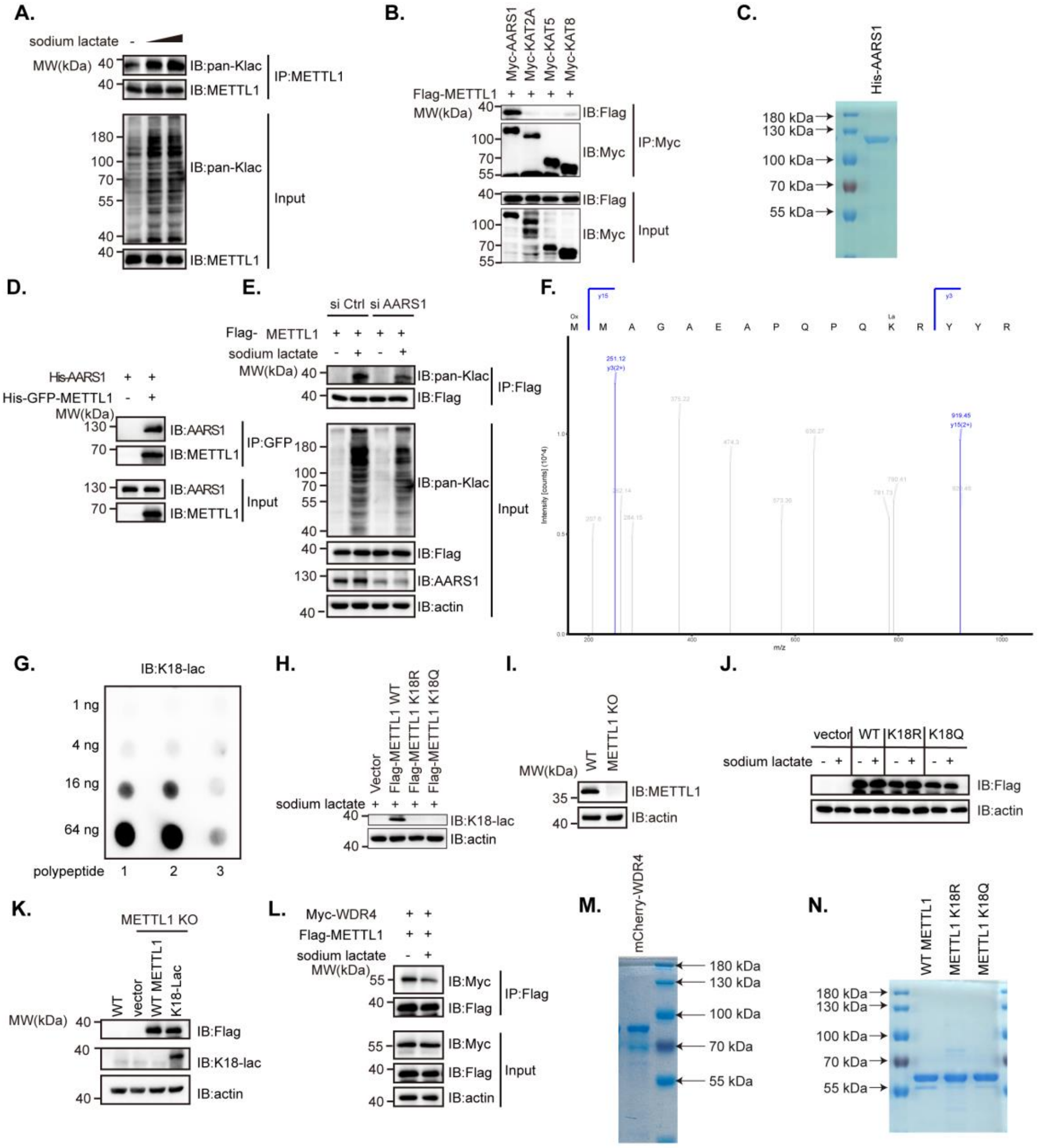


**Supplementary Fig 2.**

**Supplementary Fig 2.** A) Immunoprecipitation analysis of lactylation of endogenous METTL1 in THP-1 cells treated with vehicle or sodium lactate. B) Co-immunoprecipitation analysis of METTL1 with lactyltransfeases in HEK293T cells transfected with indicated plasmids. C) Coomassie brilliant blue (CBB) staining of purified His-AARS1 protein from *E. coli*. D) Co-IP analysis of purified METTL1 and AARS1 protein. E) Immunoprecipitation analysis of METTL1 lactylation in HEK293T cells transfected with control siRNA and siRNA against AARS1 followed by transfection with the plasmids expressing Flag-METTL1 and treatment with vehicle and sodium lactate. F) Representative mouse-METTL1 peptide carrying lactylated Lys

12. G) Dot blot assay of the generated K18la-METTL1 antibody. Peptide 1 and 2, two synthesized METTL1-18Klac-bearing peptides; peptide 3, an unmodified METTL1-K18-bearing peptide. H) Immunoblot analysis of METTL1 K18 lactylation in HeLa cells transfected with corresponding plasmids followed by 10 mM sodium lactate treatment. I) Immunoblot analysis of METTL1 expression in WT and METTL1 KO HEK293T cells. J) Immunoblot analysis of METTL1 or its mutant expression in WT and KO HEK293T cells transfected with indicated plasmids. K) Immunoblot analysis of WT and METTL1 KO HEK293T cells transfected with indicated plasmids. L) Co-immunoprecipitation analysis of METTL1-WDR4 interaction in HEK293T cells transfected with indicated plasmids followed by 10 mM sodium lactate treatment. M) CBB staining of purified WDR4 protein from *E. coli*. N) CBB staining of purified WT METTL1, METTL1 K18R, and METTL1 K18Q protein from *E. coli*.

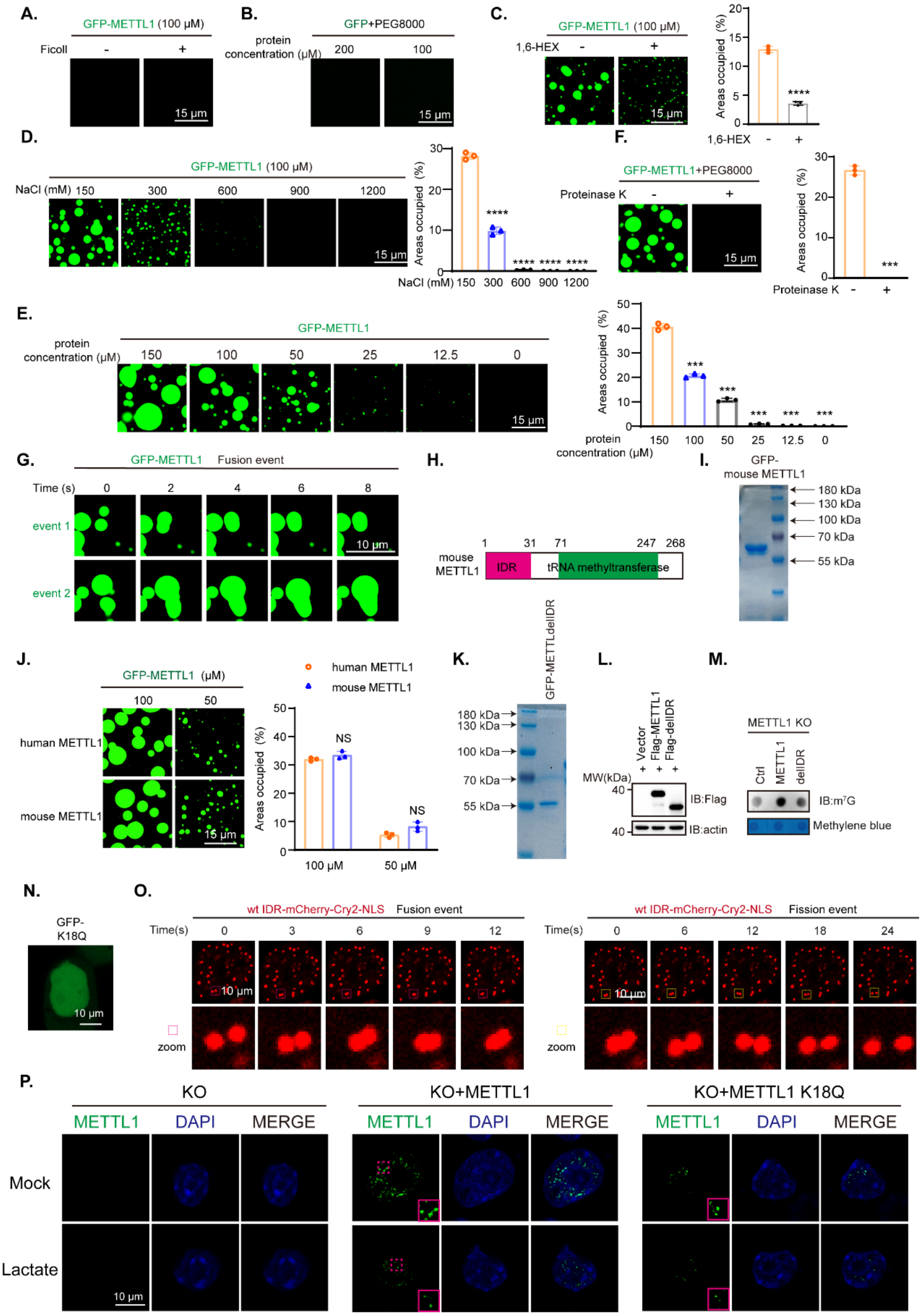


**Supplementary Fig 3.**

**Supplementary Fig 3.** A) *In vitro* phase separation assay of GFP-METTL1 condensates (100 μM) with or without 7% (w/v) Ficoll. Scale bar, 15 μm. B) *In vitro* phase separation assay of GFP protein at the indicated concentration with 7% (w/v) PEG8000. Scale bar, 15 μm. C) *In vitro* phase separation assay (left) and quantification analysis (right) of GFP-METTL1 condensates (100 μM) in the presence of 7% (w/v) PEG8000 treated with or without 5% (v/v) 1, 6 HEX. Scale bar, 15 μm. D) *In vitro* phase separation assay (left) and quantification analysis (right) of GFP-METTL1 condensates (100 μM) in the presence of 7% (w/v) PEG8000 with increasing salt concentration. Scale bar, 15 μm. E) *In vitro* phase separation assay (left) and quantification analysis (right) of GFP-METTL1 condensates in the presence of 7% (w/v) PEG8000 with the indicated protein concentrations. Scale bar, 15 μm. F) *In vitro* phase separation assay (left) and quantification analysis (right) of GFP-METTL1 condensates in the presence of PEG8000 treated with or without Proteinase K. Scale bar, 15 μm. G) Live imaging analysis of GFP-METTL1 protein droplet fusion *in vitro*. Scale bar, 10 μm. H) Schematic diagram of mouse METTL1 according to the ESpritz software. I) CBB staining of purified GFP-mouse METTL1 protein from *E. coli*. J) *In vitro* phase separation assay (left) and quantification analysis (right) of GFP-human METTL1 and GFP-mouse METTL1 condensates in the presence of 7% (w/v) PEG8000 with the indicated protein concentrations. Scale bar, 15 μm. K) CBB staining of purified GFP-METTL1 delIDR protein from *E. coli*. L) Western Blotting analysis of METTL1 KO HEK293T cells transfected with the indicated plasmids. M) Dot blot analysis (top) and methylene blue staining (bottom) of cap-depleted RNA extracted from METTL1 KO HEK293T cells transfected with indicated plasmids. N) Representative image of GFP-METTL1 K18Q in HeLa cells. O) Live imaging analysis of METTL1 IDR fused with mCherry-Cry2-NLS *in vivo*. Scale bar, 10 μm. P) Structured illumination microscopy (SIM) imaging of METTL1 protein in Mettl1 KO RAW264.7 cells transfected with the indicated constructs followed by sodium lactate treatment (10 mM) for 24 h. Data were collected and expressed as mean ± SD from three independent experiments. Student’s t-test (C and F) and a one-way ANOVA (D, E, and J) were performed, with $*p < 0.05$, $**p < 0.01$, $***p < 0.001$, and $****p < 0.0001$.

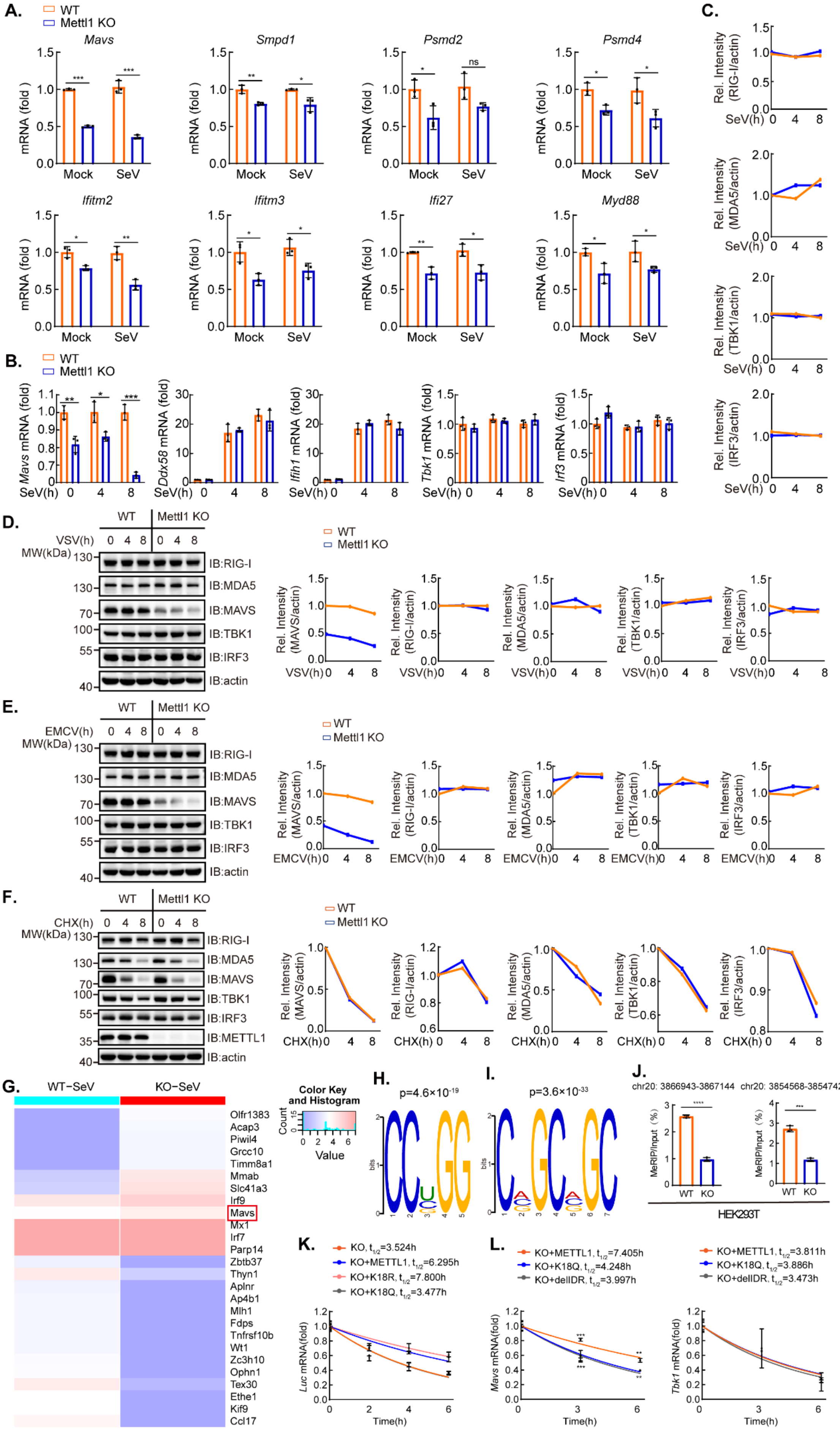


**Supplementary Fig 4.**

**Supplementary Fig 4.** A) qPCR analysis of *Mavs*, *Smpd1*, *Psmd2*, *Psmd4*, *Ifitm2*, *Ifitm3, Ifi27*, and *Myd88* mRNAs in WT and Mettl1 KO (KO) RAW264.7 cells infected with SeV for the indicated times. B) qPCR analysis of *Mavs*, *Ddx58*, *Ifih1*, *Tbk1*, and *Irf3* mRNAs in WT and KO RAW264.7 cells infected with SeV for the indicated times. C) Quantification analysis in Fig 4F). D, E) Immunoblot and quantification analysis of antiviral signaling molecules in WT and KO RAW264.7 cells infected with VSV (D) and EMCV (E) for the indicated time points. F) Immunoblot analysis (left) and quantification (right) of protein degradation kinetics in WT and KO RAW264.7 cells treated with the protein synthesis inhibitor cycloheximide (CHX) for the indicated times. G) Translation efficiency of indicated mRNA using Ribo-seq. H, I) Specific $m^7G$ motif analysis in Fig 4H). J) The enrichment of *MAVS* mRNA in WT and METTL1 KO HEK293T cells with anti-$m^7G$ antibody, followed by $m^7G$-RIP-qPCR analysis, with IgG as a negative control. K) qRT-PCR analysis of *Mavs* mRNA degradation in KO RAW264.7 cells reconstituted with the plasmids expressing Flag-METTL1, K18R, and K18Q. L) qRT-PCR analysis of *Mavs* (left) and *Tbk1* (right) mRNA degradation in KO RAW264.7 cells reconstituted with the plasmids expressing Flag-METTL1, K18Q, and delIDR. Data were collected and expressed as mean ± SD from three independent experiments. Student’s t-test (A, B, and J) and a two-way ANOVA (K and L) were performed, with ns $p > 0.05$, *$p < 0.05$, **$p < 0.01$, ***$p < 0.001$, and ****$p < 0.0001$.

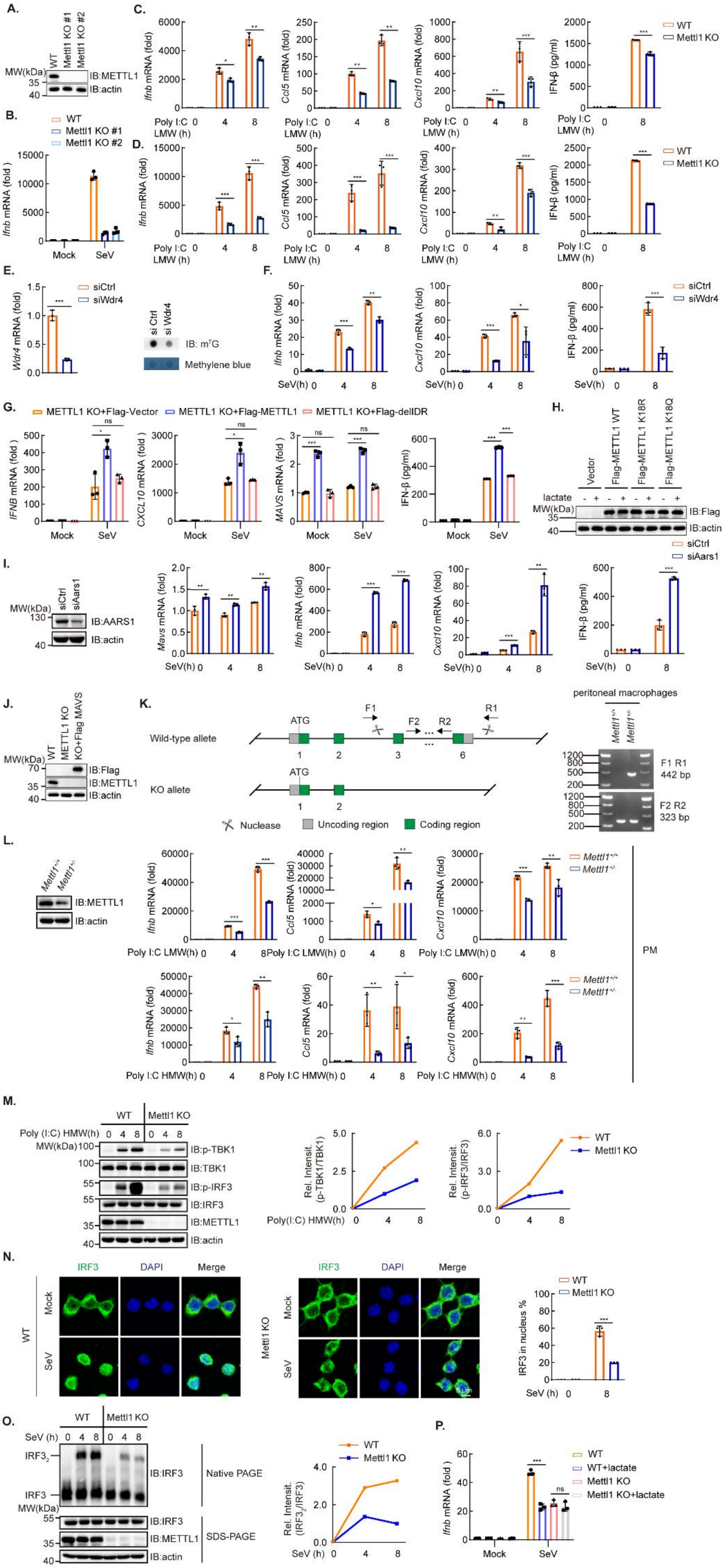


**Supplementary Fig 5.**

**Supplementary Fig 5**. A, B) Immunoblot (A) and qPCR (B) analysis of *Ifnb* expression in WT and Mettl1 KO (KO) RAW264.7 cells. C, D) qRT-PCR analysis of *Ifnb*, *Ccl5*, and *Cxcl10* mRNA expression, and ELISA analysis of IFN-β from WT and KO RAW264.7 cells transfected with Poly(I:C) LMW (C) or HMW (D). E, F) qRT-PCR analysis and dot blot analysis of siRNA-mediated knockdown of *Wdr4* (E) and *Ifnb*, *Cxcl10* mRNA expression, and ELISA analysis of IFN-β (F) in RAW264.7 cells transfected with siRNA against *Wdr4* followed by infection with SeV. G) qRT-PCR analysis of *IFNB*, *CXCL10*, and *MAVS* from METTL1 KO HEK293T cells transfected with Flag-METTL1 and delIDR followed by SeV infection. H) Immunoblot analysis of Flag-METTL1 or METTL1 truncations in Fig 5D. I) Left panel: Immunoblot analysis of siRNA-mediated knockdown of AARS1 in RAW264.7 cells. Right panel: qRT-PCR analysis of *Mavs*, *Ifnb*, and *Cxcl10* mRNA expression, and ELISA analysis of IFN-β from RAW264.7 cells transfected with indicated siRNAs. J) Immunoblot analysis in Fig 5E. K) Strategy of the generation of *Mettl1* knockout mice (left) and genotyping of PMs isolated from $Mettl1^{+/+}$ and $Mettl1^{+/-}$ mice (right). L) Left panel: Immunoblot analysis of METTL1 expression in $Mettl1^{+/+}$ and $Mettl1^{+/-}$ PMs. Right panel: qRT-PCR analysis of *Ifnb*, *Ccl5*, and *Cxcl10* mRNA expression from $Mettl1^{+/+}$ and $Mettl1^{+/-}$ PMs transfected with Poly(I:C) LMW (top) and HMW (bottom). M) Immunoblot analysis in lysates of WT and KO RAW264.7 cells transfected with Poly(I:C) HMW (left). Densitometry of phosphorylated protein over the total amount of that protein (right). N) Confocal microscopic analysis (left) of IRF3 in WT and Mettl1 KO RAW264.7 cells infected with or without SeV for 8h, scale bar, 5 μm. Quantification analysis (right) of IRF3 nuclear localization (40 cells per sample). O) Native PAGE gel analysis (above) and SDS-PAGE (below) of IRF3 dimerization in lysates of WT and KO RAW264.7 cells infected with SeV. Densitometry of IRF3 dimer versus IRF3 (right). P) qRT-PCR analysis of *Ifnb* expression from WT and KO RAW264.7 cells with or without 10 mM sodium lactate treatment followed by SeV infection. Data were collected and expressed as mean ± SD from three independent experiments. Student’s t-test (C, D, E, F, I, L, and N) and a two-way ANOVA (G and P) were performed, with ns $p > 0.05$, $*p < 0.05$, $**p < 0.01$, $***p < 0.001$, and $****p < 0.0001$.

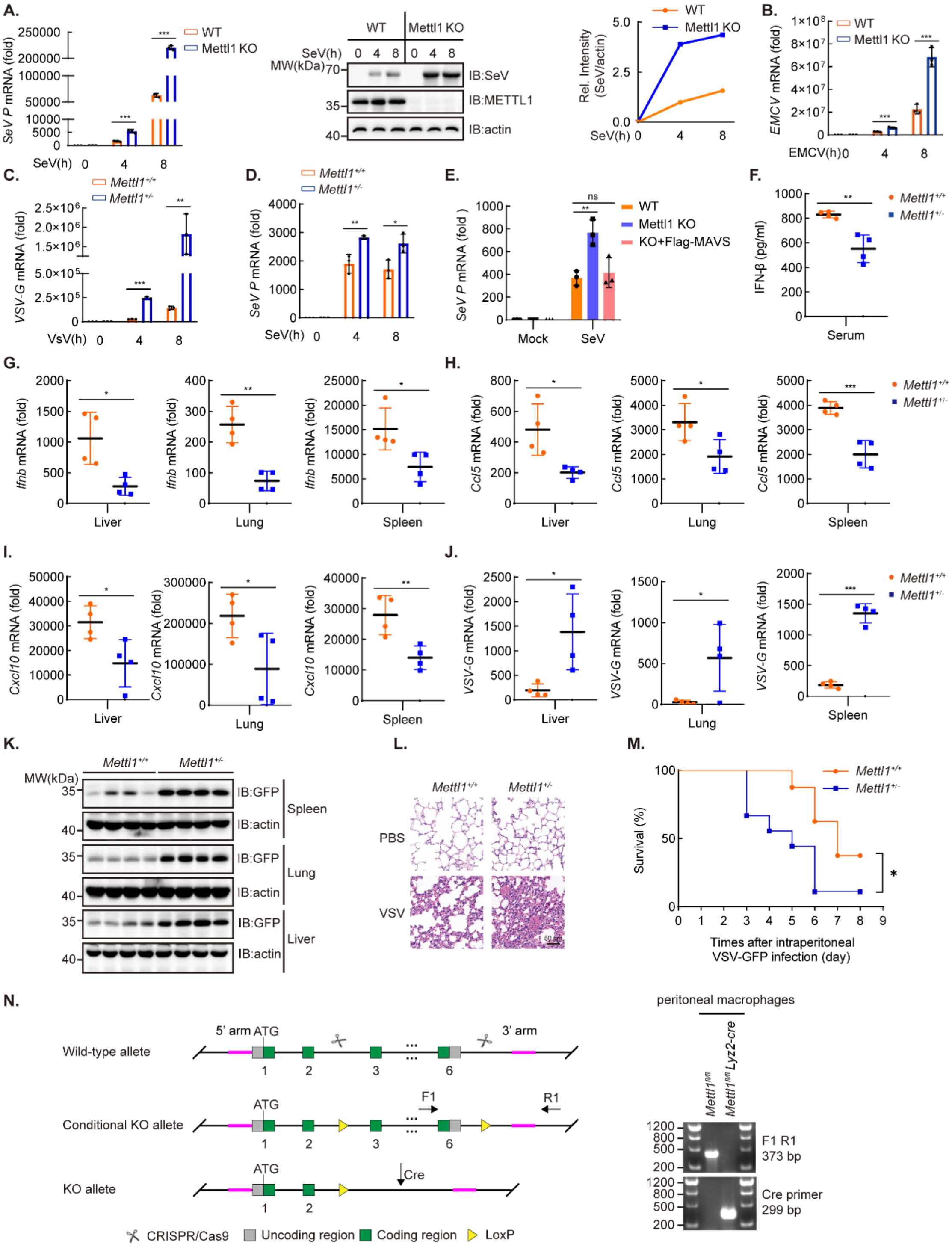


**Supplementary Fig 6**.

**Supplementary Fig 6**. A) qRT-PCR analysis of *SeV P* mRNA (left) and immunoblot analysis of SeV (middle) in lysates of WT and Mettl1 KO RAW264.7 cells infected with SeV. For the densitometric analysis (right), bands were normalized with individual actin, and SeV over the total amount of that protein was determined. B) qRT-PCR analysis of *EMCV* mRNA in WT and Mettl1 KO RAW264.7 cells infected with EMCV.

C) qRT-PCR analysis of *VSV-G* mRNA in $Mettl1^{+/+}$ and $Mettl1^{+/-}$ PMs infected with VSV for 0-8 h. D) qRT-PCR analysis of *SeV P* mRNA in $Mettl1^{+/+}$ and $Mettl1^{+/-}$ PMs infected with SeV for 0-8 h. E) qRT-PCR analysis of *SeV P* mRNA from WT, Mettl1 KO, and Flag-Mavs overexpressed Mettl1 KO RAW264.7 cells infected with SeV. F) ELISA analysis of IFN-β level in serum of $Mettl1^{+/+}$ and $Mettl1^{+/-}$ mice (n=4) infected for 12 h by intraperitoneal injection of VSV ($2 \times 10^7$ PFU per mouse). G, H, and I) qRT-PCR analysis of *Ifnb* (G), *Ccl5* (H), and *Cxcl10* (I) mRNA in the liver (left), lung (middle), and spleen (right) of $Mettl1^{+/+}$ and $Mettl1^{+/-}$ mice (n=4) infected for 12 h by intraperitoneal injection of VSV ($2 \times 10^7$ PFU per mouse). J) qRT-PCR analysis of *VSV-G* mRNA in the liver (left), lung (middle), and spleen (right) of $Mettl1^{+/+}$ and $Mettl1^{+/-}$ mice (n=4) infected for 36 h by intraperitoneal injection of VSV ($2 \times 10^7$ PFU per mouse). K) Immunoblot analysis of VSV-GFP in lysates of $Mettl1^{+/+}$ and $Mettl1^{+/-}$ mice (n=4) infected for 36 h by intraperitoneal injection of VSV ($2 \times 10^7$ PFU per mouse). L) Hematoxylin-and-eosin-stained images of lung sections. Scale bar, 50 μm. M) Survival (Kaplan–Meier curve) of $Mettl1^{+/+}$ and $Mettl1^{+/-}$ mice (n=8) injected intraperitoneally with VSV ($1 \times 10^8$ PFU per mouse). N) Strategy of the generation of myeloid cell-specific *Mettl1* knockout mice (left) and genotyping of the primary peritoneal macrophages isolated from $Mettl1^{fl/fl}$ and $Mettl1^{fl/fl}$ *Lyz2*-Cre mice (right). Data were collected and expressed as mean ± SD from three independent experiments. Student’s t-test (A, B, C, D, F, G, H, I, and J) and a two-way ANOVA (E) were performed, with ns $p > 0.05$, $*p < 0.05$, $**p < 0.01$, $***p < 0.001$, and $****p < 0.0001$.

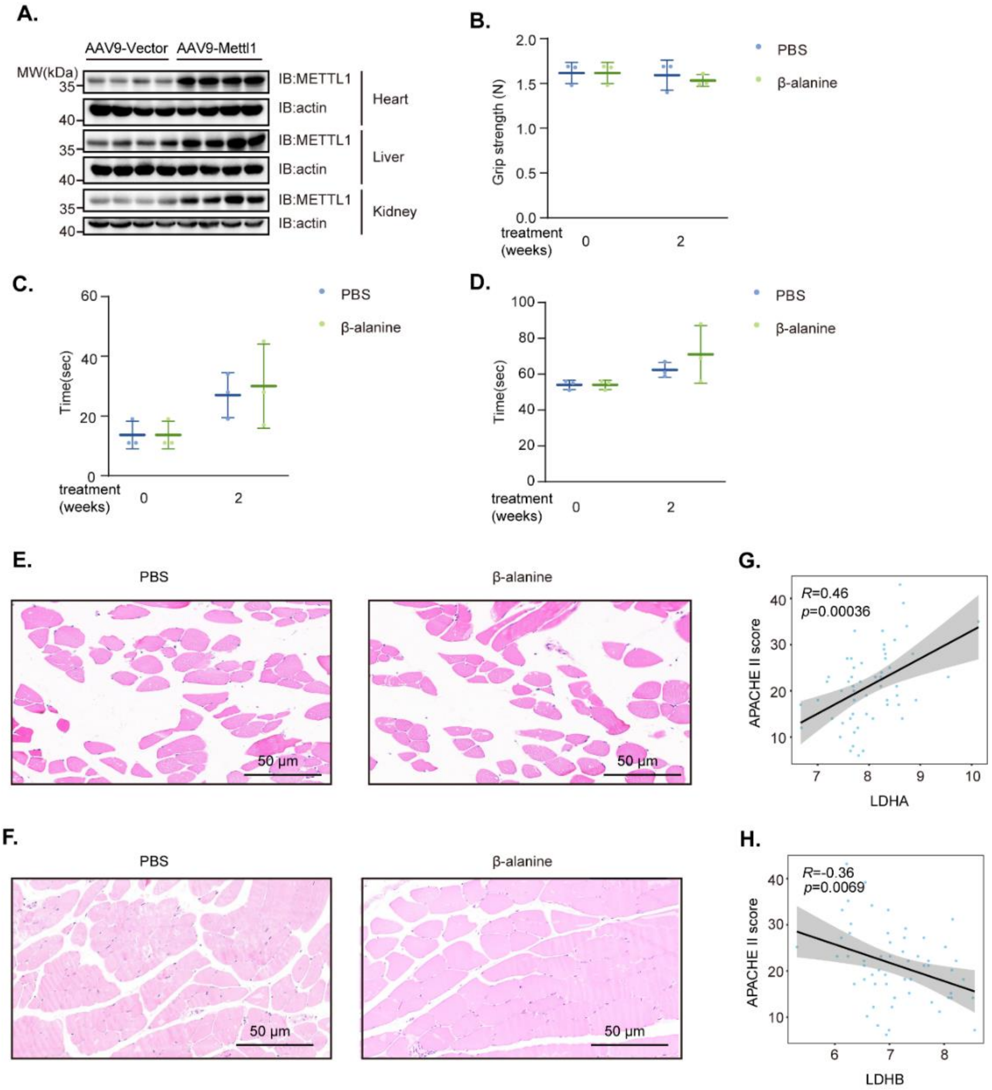



**Supplementary Fig 7**. A) Immunoblot analysis of METTL1 in lysates of heart, liver, and kidney of mice injected with AAV-vector or AAV-METTL1 (four per group). B) Measurement of forearm grip strength in old mice (20 months) treated with PBS or β-alanine (three per group). C) Measurement of motor coordination by rotarod test in old mice (20 months) treated with PBS or β-alanine (three per group). D) Measurement of treadmill performance in old mice (20 months) treated with PBS or β-alanine (three per group). E, F) Hematoxylin-and-eosin-stained images of gastrocnemius (E) and tibialis anterior (F) sections from old mice (20 months) treated with PBS or β-alanine. Scale bar, 50 µm. muscles sections from old mice (20 months) treated with PBS or β-alanine. Scale bar, 50 µm. G) Correlation analysis between APACHE II scores and LDHA expression in individuals with COVID-19, n=56. H) Correlation analysis between APACHE II scores and LDHB expression in individuals with COVID-19, n=56.
